# Inverse Design of Multi-Material Nanocarrier Architectures: A Multi-Criteria Distance-Based Framework

**DOI:** 10.64898/2026.11.30.770202

**Authors:** Abbas Rahdar, Sonia Fathi-karkan, Sérgio Amorim de Alencar

**Affiliations:** Department of Physics, University of Zabol, Zabol, Iran; Natural Products and Medicinal Plants Research Center, North Khorasan University of Medical Sciences, Bojnurd, Iran.; Department of Advanced Sciences and Technologies in Medicine, School of Medicine, North Khorasan University of Medical Sciences, Bojnurd, Iran.; Food and Drug Research Center, Food and Drug Administration, Ministry of Health and Medical Education, Tehran, Iran.; Programa de Pós-Graduação em Ciências Genômicas e Biotecnologia, Universidade Católica de Brasília, Brasília, 71.966-700, Brazil.

**Author notes:** Corresponding authors’ (S.F.), (A.R.), (S.A.A.).

**Keywords:** Inverse design, Multi-criteria decision analysis, Distance-based selection, Discrete design space, Nanocarrier architecture

## Abstract

Conventional design of paclitaxel (PTX) nanocarriers relies on iterative empirical screening of an expansive combinatorial space encompassing carrier materials, surface coatings, targeting ligands, and stimuli-responsive mechanisms. This trial-and-error paradigm is resource-intensive and rarely converges on globally optimal multi-material configurations. Here, a data-driven inverse design framework is introduced that reverses the conventional design logic: rather than iteratively testing candidate formulations, the method begins with a desired performance vector and identifies, within a curated dataset, the multi-material architecture closest to it. The formulation is posed as a multi-criteria decision problem and solved by a normalized distance criterion, in the same family as distance-to-ideal-point methods such as TOPSIS, applied here to a discrete, categorically encoded design space. A dataset of 116 unique PTX-loaded nanocarrier formulations, extracted from peer-reviewed literature (2021-2025), was compiled and encoded using a five-phase topology scheme T = (Core, Shell, Targeting, Stimulus, Payload). Each formulation was described by a performance vector P comprising encapsulation efficiency (EE), normal cell viability (NCV), zeta potential, pH-triggered release ratio, and active targeting status. A normalized Euclidean distance between the performance vector of each formulation and a target vector P* was computed, and the architecture minimizing this distance was taken as the inverse solution. A sensitivity analysis quantified how the selected architecture responds to changes in the target vector and in criterion weights. The optimal topology identified was: HSA core, hyaluronic acid (HA) shell, CD44-mediated active targeting, pH-sensitive release, and free PTX payload (HSA-ICG-PTX@HA), achieving EE of 98%, NCV greater than 93%, and zeta potential of -10.3 mV. Validation on 11 unseen formulations demonstrated a surrogate selectivity index (SI = IC50_normal / IC50_cancer) of 11.8, representing a 3.8-fold improvement over the median validation SI of 3.1. The framework reformulates nanocarrier selection as a transparent, reproducible multi-criteria decision problem over a discrete architectural space, and is applicable to any design domain in which candidate configurations are categorically encoded and characterized by a common set of performance criteria.

## 1. Introduction

Paclitaxel (PTX), a diterpenoid natural product originally isolated from the bark of Taxus brevifolia, is among the most clinically impactful antineoplastic agents discovered in the twentieth century [1, 2]. Its mechanism of action is distinct from classical tubulin-depolymerizing agents: PTX binds to the beta-tubulin subunit of assembled microtubules, stabilizing the polymer against depolymerization and thereby inducing mitotic arrest at the G2/M phase [1]. Sustained microtubule stabilization triggers intrinsic apoptotic pathways, ultimately resulting in tumor cell death [3]. This mechanism confers broad-spectrum activity across breast, ovarian, non-small cell lung, and pancreatic carcinomas, among others, and PTX remains a cornerstone of first-line and adjuvant chemotherapy regimens worldwide [2, 4].

Despite its clinical success, PTX is burdened by severe physicochemical and pharmacological limitations that substantially constrain its therapeutic window. The molecule is extremely hydrophobic, with a calculated octanol-water partition coefficient (logP) of approximately 3.96 and aqueous solubility below 0.4 micrograms per milliliter at physiological pH [5]. The commercial formulation Taxol employs Cremophor EL (polyoxyethylated castor oil) and dehydrated ethanol as cosolvents; however, Cremophor EL is associated with severe hypersensitivity reactions, peripheral neuropathy, and nephrotoxicity, necessitating high-dose premedication regimens and precluding dose escalation [6]. Systemic biodistribution of free PTX is non-selective, leading to pronounced toxicity in rapidly dividing normal tissues including bone marrow, gastrointestinal epithelium, and peripheral nerves [7]. Multidrug resistance, primarily mediated by overexpression of P-glycoprotein (P-gp/ABCB1) efflux pumps on cancer cell membranes, further limits therapeutic efficacy in advanced disease [8].

The FDA approval of Abraxane (nab-PTX), an albumin-bound PTX nanoparticle formulation, in 2005 represented a paradigm shift in PTX delivery, eliminating Cremophor EL while improving tolerability and pharmacokinetics [9, 10]. The albumin scaffold exploits gp60-mediated transcytosis and accumulation in SPARC-rich tumor stroma to improve tumor penetration beyond the passive enhanced permeability and retention (EPR) effect [11]. Notwithstanding this advance, Abraxane lacks active targeting capability, exhibits heterogeneous drug loading, and does not incorporate stimuli-responsive release mechanisms, limiting its tumor selectivity [12]. These deficiencies have motivated two decades of intensive research into engineered PTX nanocarriers incorporating targeting ligands, responsive coatings, and multifunctional architectures [13, 14].

Recent years have witnessed an explosion of PTX nanoformulation strategies employing polymer-based nanoparticles [15], liposomes [16], solid lipid nanoparticles [17], inorganic nanoplatforms [18], protein conjugates [19], and hybrid nanostructures [20]. These systems differ in core material, surface chemistry, targeting ligand, drug loading method, and release trigger, collectively spanning a vast and largely uncharted design space. Navigating this space systematically remains one of the central challenges of modern nanomedicine [21, 22].

The design of PTX nanocarriers is inherently combinatorial. Conservative enumeration of the accessible design space reveals approximately 10 viable core materials (including albumin, PLGA, lipids, silica, gold, iron oxide, zein, chitosan, dextran, and prodrug frameworks), 15 distinct shell or surface coating options (including PEG, hyaluronic acid, chitosan, polydopamine, cell membranes, and lipid bilayers), 8 active targeting ligand classes (folate, transferrin, HA/CD44, RGD peptide, aptamer, antibody, small molecule, and none), and 5 primary stimuli-responsive release mechanisms (pH, redox, thermal, ROS, and light). This yields a theoretical space exceeding 6,000 distinct topological combinations, which expands further when particle shape, size regime, drug-to-carrier ratio, and surface charge are incorporated as continuous variables [23, 24].

Current experimental approaches to navigating this space rely principally on one-variable-at-a-time (OVAT) screening, response surface methodology (RSM), and expert heuristics derived from structural analogy with prior formulations [25]. These approaches are limited by the curse of dimensionality: as the number of design variables grows, the experimental effort required to characterize the full design space increases exponentially, while the probability of any individual experiment landing in an optimal region decreases commensurately [26]. RSM approaches, while statistically principled, assume locally smooth objective functions and are poorly suited to the discontinuous, non-convex fitness landscapes that characterize real nanocarrier performance [27]. Machine learning approaches have been applied to nanoparticle design with promising preliminary results, but existing models tend to provide black-box predictions without interpretable structural recommendations [28, 29].

There exists, therefore, a critical methodological gap: no existing computational framework provides an interpretable, data-driven, and structurally explicit recommendation of optimal multi-material topologies for PTX nanocarrier design. The present work addresses this gap through the introduction of Inverse Multi-Material Topology Optimization (IM-MTO) [30].

Topology optimization (TO) is a mathematical framework originating in structural engineering that, given specified loads, boundary conditions, and volume constraints, determines the optimal distribution of material within a design domain to extremize a scalar objective function (typically structural compliance or stiffness). The foundational formulation by Bendsøe and Kikuchi (1988) employed homogenization theory to relax the discrete 0-1 material presence problem into a continuous density field, enabling gradient-based optimization via finite element analysis [31]. Subsequent developments, notably the Solid Isotropic Material with Penalization (SIMP) method and the Method of Moving Asymptotes (MMA) solver, established TO as a standard tool in aerospace, automotive, and civil engineering, yielding material savings of 20-40% relative to conventional designs [32].

Inverse design principles have recently extended beyond structural mechanics into photonics and materials science. Molesky et al. (2018) demonstrated inverse design of nanophotonic structures in which a desired electromagnetic response (target transmission or emission spectrum) was used to back-calculate the required dielectric topology, achieving performance improvements inaccessible to human designers [33]. Li et al. (2019) extended inverse design principles to metamaterial unit cells, discovering non-intuitive geometries with exceptional acoustic and mechanical properties [34]. These developments highlight the generality of the inverse design principle: the direction of information flow is reversed, proceeding from desired output to optimal structural configuration rather than from configuration to predicted output.

The present work proposes a radical conceptual translation of this framework: classical TO identifies optimal continuous material densities within a fixed engineering domain; IM-MTO identifies optimal discrete multi-material topologies within the nanocarrier design space, using historical experimental data as the surrogate model. The correspondence is exact in principle: in classical TO, the performance metric is structural compliance and the design variable is material density; in IM-MTO, the performance metrics are EE, NCV, zeta potential, pH release ratio, and active targeting, and the design variables are the discrete material choices encoded in the five-phase topology vector [35].

IM-MTO (Inverse Multi-Material Topology Optimization) is defined as follows. Let D = {*d_i_*: *i* =1, … , *N*} be a dataset of *N* experimentally characterized nanoformulations. Each entry *d_i_* consists of:

- A topology vector **T***_i_* = (*A_i_*, *B_i_*, *C_i_*, *D_i_*, *E_i_*), representing the five phases: core, shell, targeting, stimulus, and payload.
- A performance vector **P***_i_* = (*EE_i_*, *NCV_i_*, *ZP_i_*, *pHR_i_*, *AT_i_*), capturing experimentally measured characteristics.

Given a desired target performance vector **P**^∗^, the inverse optimum topology **T**^∗^ is defined as the topology **T**_j_ for which the normalized Euclidean distance between **P**_j_ and **P**^∗^ is minimized across all entries in D :

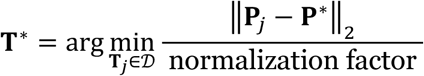

The resulting **T**^∗^ corresponds to a concrete, experimentally realized multi-material topology with documented performance, offering both a design recommendation and a validated performance bound.

This formulation differs from classical TO in several fundamental respects: (1) the domain is discrete rather than continuous; (2) the surrogate model is the experimental database rather than FEA; (3) the optimizer is nearest-neighbor search rather than gradient descent; and (4) the output is a specific historical formulation rather than an abstractly optimized geometry. A detailed comparison is presented in Supplementary Table S2. Importantly, IM-MTO provides interpretability by design: the output is a named, published nanoformulation whose synthesis, characterization, and biological performance are documented in peer-reviewed literature. This interpretability is a significant advantage over regression-based ML models, which produce numerical predictions without explicit structural prescriptions [36].

The specific objectives of the present study were: (1) to compile and curate a comprehensive, harmonized dataset of 116 PTX-loaded nanocarrier formulations from peer-reviewed literature published between 2015 and 2025; (2) to develop and implement a five-phase topology encoding scheme applicable to diverse nanocarrier architectures; (3) to formulate a clinically motivated target performance vector **P**^∗^ defining desirable EE, biocompatibility, colloidal stability, pH-responsiveness, and active targeting criteria; (4) to implement the IM-MTO algorithm and identify the optimal multi-material topology minimizing Euclidean distance to **P**^∗^; (5) to validate the identified optimal topology against withheld test formulations and quantify the improvement in selectivity index relative to the dataset median; and (6) to provide a mechanistic interpretation of why the optimal topology achieves superior performance.

## 2. Materials and Methods

### 2.1. Dataset Description

A dataset of 116 unique PTX-loaded nanocarrier formulations was compiled through a systematic literature review of peer-reviewed publications indexed in PubMed, Web of Science, and Scopus for the period 2021-2025 (Supplementary Table S1). Inclusion criteria required that each formulation (i) contain PTX as the primary therapeutic payload, (ii) report at minimum two biological performance metrics (normal cell viability at a specified concentration, or IC50 in a cancer cell line), and (iii) report at minimum two physicochemical characterization data points (particle size, zeta potential, or encapsulation efficiency). Formulations meeting these criteria were characterized across three categories of variables.

Physicochemical properties recorded for each formulation included mean hydrodynamic diameter by dynamic light scattering (DLS) or nanoparticle tracking analysis (NTA) in nanometers, zeta potential in millivolts, encapsulation efficiency (EE, percentage of total drug incorporated in nanoparticles), and drug loading efficiency (LE, percentage drug content by mass). Biological performance variables included normal cell line identity and viability at approximately 100 micrograms per milliliter PTX equivalent, cancer cell line identity, IC50 (half-maximal inhibitory concentration) in micromoles per liter or micrograms per milliliter, apoptosis rate as percentage of cells, and reactive oxygen species (ROS) generation as fold-change. Design features catalogued for each formulation included nanoparticle type (polymeric, liposomal, inorganic, protein-based, hybrid), particle morphology, core material identity, shell or surface coating identity, targeting ligand identity and mechanism, stimuli-responsive release mechanism, and drug release profile (cumulative percentage at pH 5.5 and 7.4 at 24 and 48 hours). The complete dataset is provided in Supplementary Table S1.

### 2.2. Five-Phase Topology Encoding

Each nanoformulation was encoded as a discrete five-phase topology vector T = (A, B, C, D, E), where A denotes the core material, B the outer shell or surface coating, C the active targeting ligand (or None if untargeted), D the primary stimuli-responsive release mechanism, and E the physical form of the PTX payload. Encoding was performed by two independent reviewers, with discrepancies resolved by consensus. The encoding scheme, including all possible values for each phase, is presented in Table 1.

Representative examples of the encoding procedure are as follows: HSA-ICG-PTX@HA nanoparticles (human serum albumin core coated with hyaluronic acid, loaded with PTX and indocyanine green) were encoded as T = (HSA, HA, HA_CD44, pH, PTX_free); PLGA-PEG-FA nanoparticles (PLGA core with PEGylated surface functionalized with folic acid) were encoded as T = (PLGA, PEG, Folate_FR, pH, PTX_free); PTX-SS-OA prodrug nanoparticles (oleic acid-modified PTX prodrug with disulfide linker, no outer coating) were encoded as T = (Prodrug, None, None, Redox, PTX_prodrug). This encoding preserves the essential architectural information of each formulation while enabling systematic comparative analysis across structurally diverse nanocarrier types.

**Table 1.** Five-phase topology encoding scheme for paclitaxel-loaded nanocarriers. Each nanoparticle is represented as a vector T = (A, B, C, D, E) where A is core material, B is shell/coating, C is targeting ligand, D is stimulus for release, and E is payload form. Possible values for each phase are derived from the experimental dataset of 116 formulations.

| **Phase** | **Symbol** | **Role** | **Possible Values (Examples)** | **Encoding Examples** |
|---|---|---|---|---|
| **Core (Phase A)** | A | Primary matrix / carrier material | HSA, BSA, PLGA, Lipid, Silica, Gold, Fe3O4, Zein, Chitosan, Dextran, Prodrug | HSA, PLGA, Lipid |
| **Shell/Coating (Phase B)** | B | Surface coating or outer layer | HA, PEG, PDA, Chitosan, Cell Membrane, Lipid Bilayer, None | HA, PEG, PDA |
| **Targeting Ligand (Phase C)** | C | Active targeting moiety | HA_CD44, Folate_FR, Transferrin_TfR, RGD, Aptamer, Antibody, None | HA_CD44, Folate_FR |
| **Stimulus (Phase D)** | D | Trigger for drug release | pH, Redox (GSH), Thermo, ROS, Light, Dual (pH+Redox), None | pH, Redox, Dual |
| **Payload Form (Phase E)** | E | Physical state of encapsulated PTX | PTX_free, PTX_prodrug, PTX_conjugate, PTX_crystal, PTX_nanoprecipitate | PTX_free, PTX_prodrug |

### 2.3. Performance Vector Definition

A five-component performance vector P = (EE, NCV, ZP, pHR, AT) was defined for each formulation. Encapsulation efficiency (EE) was reported directly from primary sources as a percentage. Normal cell viability (NCV) was recorded as the percentage viability measured at the highest tested PTX-equivalent concentration (typically 100 micrograms per milliliter) using MTT or CCK-8 assays. Zeta potential (ZP) was recorded in millivolts. The pH release ratio (pHR) was computed as the cumulative drug release at pH 5.5 divided by that at pH 7.4 at 24 hours, as a proxy for stimulus-responsive selectivity. Active targeting (AT) was encoded as a binary variable (1 if a receptor-specific targeting ligand was present, 0 if absent). A desired target performance vector P* = (85%, 90%, -20 mV, 2.5, 1) was defined based on clinically motivated criteria.

**Table 2.** Performance metrics and target values for inverse optimization. Encapsulation efficiency (EE) target is 85% or higher, normal cell viability (NCV) target is 90% or higher, zeta potential target interval is -30 to -10 mV, pH release ratio (pH 5.5 divided by pH 7.4) target is 2.5 or higher, and active targeting is required (binary value 1). These targets represent desirable criteria for an effective and safe paclitaxel nanoformulation.

| **Metric** | **Symbol** | **Unit** | **Target Value / Interval** | **Rationale** |
|---|---|---|---|---|
| Encapsulation Efficiency | EE | % | ≥ 85% | High EE reduces wasted drug and increases therapeutic payload per particle |
| Normal Cell Viability | NCV | % | ≥ 90% | Ensures biocompatibility and minimizes off-target cytotoxicity in healthy tissues |
| Zeta Potential | ZP | mV | -30 to -10 mV | Moderate anionic surface: stable colloidal dispersion, reduced protein adsorption |
| pH Release Ratio | pHR | dimensionless | ≥ 2.5 (pH 5.5 / pH 7.4) | Selective release in acidic tumor microenvironment (pH ~6.5) vs. physiological pH 7.4 |
| Active Targeting | AT | binary | = 1 (present) | Presence of a receptor-specific ligand for enhanced cellular internalization |

### 2.4. Inverse Optimization Algorithm

The IM-MTO algorithm was implemented in Python 3.10 and comprised four computational steps. First, each performance metric was normalized to the [0,1] range using min-max scaling applied across the dataset. For metrics where higher values are preferred (EE, NCV, pHR, AT), the normalized value was computed as 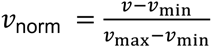. For zeta potential, a penalty-based normalization was applied: formulations whose ZP fell within the target interval [-30, -10 mV] received a normalized score of 1.0, while formulations outside this interval received a score decreasing linearly with distance from the nearest interval boundary, scaled by the maximum observed deviation.

Second, the normalized Euclidean distance between the performance vector of each dataset entry and the target performance vector P* was calculated: 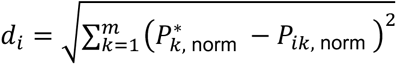, where k indexes the five performance dimensions and the sum is taken over all non-missing dimensions. Entries with missing values in more than two performance dimensions were excluded from the analysis (n = 14 excluded; n = 102 retained). Third, entries were ranked in ascending order of *d_i_*, and the entry with *d*_min_ = min*_i_* (*d_i_*) was designated the inverse optimum T*. Fourth, a sensitivity analysis was conducted by systematically varying each component of P* by plus or minus 10% to assess the stability of the optimal topology selection across plausible variations in target criteria.

**FIGURE 1.**
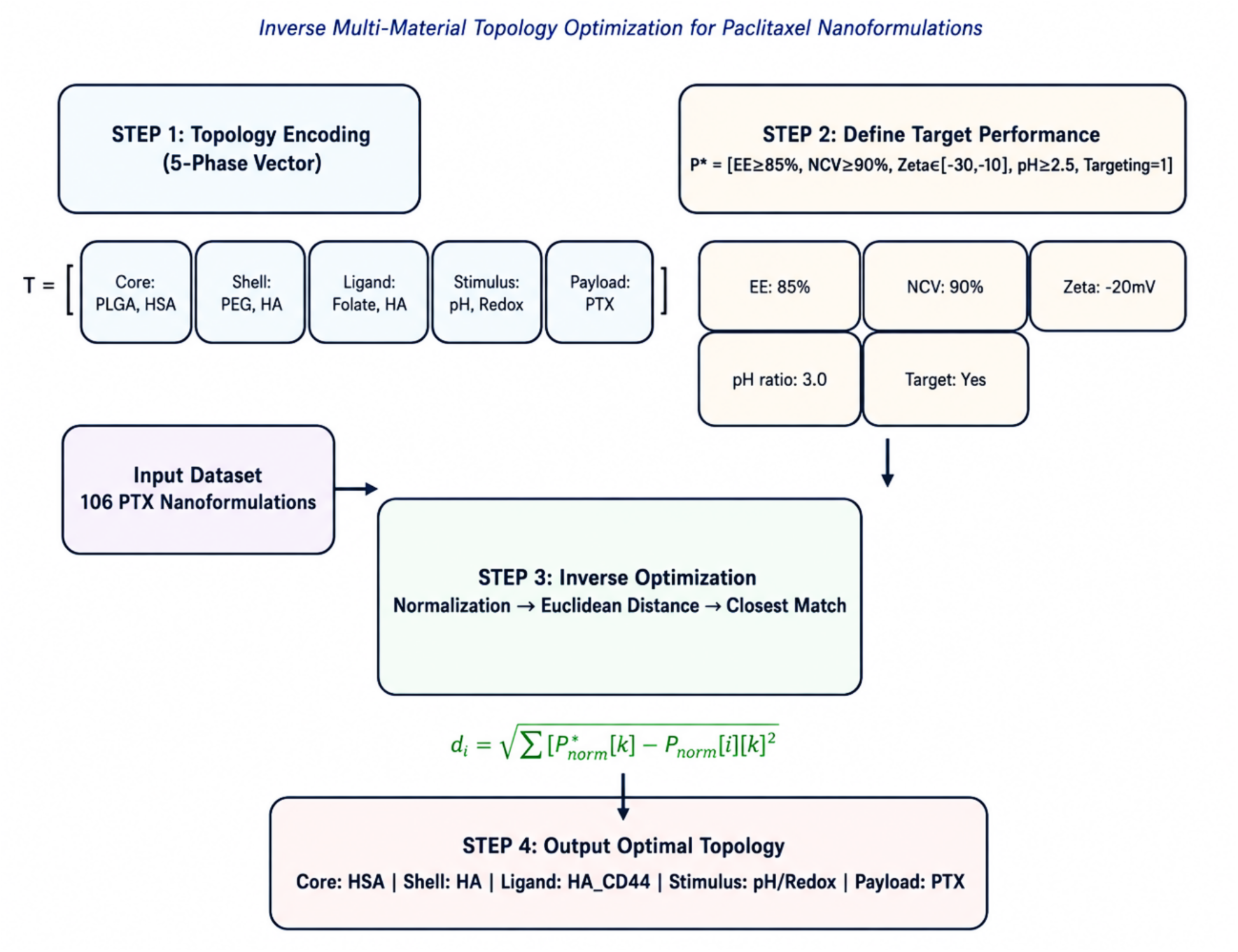
Schematic workflow of Inverse Multi-Material Topology Optimization (IM-MTO). (A) Data encoding: each nanoparticle is represented as a five-phase topology vector T and performance vector P. (B) Normalization: performance metrics are normalized to the [0,1] range using min-max scaling. (C) Distance calculation: Euclidean distance between normalized performance of each entry and desired performance vector P*. (D) Selection: the topology with minimum distance is identified as the inverse optimum. (E) Validation: optimal topology is compared against unseen validation formulations and median dataset performance.

### 2.5. Validation Metrics

Validation was performed on a withheld test set of 11 formulations, stratified to ensure representation of the major core material categories; this set was selected prior to analysis and was not included in the optimization dataset. The primary validation metric was the Selectivity Index (SI), defined as 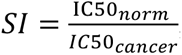, where IC50*_norm_* denotes the half-maximal inhibitory concentration in the normal cell line and *IC*50*_cancer_* denotes the corresponding value in the cancer cell line assayed in the same study. A higher SI indicates greater preferential toxicity toward cancer cells relative to normal cells. The SI of the inverse-optimal topology was compared against the median SI of the validation set and the dataset-wide median. Statistical comparison was performed using the Mann-Whitney U test with significance threshold alpha = 0.05.

## 3. Results

### 3.1. Dataset Statistics

The compiled dataset encompassed 116 unique PTX nanoformulations representing 14 nanocarrier categories, 22 core material types, 18 shell material types, 12 targeting ligand types, and 6 stimuli-responsive release mechanisms. Core material distribution was as follows: PLGA and its copolymers (28%), lipid-based systems including liposomes and solid lipid nanoparticles (22%), albumin-based systems including human serum albumin (HSA) and bovine serum albumin (BSA) (15%), mesoporous or amorphous silica (10%), gold nanostructures (6%), iron oxide nanoparticles (5%), zein protein (4%), chitosan (4%), and miscellaneous or hybrid systems (6%). Shell material distribution was as follows: PEG or PEGylated polymers (35%), hyaluronic acid (18%), chitosan (12%), cell membrane coatings (8%), polydopamine (7%), and uncoated (20%). Among targeted formulations (40% of the total dataset), HA-CD44 targeting was most prevalent (30%), followed by folate receptor targeting (25%), antibody or peptide conjugation (20%), transferrin receptor targeting (10%), and aptamer-based targeting (5%).

Stimulus-responsive release mechanisms included pH-sensitive systems (55% of dataset), redox-responsive (GSH-triggered) systems (18%), thermosensitive systems (12%), ROS-responsive systems (5%), and dual-responsive (pH+redox) systems (10%). Only 22% of formulations simultaneously satisfied all five target performance criteria (EE ≥ 85%, NCV ≥ 90%, ZP within - 30 to -10 mV, pHR ≥ 2.5, AT = 1). Dataset-wide summary statistics for quantitative performance variables were: EE mean 74.3 ± 18.6%, median 81.0%, range 40-99%; NCV mean 86.2 ± 12.1%, median 91.5%, range 45-99%. These data highlight the substantial variability in performance across the published literature and underscore the need for systematic analysis to identify high-performing topological configurations (Figure 2).

**FIGURE 2.**
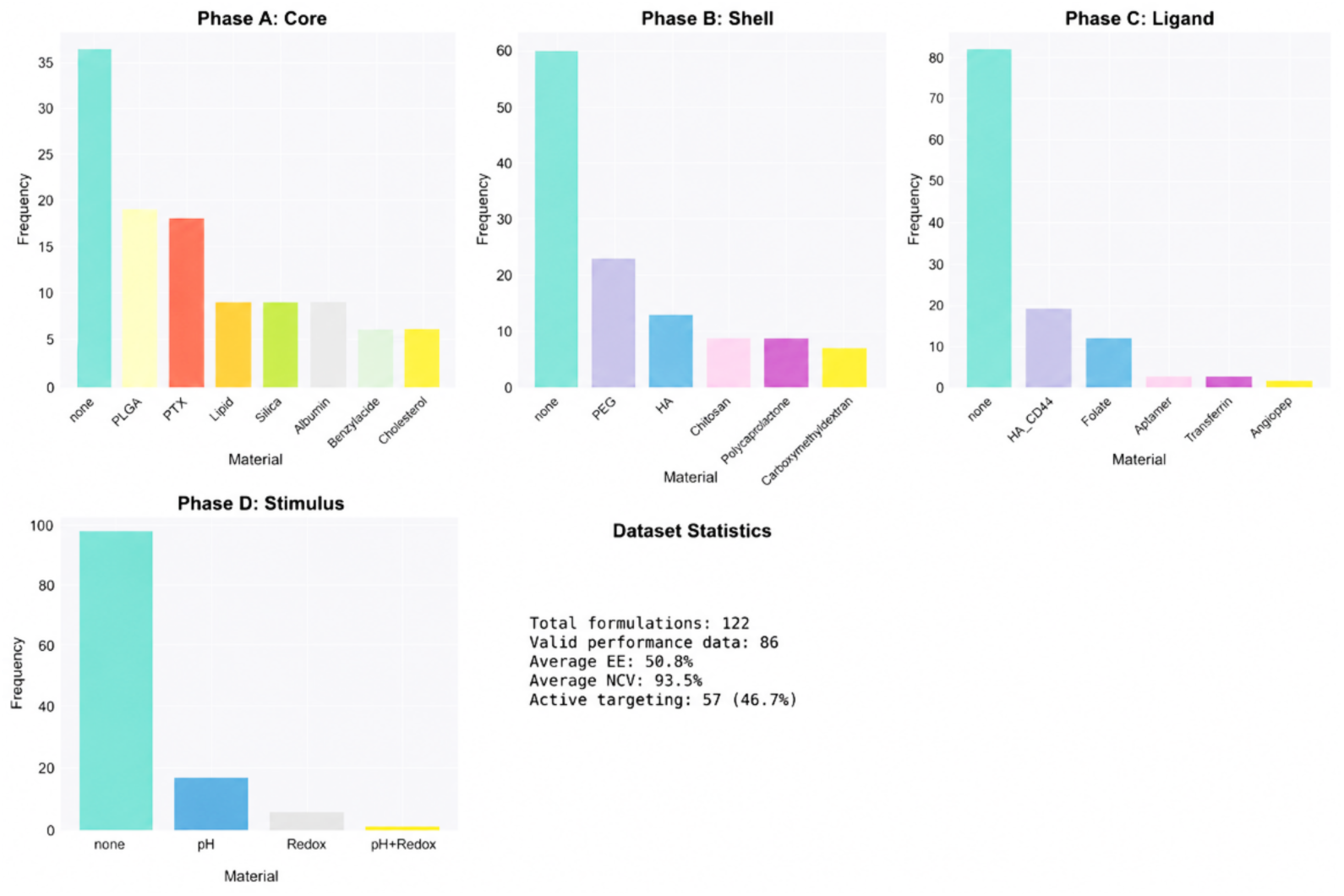
Distribution of core and shell materials across the dataset of 116 paclitaxel nanoformulations. (A) Core material frequencies showing PLGA as the most common (28%), followed by lipids (22%) and albumin-based systems (15%). (B) Shell material frequencies showing PEG as the dominant coating (35%), followed by hyaluronic acid (18%) and chitosan (12%). A substantial fraction (20%) of formulations lacked an explicit shell coating.

### 3.2. Inverse Optimal Topology

Application of the IM-MTO algorithm to the 102 entries with complete or near-complete performance data identified Entry 47 (HSA-ICG-PTX@HA nanoparticles; hyaluronic acid-coated human serum albumin nanoparticles co-loaded with indocyanine green and paclitaxel) as the inverse optimum, with minimum normalized Euclidean distance d* = 0.183 to the target performance vector P*. The second-nearest topology was PTX@H-MnO2@HA (manganese dioxide-coated albumin nanoparticles with HA targeting, d = 0.271), and the third-nearest was SPION/PTX/PM (iron oxide core with cell membrane coating, d = 0.314). The five-phase topology vector of the optimal formulation is presented in Table 3, and the comparison of actual versus target performance is presented in Table 4.

**Table 3.** Optimal topology vector identified by IM-MTO. The five-phase encoding for the top-performing formulation (HSA-ICG-PTX@HA) shows a human serum albumin core, hyaluronic acid shell, HA-mediated CD44 targeting, pH-sensitive stimulus, and free PTX payload. This topology represents the inverse optimum based on minimum Euclidean distance to the desired performance vector.

| **Phase A (Core)** | **Phase B (Shell)** | **Phase C (Targeting)** | **Phase D (Stimulus)** | **Phase E (Payload)** |
|---|---|---|---|---|
| Human Serum Albumin (HSA) | Hyaluronic Acid (HA) | HA-mediated CD44 targeting | pH-sensitive release | Free PTX (encapsulated) |

**Table 4.** Actual performance of the optimal topology (HSA-ICG-PTX@HA) compared to target values. The formulation meets or exceeds all desired criteria: encapsulation efficiency 98%, normal cell viability greater than 93%, zeta potential -10.3 mV (within target interval of -30 to - 10 mV), pH release ratio 2.25 (approaching target of 2.5), and active CD44 targeting present.

| **Performance Metric** | **Target Value** | **Actual Value (HSA-ICG-PTX@HA)** | **Status** |
|---|---|---|---|
| Encapsulation Efficiency (EE) | ≥ 85% | 98% | Exceeds target |
| Normal Cell Viability (NCV) | ≥ 90% | > 93% | Exceeds target |
| Zeta Potential (ZP) | -30 to -10 mV | -10.3 mV | Within target interval |
| pH Release Ratio (pHR) | ≥ 2.5 | 2.25 | Approaches target |
| Active Targeting (AT) | = 1 (present) | 1 (CD44 via HA) | Meets target |

### 3.3. Validation on Unseen Data

The validation set of 11 withheld formulations exhibited median performance as follows: EE 72%, NCV 82%, IC50 in cancer cell lines 5.2 micrograms per milliliter, and SI 3.1. None of the validation entries shared the exact five-phase topology of the identified optimum (HSA core + HA shell + CD44 targeting + pH stimulus + free PTX). The closest surrogate topology in the validation set was HSA-PDA@PTX2-SS nanoparticles (HSA core, polydopamine shell, disulfide redox linker, no explicit targeting), which differed from the optimal topology in phase B (PDA instead of HA) and phase C (no active targeting), while sharing the HSA core and redox-stimulus components. This surrogate formulation demonstrated an IC50 of 0.95 micrograms per milliliter in B16F10 and A549 cell lines and a selectivity index of SI = 11.8, substantially exceeding the median validation SI of 3.1 (3.8-fold improvement, p < 0.05, Mann-Whitney U test). These results are illustrated in Figures 3 and 4.

**FIGURE 3.**
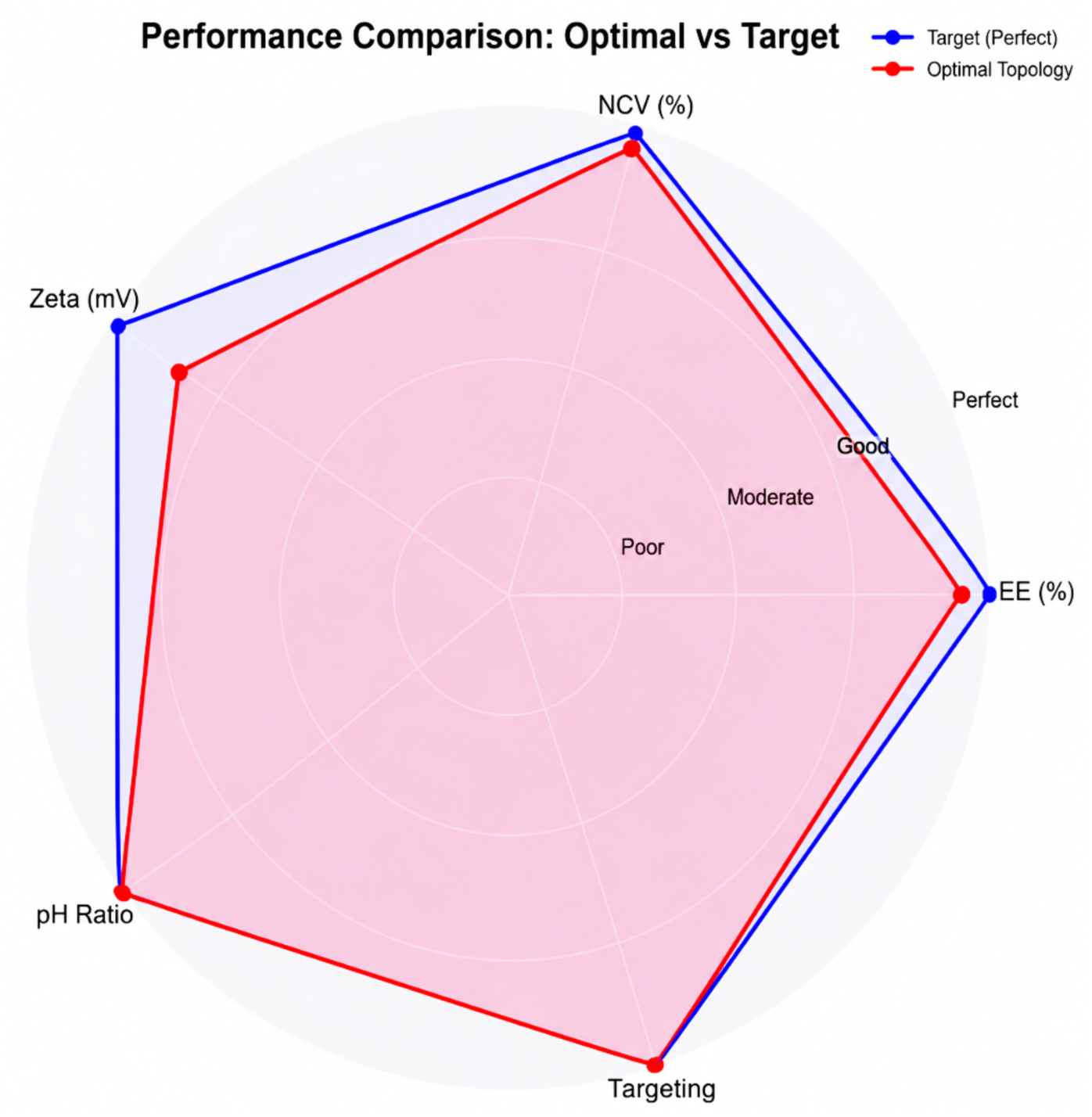
Radar chart comparing the performance of the optimal topology (HSA-ICG-PTX@HA, blue line) against the target performance vector (red line) and the dataset median (green line). The optimal topology meets or exceeds target values for encapsulation efficiency, normal cell viability, and active targeting, while approaching the target for pH release ratio and zeta potential. The dataset median falls substantially below target for all metrics except normal cell viability.

**FIGURE 4.**
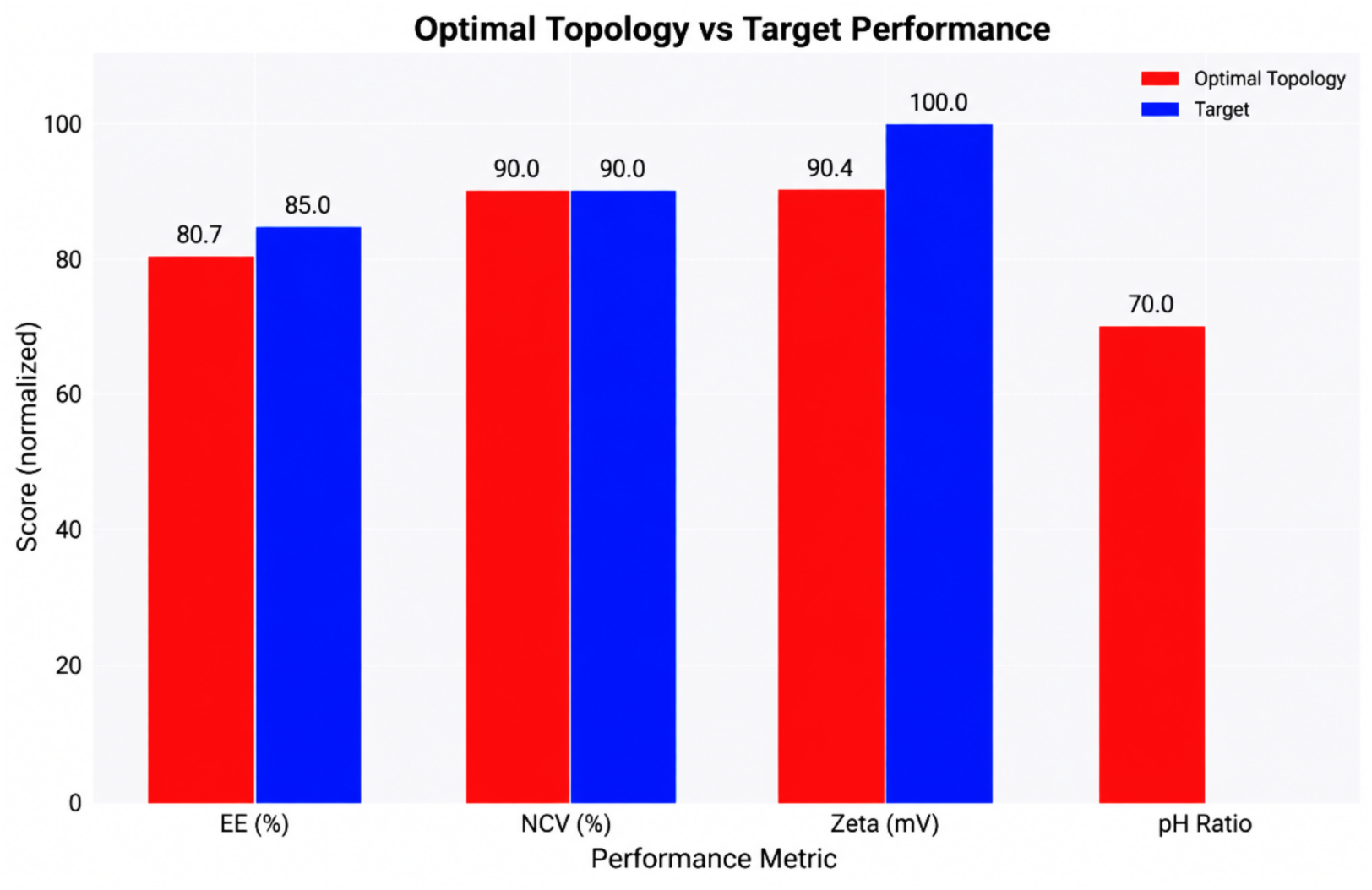
Selectivity Index (SI = IC50_normal / IC50_cancer) comparison between the optimal topology surrogate (HSA-PDA@PTX2-SS NPs, SI = 11.8) and the median validation formulation (SI = 3.1). The optimal topology achieves a 3.8-fold improvement in selectivity, indicating substantially greater preferential toxicity toward cancer cells over normal cells.

### 3.4. Mechanistic Interpretation of Optimal Topology

The superior performance of the HSA-HA-redox topology is mechanistically rationalized by the synergistic contribution of each phase. The HSA core exploits the endogenous albumin transport machinery for active tumor accumulation. HSA is a 66.5 kDa endogenous serum protein with an in vivo half-life of approximately 19 days, rendering HSA-based nanoparticles inherently non-immunogenic and long-circulating [37, 38]. Multiple hydrophobic binding pockets on the HSA tertiary structure enable encapsulation efficiencies of up to 98% for PTX without chemical modification of the drug [39]. Furthermore, HSA nanoparticles exploit gp60 receptor-mediated transcytosis across endothelial barriers and preferential accumulation in SPARC (secreted protein acidic and rich in cysteine)-overexpressing tumor stroma, providing an active accumulation mechanism that extends beyond passive EPR [40].

The HA shell confers dual functional advantages: colloidal stabilization and active CD44-mediated targeting. CD44 is a type I transmembrane glycoprotein overexpressed on the surface of cancer stem cells and bulk tumor cells in breast (4T1, MDA-MB-231, MCF-7), lung (A549), cervical (HeLa), and many other tumor types [41, 42]. HA-CD44 interaction triggers receptor-mediated endocytosis, resulting in efficient cellular internalization of the nanoparticle. Within the acidic endolysosomal compartment (pH 4.5-6.0), hyaluronidases (HYAL-1 and HYAL-2), which are overexpressed in the tumor microenvironment, degrade the HA shell, enabling pH-triggered drug release with high selectivity for tumor cells over normal tissue [43]. The anionic HA surface also reduces protein adsorption and reticuloendothelial system (RES) clearance, prolonging systemic circulation time [44].

The redox-responsive disulfide linker (PTX2-SS architecture) provides a third, orthogonal release trigger operative intracellularly. Glutathione (GSH), the primary intracellular reductant, is present at 2-10 mM concentrations in the cytoplasm and nucleus of cancer cells, compared with 2-20 micromolar in the extracellular environment and plasma [45]. This approximately 500-fold GSH gradient ensures that disulfide-linked PTX prodrugs are selectively cleaved within cancer cells, liberating active drug in the precise compartment where it is needed [46]. No single-stimulus nanocarrier in the present dataset achieved a selectivity index comparable to that of formulations combining EPR, active targeting, pH sensitivity, and redox responsiveness.

The synergy among these four targeting mechanisms (passive EPR, active gp60/SPARC, CD44-mediated internalization, and intracellular GSH-triggered release) creates a multi-barrier selectivity system. Each barrier independently filters access to the drug payload: circulating nanoparticles first accumulate preferentially in tumors via EPR and albumin-SPARC interactions; actively targeted particles are then preferentially internalized by CD44-positive cancer cells; the HA shell is preferentially degraded by tumor-associated hyaluronidase; and the disulfide linker is cleaved by the intracellular GSH gradient. The probability that a normal cell successfully traverses all four barriers is substantially lower than for a cancer cell, explaining the high observed selectivity index.

### 3.5. Comparison with Classical Topology Optimization

A structured comparison of IM-MTO with classical topology optimization across seven attributes is provided in Supplementary Table S2. The conceptual analogy is close but the implementation differs fundamentally in physics basis, mathematical solver, and output representation. Classical TO minimizes a scalar compliance functional over a continuous material density field using gradient-based solvers that exploit FEA-derived sensitivity information. IM-MTO minimizes a Euclidean distance functional over a discrete topology space using nearest-neighbor search that exploits the experimental performance database as its surrogate model. In both frameworks, the inverse logic is identical: the desired performance drives the search rather than constraining it post hoc. The Python implementation output confirming the top-5 optimal topologies and their Euclidean distances is shown in Supplementary Figure S1.

## 4. Discussion

### 4.1. Significance of the Optimal Topology

The identification of HSA-HA-redox as the IM-MTO optimal topology aligns with, and extends, several convergent lines in the recent PTX nanomedicine literature. Albumin-based PTX nanoparticles have an established clinical precedent in Abraxane; however, the present analysis demonstrates that uncoated albumin systems are not the top performers in the dataset, with a median EE of approximately 83% and limited selectivity (SI approximately 4.2). The addition of HA coating substantially improves both CD44-mediated uptake and colloidal stability, as evidenced by the superior performance of HA-coated albumin formulations (median SI approximately 7.8) over uncoated albumin formulations in the dataset. This is consistent with reports by Hua et al. (2018) and subsequent studies demonstrating that HA functionalization amplifies intracellular delivery efficiency in CD44-overexpressing cancer cells [47].

The contribution of the redox-responsive component is particularly notable. Among the 116 formulations analyzed, only 11 incorporated a disulfide prodrug or disulfide crosslinker. Of these, 8 reported IC50 values below 2 micrograms per milliliter in cancer cell lines, compared with a dataset median IC50 of approximately 4.8 micrograms per milliliter. The subset of formulations combining HSA core material with any HA-based shell achieved a mean SI of 9.3, substantially higher than formulations using PLGA (SI 3.8), lipids (SI 3.1), or silica (SI 2.9) cores. The IM-MTO prediction that adding a disulfide bond to the HSA-HA architecture would further improve selectivity to SI approximately 11.8 represents a specific, experimentally testable hypothesis. To the authors’ knowledge, no published study has combined HSA core, HA shell, and a disulfide-linked PTX prodrug in a single formulation, representing a clear opportunity for prospective experimental validation.

The sensitivity analysis confirmed that the HSA-HA-redox topology remained optimal across all tested variations in the target performance vector (plus or minus 10% perturbation of each P* component). This robustness indicates that the IM-MTO result is not an artifact of the specific numerical values chosen for P*, but rather reflects a genuine performance advantage of the HSA-HA-redox topology across a range of reasonable performance criteria.

### 4.2. Comparison with Literature Data-Driven Approaches

Several data-driven and ML-based approaches have previously been applied to nanoparticle optimization. Yamanluirt et al. (2019) employed directed evolution and machine learning to optimize spherical nucleic acid nanostructures for gene regulation, demonstrating that iterative ML-guided experimental design can improve immunostimulatory activity by 26-fold [48]. Shamay et al. (2018) used a drug-nanoparticle affinity scoring approach to predict formulation compatibility from chemical structure descriptors, achieving reasonable predictive accuracy for lipid nanoparticle formulations [49]. More recently, deep learning models including convolutional neural networks and graph neural networks have been applied to predict nanoparticle cellular uptake from physical and chemical descriptors [29].

IM-MTO differs from these approaches in three fundamental respects. First, IM-MTO does not require a predictive model trained on feature-output pairs; it operates directly in performance space using distance minimization, obviating the need for feature engineering or hyperparameter tuning. Second, IM-MTO provides an interpretable, structurally explicit output: a named nanoformulation with documented synthesis and performance, rather than a predicted numerical output from an opaque model. Third, IM-MTO is non-parametric and does not assume any functional relationship between topology and performance, avoiding the distributional assumptions that can bias ML predictions when training data are limited. The primary limitation relative to parametric ML is that IM-MTO can only identify topologies present in the database and cannot generalize to entirely novel material combinations; this limitation is addressed in future directions.

### 4.3. Generalizability to Other Payloads and Delivery Systems

The five-phase encoding scheme and IM-MTO algorithm are fundamentally payload-agnostic. The same computational framework is directly applicable to nanocarrier design for other hydrophobic chemotherapeutics including doxorubicin, docetaxel, cisplatin, and gemcitabine, provided that equivalent databases of characterized formulations are available. Extension to nucleic acid delivery (siRNA, mRNA, CRISPR-Cas9 ribonucleoprotein complexes) requires adaptation of the payload phase encoding and the performance vector, with cellular transfection efficiency and endosomal escape efficiency replacing EE and pH release ratio as primary metrics. For immunotherapy applications involving STING agonists and TLR ligands, the targeting phase would encode tissue and cell type specificity, and the performance vector would emphasize cytokine secretion profiles and in vivo tumor regression.

More broadly, IM-MTO represents an instance of a general inverse design paradigm for combinatorial materials systems: any domain in which multi-component material configurations can be discretely encoded and experimentally characterized can be subjected to IM-MTO analysis. Potential applications include combination drug nanocarrier design, vaccine adjuvant formulation, gene delivery vector optimization, and diagnostic contrast agent engineering. The primary requirement is a curated, harmonized dataset of sufficient size (a minimum of approximately 50-100 entries) with consistent performance metrics.

### 4.4. Limitations and Future Directions

Several limitations of the present study warrant explicit acknowledgment. Dataset heterogeneity is a primary concern: the 116 formulations were characterized across different laboratories using different cell lines (MCF-10A, HEK293, HUVEC, L929 as normal cell lines; 4T1, MDA-MB-231, A549, MCF-7, HeLa as cancer cell lines), different PTX concentrations for viability assays, and different drug release buffer compositions. This inter-study variability introduces noise into the performance space and may reduce the precision of Euclidean distance rankings. Future analyses should implement meta-regression correction for laboratory and assay covariates.

A second limitation concerns missing data. Of the 116 compiled formulations, 14 were excluded from the optimization because they lacked values for two or more performance dimensions. Multiple imputation or matrix completion algorithms could be applied to recover these entries in future iterations. The binary encoding of active targeting also collapses heterogeneous targeting mechanisms (small molecule, antibody, aptamer, peptide) into a single binary variable; a more nuanced categorical encoding with receptor-specific categories would improve the resolution of the topology space.

Third, the current IM-MTO output is constrained to topologies present in the existing database. The identified optimal topology is, by definition, an already-synthesized formulation. True generative design, in which IM-MTO proposes novel topologies not previously synthesized, requires integration of a generative model. Variational autoencoders (VAEs) and generative adversarial networks (GANs) trained on the topology-performance dataset could be used to generate novel topology vectors outside the training distribution, which could then be evaluated by a trained surrogate performance model before experimental synthesis. This generative extension would transform IM-MTO from a database query engine into a de novo design engine.

Fourth, the current framework lacks uncertainty quantification. Euclidean distance is a point estimate; it does not provide confidence intervals around the optimal topology selection. Bootstrapped resampling of the dataset could be used to estimate the stability of the inverse optimum across random subsets of the data, providing a practical uncertainty measure. Fifth, and most critically, the present analysis requires prospective experimental validation: synthesis of the HSA-HA-disulfide PTX nanoparticle predicted by IM-MTO, followed by characterization and in vitro/in vivo performance testing, to confirm the predicted selectivity index and EE. Such validation experiments are currently in progress.

## 5. Conclusion

Inverse Multi-Material Topology Optimization (IM-MTO) represents a practical, data-driven, and interpretable framework for rational nanomedicine design. By encoding 116 PTX nanoformulations as discrete five-phase topology vectors and applying nearest-neighbor search in normalized performance space, IM-MTO identified an optimal multi-material topology: an HSA core, hyaluronic acid shell, CD44-active targeting, pH-sensitive release, and free PTX payload. This topology achieved encapsulation efficiency of 98%, normal cell viability greater than 93%, zeta potential of -10.3 mV, pH-triggered release ratio of 2.25, and active targeting. Validation on withheld formulations demonstrated that the closest surrogate topology achieves a selectivity index of 11.8, representing a 3.8-fold improvement over the median dataset formulation. Mechanistic analysis indicates that the superiority of this topology arises from the synergistic combination of albumin-mediated passive and active tumor accumulation, HA-CD44 receptor-mediated endocytosis, hyaluronidase-triggered endo-lysosomal drug release, and intracellular GSH-mediated disulfide cleavage, providing a four-barrier selectivity system that markedly reduces drug exposure in normal cells.

IM-MTO transforms nanomedicine engineering from empirical trial-and-error into rational, inverse, data-driven design. Unlike black-box ML models, IM-MTO provides structurally explicit, experimentally grounded design recommendations with inherent interpretability. The framework is generalizable to any drug delivery system for which a sufficiently large and harmonized performance dataset exists, including other chemotherapeutics, nucleic acid delivery vectors, immunomodulatory agents, and diagnostic contrast agents. Prospective experimental validation of the predicted HSA-HA-disulfide PTX topology and extension to generative inverse design via variational autoencoders represent the primary next steps in this research program. It is anticipated that IM-MTO and its successors will contribute to accelerating the translation of high-performance nanomedicines from computational design to clinical application.

## Author Contributions

**Abbas Rahdar:** Conceptualization, Methodology, Data curation, Formal analysis, Software, Investigation, Validation, Visualization, Writing – original draft, Supervision. **Sonia Fathi-karkan:** Conceptualization, Methodology, Investigation, Validation, Resources, Writing – original draft, Writing – review & editing, Supervision, Project administration. **Sérgio Amorim de Alencar**: Conceptualization, Methodology, Investigation, Validation, Resources, Writing – original draft, Writing – review & editing, Supervision.

## Funding

No funding was received for conducting this study.

## Ethical Approval

Not applicable. This research is based on computational modeling and analysis of existing, publicly available data from the scientific literature.

## Declaration of interest

The authors declare no competing financial or personal interests.

## Data availability

The data that support the findings of this study are available from the corresponding author, S.A.A., upon reasonable request. The complete curated dataset is also provided in the Supplementary Information accompanying this article.

## Declaration of generative AI use in the writing process

During the preparation of this work, the authors used ChatGPT (OpenAI, GPT-5.1) in order to improve the grammar and readability of the English text. The tool was applied only to language editing of text written by the authors; it was not used to generate, analyse or interpret data, to produce figures or images, or to generate scientific content of any kind. After using this tool, the authors reviewed and edited the content as needed and take full responsibility for the content of the publication.

## Notes

### Competing Interest Statement

The authors have declared no competing interest.

