## Supplementary Information for "Inverse Design of Multi-Material Nanocarrier Architectures: A Multi-Criteria Distance-Based Framework"

##### Table of Contents


Supplementary Table S1 ...... Pages 2-7
Supplementary Table S2 ...... Page 8
Supplementary Figure S1 ...... Page 9
Supplementary Note S1 ...... Pages 10-12

**Supplementary Table S1.** *Complete dataset of 116 paclitaxel-loaded nanocarrier formulations with physicochemical properties, biological outcomes, design features, and primary references.*

| Type of nanocomposite | NP Shape | Normal cell line | Cancer cell line | Size of nanocarriers(nm) | Zeta Potential (mV) | Normal cell Cytotoxicity | Loading Efficiency (%) | Encapsulation Efficiency (%) | Thermodynamic Stability | Biocompatibility-biodegradable | Drug Release Profile | pH/Temperature Sensitivity | Cellular Uptake and Mechanism | Selective Toxicity including ROS/Apoptosis | Ref. |
|---|---|---|---|---|---|---|---|---|---|---|---|---|---|---|---|
| **Silver Ferrite–Titanium Dioxide @ Ginsenoside Rh2–Paclitaxel Composite Lipid Nanoparticles($AgFe_2O_4$-$TiO_2$@Rh2-PTX)** | Rod-like crystals (after liposome coating) | HC11 (human mammary epithelial cells) | 4T1 (mouse breast cancer cells) | 144 ± 5.3 | -18 ± 0.42 | >80% viability at 100 µg/mL (HC11 cells) | 0.089 | 0.84 | Good photothermal stability over 4 heating/cooling cycles | Good blood compatibility (Hemolysis <4% at 250 µg/mL); No significant organ damage in vivo | ~62.7% release at pH 5.5; ~39.0% release at pH 7.4 after 72h | pH-sensitive drug release; NIR light (808 nm) sensitive for PTT | Enhanced cellular uptake with Rh2 coating; Mechanism likely involves improved interaction with cell membrane | Significant ROS generation; Induces apoptosis (27.5% early apoptosis with NIR); High selective cytotoxicity to cancer cells ($IC_{50}$ = 5.0 ± 1.4 µg/mL with NIR) | [1] |
| **Paclitaxel-loaded Hollow Manganese Dioxide coated with Hyaluronic Acid(PTX@H-$MnO_2$@HA)** | Hollow spherical / Rough surface (after HA coating) | HEK293 (human embryonic kidney cells) | 4T1 | 138 | -23 | Minimal effect on HEK293 and Huh7 cell viability | (Drug Loading) 47.5% | 0.743 | Stable under neutral pH; degrades rapidly at acidic pH (pH 5.0) | Good biocompatibility; No significant organ damage or side effects in vivo | 87.4% cumulative release at pH 5.0; 19.8% at pH 7.4 after 24h | pH-sensitive drug release and degradation; MRI contrast agent (releases $Mn^{2+}$ in acidic TME) | Enhanced uptake in CD44-high 4T1 cells via HA-CD44 receptor targeting; Uptake twice that of non-targeted NPs | Significant induction of apoptosis and cell cycle arrest (G0/G1 phase); High cytotoxicity to cancer cells; Enhanced in vivo tumor suppression | [2] |
| **(PTX)-loaded adenosine -conjugated PLGA nanoparticles** | Spherical with smooth surfaces | RBCs from Swiss albino mice (for hemolysis testing) | MDA-MB-231 (human), 4T1 (mouse) – both Triple-Negativ | 135 ± 12 | −8.52 ± 3.65 | Not tested in vitro | 0.075 | 79.26 ± 2.52% | Stable for 6 months; no significant change in size or appearance | Hemocompatible and biocompatible with negligible toxicity to normal cells | Sustained and pH-sensitive release (faster at acidic pH typical of tumor | pH-sensitive release | Adenosine receptor-mediated endocytosis | High selectivity with increased apoptosis in cancer cells, lower IC50 | [3] |

| | | | | | | | | | | | | | | | |
|---|---|---|---|---|---|---|---|---|---|---|---|---|---|---|---|
| | | | e Breast Cancer | | | | | | | | environment) | | | compared to free drug | |
| **Ginsenoside Rg3-based Liposomes loaded with Paclitaxel (Rg3-PTX-LPs)** | Spherical | MCF-7 | MCF-7/T (Taxol-resistant human breast cancer cells) | 88.7 ± 0.99 | -39.10 ± 0.781 | $IC_{50}$ of Rg3-PTX-LPs in MCF-7 cells: 0.02 µg/mL | 10.02 ± 0.195 | 96.50 ± 1.697 | Good stability in PBS with 10% FBS at 37°C for 48h (minor size change) | Biocompatible (No significant body weight change or pathological alterations in organs) | Sustained release; <60% PTX released after 48h. Faster release at acidic pH. | pH-sensitive (faster Rg3 release at pH 5.5 and 6.4 vs. pH 7.4) | Uptake is ~2x higher than conventional liposomes. Mechanism: GLUT-1 transporter-mediated. | Induces Apoptosis (51.73% apoptotic cells in MCF-7/T). Downregulates P-gp and PD-L1. Remodels TME (Repolarizes M2 to M1 macrophages, suppresses MDSCs, decreases TAFs & collagen). Inhibits IL-6/STAT3/p-STAT3 pathway. | [4] |
| **Paclitaxel-Loaded Lipid-Coated Magnetic Nanoparticles (PTX-LMNP)** | Core: Roughly spherical magnetic nanoparticles (MNP). Full PTX-LMNP structure: Lipid-coated sphere | Not explicitly tested in this study. | B16F10 (Murine melanoma cells) | Mean Hydrodynamic Diameter: ~90 nm (for optimal PTX-LMNP with SO). MNP Core: ~15 nm (from TEM). | Not provided. | no normal cell line tested | 2.2 ± 0.6% | Entrapment Efficiency (EE): 81.2 ± 0.3% | Good colloidal stability (no significant size/PDI change for 30 days at 4°C; freeze-dried samples stable for 60 days at 25°C). | Implied by components: Lipid coating (phosphatidylcholine, sodium oleate) and manganese ferrite ($MnFe_2O_4$) are considered biocompatible. No explicit degradation study. | Sustained release. Temperature and MHT-triggered. ~50% release after ~10h at 43°C or after MHT pre-treatment. Best fit by Baker-Lonsdale model. | Temperature-sensitive. Release is enhanced at higher temperatures (43°C) and by Magnetic Hyperthermia (MHT). | Uptake demonstrated (internalization within 1h). Specific mechanism not deeply investigated, but lipid coating is expected to facilitate interaction with cells. | Cytotoxicity: $IC_{50}$ of PTX-LMNP = 0.4 ng/mL (PTX). Synergistic Effect: PTX-LMNP + MHT caused 95% cell death in short-term assay. Mechanism: Primarily attributed to the chemotherapeutic | [5] |

| | | | | | | | | | | | | | | |
|---|---|---|---|---|---|---|---|---|---|---|---|---|---|---|
| | | | | | | | | | | | | | action of PTX (induces cell death, likely apoptosis, though not explicitly measured via ROS/Apoptosis assays). MHT triggers PTX release and enhances cytotoxicity. | |
| **Human Serum Albumin Nanoparticles (HSA NPs) embedded with a redox-responsive prodrug conjugate** | Spherical | Not explicitly tested in this study. | MDA-MB-231, MCF-7, KB, HeLa | ~120 nm (114 - 121 nm range from DLS, confirmed by TEM) | -14 to -17 mV | Not provided (no normal cell line tested). Demonstrated low systemic toxicity in vivo. | Drug Loading (DL): 29.78% (maximum, at 25:1 feed ratio) | Entrapment Efficiency (EE): 94.16% (maximum, at 25:1 feed ratio) | Good colloidal stability (no precipitate formation, stable size over time). Formation driven by strong electrostatic and hydrophobic interactions. | biocompatible (HSA is endogenous) and bioresorbable | Redox-responsive, sustained release. 13.2% release without GSH; 53.5%, 81.3%, and 92.3% release with 1, 10, and 20 mM GSH after 30h. | Not pH or temperature-sensitive. Redox-sensitive (triggered by Glutathione - GSH). | Improved cellular uptake compared to free PTX (confirmed by HPLC). Mechanism: Endocytosis facilitated by HSA (implied by EPR effect and SPARC receptor interaction). | Induces high apoptosis (up to 72.7%) with selective tumor toxicity via GSH-triggered PTX release, enabling safe high-dose therapy (60 mg/kg). | [6] |
| **Paclitaxel-loaded, PEG-coated, MUC1 aptamer-conjugated gold nanoparticles (PTX/PEG-AuNPs@antiMUC1)** | Spherical | Not specified in the study | MCF-7 (MUC1-positive), MDA-MB-231 (MUC1-negative) | ~89.7 ± 2 | +1 ± 2.0 | Not evaluated | Not explicitly mentioned | ~86% | Good colloidal stability (14 days in PBS, 6 days in PBS+10% FBS) | Biocompatible (PEG-modified), biodegradability not specified | pH- and NIR-dependent; ~62% at pH 5.4 after 48h with NIR | pH-dependent release(faster at pH 5.4 vs. 7.4) and temperature sensitivity via NIR-triggered hyperthermia | Enhanced uptake in MCF-7 via MUC1-mediated endocytosis | Apoptosis via Caspase-3↑, Bax↑, Bcl-xL↓; selective toward MUC1+ cells | [7] |
| **Paclitaxel-loaded Folic Acid–** | Not explicitly | MCF-10A (human | MCF-7 (human breast | 146 ± 4 | +15.4 ± 0.4 | High biocompatibility | 0.146 | 0.73 | Stable inclusion complex | Biocompatible (chitosan-based), | pH-dependent; | pH-sensitive (BM-SA stopper | Receptor-mediated endocytosis | Selective toxicity to cancer | [8] |

| | | | | | | | | | | | | | | | |
|---|---|---|---|---|---|---|---|---|---|---|---|---|---|---|---|
| **Chitosan–Cyclodextrin/ Benzimidazole–Stearic Acid pH-sensitive tumor-targeting supramolecular inclusion complex (FA–CS–CD/BM-SA)** | specified (nanoparticulate complex) | normal mammary epithelial cells) | cancer), 4T1 (murine breast cancer) | | | (>95% cell viability with blank complex) | | | ($K = 379.7\ M^{-1}$ for PTX) | biodegradable components | significantly higher release at pH 5.2 vs. 7.4 | dissociates at acidic pH) | via folate receptors (FA targeting) | cells; enhanced apoptosis via targeted delivery (no specific ROS data) | |
| **Paclitaxel-Loaded Cationic Lipid-Functionalized Lyotropic Liquid Crystalline Cubosome Nanoparticles** | Cubosomes (nanoparticles with internal bicontinuous cubic structure) | CHO (Chinese Hamster Ovary) | PC-3, DU-145 (prostate), AGS (gastric), GL-261 (glioblastoma) | ~148–188 (depending on DMP12 concentration) | 18.6 ± 4.0 (MDP cubosomes)-3.4 ± 3.7(MP cubosomes) | Non-toxic to CHO cells ($IC_{50}$ > 20 µM for DMP12) | Not explicitly specified | PTX: 43.3% in MO cubosomes; 79.9% in 5 mol% DMP12 cubosomes | Stable cubic phase (QII) retained up to 5 mol% DMP12; stable in serum | Biocompatible (monoolein-based); biodegradable components | Not explicitly detailed; enhanced intracellular delivery via fusion | Not pH/temperature-sensitive; relies on fusion-based delivery | Membrane fusion (enhanced by cationic lipid); avoids endosomal trapping | nduces apoptosis (Annexin V/PI assay); selective to cancer cells; no ROS data | [9] |
| **Dual-responsive PTX prodrug polypeptide micelles** | Spherical | Not specified | 4T1, MDA-MB-231, MCF-7 | ~170 (ESLP/PSH micelles) | Not explicitly stated in the article | ESLP and ELP copolymers showed a favorable safety profile (good biocompatibility). | 22.89% (ESLP/PSH micelles) | 92.54% (ESLP/PSH micelles) | Good stability in PBS with 10% FBS for up to 7 days; Good dilution stability. | Excellent biocompatibility and non-immunogenicity (inherent to polypeptides). | Highest cumulative release (84.8%) at pH 5.0 + 10 mM GSH over 64 hours. | Enhanced release at pH 5.0,Enhanced release with 10 mM GSH.Temperature sensitivity not studied. | Effectively endocytosed by cancer cells (confirmed by CLSM and FCM). Mechanism not specified in detail. | Induced significant apoptosis (55.8% total apoptotic cells for ESLP/PSH).Higher tumor inhibition (82.9%) and lower systemic toxicity vs. Taxol. | [10] |
| **Paclitaxel-Loaded Dual-Functionalized pH-Responsive Hyaluronic Acid Micelle Nanocomposite (dHAD-PTX and dHAT-PTX)** | Spherical | HL7702 (human normal liver cells) | MCF-7 | (dHAD-PTX) 132.2 ± 1.6 (empty); 125.5 ± 1.0 (loaded) , (dHAT-PTX) 173.1 ± 1.3 (empty); | (dHAD-PTX) -25.8 ± 1.0 (empty); -16.6 ± 0.2 (loaded) ,(dHAT-PTX) -25.2 ± 1.3 (empty); | >93% cell viability (up to 300 µg/mL) | 13.56%(dHAD-PTX) , 13.45%(dHAT-PTX) | 81.35%(dHAD-PTX) , 80.72%(dHAT-PTX) | Good (Stable particle size over 7 days in serum, 28 days in PBS at 4°C) | Excellent (Low hemolysis rate <5%; Negligible in vivo toxicity) | pH-dependent; ~30% at pH 7.4, ~82.3%(dHAD-PTX) 80.3% (dHAT-PTX) at pH 5.6 over 72h | pH-sensitive (Charge reversal & size increase at pH ~5.6) | High (~95% uptake in 4h); CD44 receptor-mediated endocytosis | High selective toxicity to cancer cells ($IC_{50}$: 1.943 (dHAD-PTX) and 1.874(dHAT-PTX) µg/mL for MCF-7); | [11] |

| | | | | | | | | | | | | | | | |
|---|---|---|---|---|---|---|---|---|---|---|---|---|---|---|---|
| | | | | 165.3 ± 1.5 (loaded) | -14.1 ± 0.4 (loaded) | | | | | | | | | Apoptosis via cell cycle arrest (G2/M phase) | |
| **Paclitaxel-Loaded Polymeric Mixed Micelles and Glycosylated Polymeric Mixed Micelles** | Spherical | Not specified (In vivo hemolysis used rat red blood cells) | U251 & LN-229 (Human glioblastoma) | 101.9 ± 35.4 (before lyo); 112.6 ± 38.8 (after lyo) and 119.3 ± 41.8 (before lyo); 140.0 ± 70.2 (after lyo) | +0.59 ± 0.18 (before lyo); -0.62 ± 0.06 (after lyo) and E13 -0.64 ± 0.02 (before lyo); -1.35 ± 0.04 (after lyo) | Low hemolysis (<5% at 20 µg/mL PTX); No toxicity from drug-free micelles on glioma cells. | 6.19 ± 0.04%(Polymeric Mixed Micelles) and 6.16 ± 0.06%(Glycosylated Polymeric Mixed Micelles | 98.9% and 98.5% | Stable upon freeze-drying without cryoprotectant; stable size in storage). | Low hemolysis; be biocompatible | Sustained release (~65% at 72h, ~80% at 96h in pH 7.4 PBS) | Not pH/temperature sensitive (Release studied at physiological pH 7.4 and 37°C). | Higher uptake vs. free PTX via P-gp inhibition, EPR effect, and micelle endocytosis.Glu-mixed Micellesshowed higher uptake due to active targeting via GLUT receptors . | Significant LN-229 cell death; lower $IC_{50}$ vs. free PTX; induces apoptosis (PTX mechanism).Glycosylated showed higher PI-positive cell death and lowest $IC_{50}$ in U251; enhanced toxicity in GLUT-high cells; induces apoptosis. | [12] |
| **Peptide-decorated Solid Lipid Nanoparticles (C-peptide-SLN-PTX)** | Spherical | Not specified | 4T1 , MDA-MB-231 (human triple-negative breast cancer) | SLN: 240 nm; C-peptide-SLN: 291 nm; SLN-PTX: 315 nm; C-peptide-SLN-PTX: 362 nm | Blank-SLN & SLN-PTX: –23 mV; C-peptide-SLN-PTX: –10 mV | Not specified (only cancer cell lines tested) | Not explicitly mentioned | ~90% (90 ± 2.4%) | stable over 4 months at –20°C; TGA/DSC confirmed thermal stability) | Biocompatible (SLN alone showed no cytotoxicity); biodegradable (lipids used: stearic acid, Precirol, lecithin) | Sustained release over ~90 hours; pH-dependent (faster release at acidic pH: 4.7–6.5) | pH-sensitive (faster release in acidic tumor microenvironment); temperature sensitivity not studied | Receptor-mediated endocytosis via αvβ3 integrin targeting (confirmed by flow cytometry and MRI) | Induces apoptosis (↑p53, ↓Bcl-2); inhibits proliferation (↓Ki-67); ROS not explicitly measured | [13] |
| **Self-assembled Paclitaxel Prodrug Nanoparticles (Carrier-free)** | Spherical | L929 | 4T1, HepG2, HeLa | PC@HSA NCs: ~3.1 nm; PY@HSA NCs: ~3.3 nm | PC NPs: -15.9 mV; PY NPs: -17.3 mV | Decreased cytotoxicity against L929 cells (partial selectivity) | PC NPs: 68.8%; PY NPs: 52.6% (Drug Loading Content) | Not Applicable (Carrier-free system, no encapsulation) | Good physiological stability (24h in glucose/RPMI 1640); Good storage stability (7 | Biocompatible (uses endogenous HSA, reduced systemic toxicity vs. Taxol); Prodrug linker (disulfide bond) is biodegradable | Sustained, redox-responsive release (DTT/$H_2O_2$); HSA binding boosts release for PC NPs; | Not pH/temperature sensitive; Primary trigger is redox (GSH/$H_2O_2$). | Uptake facilitated by HSA hitchhiking (long circulation, SPARC-mediated targeting) | Induces apoptosis (confirmed by Annexin V/PI staining); Microtubule disruption (tubulin | [14] |

| | | | | | | | | | | | | | | |
|---|---|---|---|---|---|---|---|---|---|---|---|---|---|---|
| | | | | | | | | | days at 4°C) | under redox conditions. | >83% PTX release from PC NPs with HSA pretreatment under DTT in 6h. | | | staining); Selective toxicity towards cancer cells over L929 | |
| **Chitosan-coated selenium nanoparticles loaded with Paclitaxel (Se@Ch–PTX NPs)** | Spherical | Not specified (only human red blood cells used for hemolysis test) | MDA-MB-231 (triple-negative breast cancer) | Se@Ch–PTX: 20–30 | Se NPs: –38.29 mV; Se@Ch–PTX NPs: +56.66 mV | Non-hemolytic up to 400 µg/mL; no significant coagulation effect | Not explicitly stated | Not explicitly stated | Stable up to 300°C (TGA) | Biocompatible (non-hemolytic, no coagulation effect); biodegradable chitosan coating | ~80% release at pH 3.5 in 22 h; follows Korsmeyer–Peppas model | higher release in acidic pH | Not studied | Enhanced antiproliferative effect ($IC_{50}$ = 14.3 µg/mL); ROS generation (DPPH assay); apoptosis suggested via Se NP-induced oxidative stress | [15] |
| **Human serum albumin-bound paclitaxel nanoparticle (Nano-HSA-PTX)** | Spherical (circular or quasi-circular) | End1/E6E7 (human normal cervical epithelial cells) | HeLa, SiHa (cervical carcinoma) | ~120 | -25.3 | Not explicitly tested | DL% = 9.50 ± 0.95% | 50.03 ± 2.93% | Stable in PBS (pH 7.4) and DMEM for 7 days | Biocompatible (HSA-based) | Sustained release over 22 hours | Stable at pH 7.4 and 37°C | Not studied | Induces apoptosis (↑Bax, ↓Bcl-2); Reduces oxidative damage (↑SOD, ↑GSH-Px); Acts via CYP3A4/CYP2C8 inhibition | [16] |
| **EGFR-targeted PLGA nanoparticles loaded with PTX** | Spherical | MCF-10A (human normal mammary epithelial cells) | MDA-MB-231 (triple-negative breast cancer) | 198.4 ± 2.6 | -13.3 ± 0.4 | Not explicitly tested on normal cells | Not explicitly stated | 40.0 ± 0.6% | Good colloidal stability in PBS (pH 7.4) for 9 days | Biocompatible (PLGA-based); biodegradable | Sustained release over 48 h; 72.3 ± 2.5% with ultrasound | Stable at pH 7.4; Ultrasound-responsive (1 MHz, 0.4 W $cm^{-2}$) | Enhanced uptake via EGFR targeting (GE11 peptide) | nduces apoptosis (56.9% with US); inhibits proliferation (↓Ki-67); anti-angiogenic (↓CD31) | [17] |
| **Ang-2-functionalized C6 cell** | Spherical | Not specified (In | C6 (Rat glioma cells) | ~135 | ~ -31.83 (CMLM Se) to | MSe caused hemolysis | (LC) = 18.5 ± 0.7% | Not explicitly stated | Stable formulation (Implied | Good biosafety (Reduced | Sustained release; 74.96 ± | pH-sensitive release | Enhanced uptake via dual | Induces ROS, autophagy | [18] |

| | | | | | | | | | | | | | | | |
|---|---|---|---|---|---|---|---|---|---|---|---|---|---|---|---|
| **membrane-coated mesoporous selenium nanoparticleloaded with PTX** | | vivo safety in mice) | | | higher value post Ang-2 | at 350 µg/mL; ACMLMSe did not | | | by characterization) | hemolysis after coating; No major organ damage in vivo) | 2.34% in 24 h at pH 7.4 | (tested at pH 7.4 & 5.4) | targeting (C6 membrane homology & Ang-2/LRP-1 receptor) | , and apoptosis (↑Caspase-3, Bax; ↓Bcl-2); Synergistic effect with PTX | |
| **PCL-PEG Nanomicelles loaded with Paclitaxel (PTX-PCGM)** | Spherical | Not specified (In vivo safety evaluated in mice) | MDA-MB-231 (human triple-negative breast cancer) | ~235 | ~ -20 | B-PCGM (blank micelles) exerted no toxicity in vitro | 4.2 ± 0.3% (Drug Loading) | 80.9 ± 3.5% (Entrapment Efficiency) | Good stability in PBS for 30 days (size: 234 to 261 nm); Stable in 10% FBS for 24h | Biocompatible (PCL-PEG based); B-PCGM showed no toxicity; No body weight loss or organ damage in vivo | Sustained release; ~41% at 24h, ~52% cumulative at 120h (pH 7.4); ~84% cumulative at 120h (pH 6.0) | faster release at acidic pH 6.0 | Passive targeting via EPR effect; Enhanced cellular internalization compared to free drug | Induces apoptosis (Annexin V/PI, TUNEL assay, ↑Cleaved Caspase-3); Cell cycle arrest at G2/M phase; Enhanced tubulin stabilization; High in vivo tumor inhibition (90.65%) | [19] |
| **Paclitaxel Prodrug Nanoassemblies (PPNAs): PTX-SS-OA NPs & PTX-SS-OAL NPs** | Spherical | L02 (normal human hepatic cells) | 4T1, KB (human oral epidermal carcinoma), A549 (human non-small cell lung cancer) | ~70 | ~ -20 | Significantly reduced cytotoxicity in L02 cells (Higher $IC_{50}$ vs. tumor cells). Excellent tumor selectivity index (SI). | PTX-SS-OA NPs: 51.54%; PTX-SS-OAL NPs: 53.89% (Drug Loading Content) | Not Applicable (Carrier-free self-assembled prodrug system) | Excellent colloidal stability in PBS with 10% FBS for 12h; Stable storage for 30 days at 25°C and 60 days at 4°C; Stable in 0.9% NaCl. | Biocompatible (Hemolysis <5%, suitable for intravenous injection; good in vivo safety profile for PTX-SS-OAL NPs). Biodegradable disulfide bond as redox-responsive module. | Redox dual-sensitive release. In 10 mM $H_2O_2$: PTX-SS-OA NPs > PTX-SS-OAL NPs. In GSH: similar release for both. Sustained release (<10% without stimuli in 12h). | Not pH/temperature sensitive. Primary trigger is redox ($H_2O_2$ and GSH). | Time-dependent uptake in 4T1 cells. Enhanced uptake/disassembly for PTX-SS-OA NPs due to higher redox sensitivity | High tumor selectivity. PTX-SS-OA NPs > PTX-SS-OAL NPs in cancer cell cytotoxicity & apoptosis (41.64% vs 24.54%). Triggered by high ROS ($H_2O_2$) in TME. | [20] |
| **Collagen-binding hybrid** | Spherical | MCF-10A (human | MCF-7, T-47D (human | Hybrid NP: ~380.4 ± | Hybrid NP: - | Higher $IC_{50}$ values in | Not explicitly stated | Hybrid NP with Paclitaxel | Thermo-responsive (pNIPAM | Biocompatible (pNIPAM & lipid | Sustained release over | pH-sensitive (faster release/degra | SILY-hybrid NPs: | Selective toxicity to cancer | [21] |

| | | | | | | | | | | | | | | |
|---|---|---|---|---|---|---|---|---|---|---|---|---|---|---|
| **nanoparticles (NLC core + pNIPAM shell)** | | normal mammary epithelial cells) | breast cancer cells) | 4.4 (Core+Shell); NLC core: ~181.7 ± 4.6 | 15.7 ± 2.0 | MCF-10A (3.0-6.0 fold) vs. tumor cells, suggesting selectivity. | | : 76.6 ± 0.9% (68.3 ± 1.3% after purification) | shell); Stable at physiological temperature; Degrades at acidic pH. | components). pNIPAM shell cross-linked with degradable disulfide bond (BAC) | 120h; Higuchi model. Faster release at acidic pH (pH 3.5) vs. pH 7.4. ~84% release at pH 7.4 over 5 days. | dation at acidic pH). Temperature-sensitive (pNIPAM LCST ~33°C). | Clathrin-mediated endocytosis (colocalization with transferrin). | cells via SILY/collagen targeting. Enhanced non-tumor cell viability (up to 1.59-fold). Induces cell death (apoptosis likely) | |
| **Chitosan-modified selenium nanoparticles loaded with paclitaxel (PTX-chit-SeNPs)** | Spherical | Not specified (Only cancer cell line tested) | HeLa | ~167 (TEM); ~172 (DLS) | 65.2 | Not explicitly tested on a normal cell line. Demonstrated low toxicity in rationale due to pH-sensitive release. | Not explicitly stated | ~80% | Good colloidal stability (Zeta potential +65.2 mV) | Biocompatible (chitosan coating, seed extract); biodegradable components | ~92% cumulative release at pH 5.5; ~20% at pH 7.4 after 72h | pH-sensitive drug release (faster in acidic pH) | Enhanced cellular uptake via endocytosis facilitated by chitosan's positive charge | Induces apoptosis; ROS generation; Bax↑/Bcl-2↓; Cell cycle arrest (Sub-G1: 49.35%) | [22] |
| **Peptide Modified Albumin-Paclitaxel Nanoparticles (PTX@HSA-PP)** | Spherical | HUVEC (used for adhesion test) | 4T1, B16-F10, K562, HL60, H1299 | 158.4 ± 1.42 | -23.9 ± 0.08 | Low cytotoxicity to HUVECs; No significant liver/kidney toxicity in vivo | 14.40 ± 0.08 | 98.17 ± 0.06 | Stable in PBS (pH 7.4) at 4°C for prolonged period | Biocompatible (HSA-based); biodegradable | GSH-responsive sustained release; Faster release with 15 mM GSH | Not pH/temperature sensitive; GSH-responsive | Enhanced uptake via HSA (gp60/SPARC) and E-selectin peptide (IELIQAR) targeting | Strong antitumor effect in 4T1 model; Prevents lung metastasis in B16-F10 model; Induces apoptosis (PTX mechanism) | [23] |
| **PLGA-Lipid Hybrid Nanoparticles (Paclitaxel-PLHNPs)** | Not explicitly specified (likely spherical) | HMEC (Human Mammary Epithelial Cells) | A549 (human lung adenocarcinoma) - attached & floating (anoikis- | 103.0 ± 1.6 | -52.9 ± 2.1 | Not explicitly tested on normal cells; HMECs used for anoikis comparison | Not explicitly stated | Not explicitly stated | Stable at 4°C for 28 days; aggregates at room temperature | Biocompatible (PLGA & lipid components); biodegradable | Not explicitly detailed; sustained release implied | Not pH/temperature sensitive (stability tested at pH 7.4) | Enhanced intracellular drug delivery; Passive targeting via EPR effect | Overcomes paclitaxel tolerance in anoikis-resistant floating cells ($IC_{50}$ reduced 370.4-fold vs. free | [24] |

| | | | | | | | | | | | | | | | |
|---|---|---|---|---|---|---|---|---|---|---|---|---|---|---|---|
| | | | resistant) | | | | | | | | | | | PTX); Induces cytotoxicity (apoptosis likely, based on PTX mechanism) | |
| **Cyclodextrin-modified PLGA nanoparticles)loaded with Paclitaxel** | Spherical | In vivo safety in mice/rats | Targeted for solid tumors (e.g., triple-negative breast cancer, lung cancer) - In vivo model used | 148.57 ± 1.66 | -11.42 ± 0.84 | Low hemolytic activity; Good in vivo safety profile (no significant organ damage implied) | Not explicitly stated | 85.70 ± 2.06 % | Good colloidal stability (PDI = 0.14) | Biocompatible (PLGA-based, CD coating) | Sustained & pH-sensitive release; >90% cumulative release at pH 5.0 & 6.8; Slower release at pH 7.4 (~80% after 720h) | pH-sensitive (faster & more complete release at acidic pH 5.0 & 6.8 vs. 7.4) | Enhanced accumulation in tumors via EPR effect; Prolonged circulation due to CD "cloaking" effect reducing RES uptake | High in vivo antitumor efficacy | [25] |
| **Carboxymethyl Chitosan-Functionalized Dendritic Fibrous Nano-Silica loaded with Paclitaxel** | Spherical with dendritic fibrous structure (core), polymer shell (after CMCS coating) | Not explicitly tested (Hemolysis test used for biocompatibility) | MCF-7 | Not explicitly stated for final CMCS-DFNS@PTX; DFNS core has central radial pores ~2.68 nm; Hydrodynamic size changes with pH | CMCS-DFNS (pH 7.4): -2.55 ± 1.25; (pH 5.0): +1.83 ± 0.79 | Low hemolytic activity | 19.8 ± 1.7 % | 48.6 ± 1.9 % | Good colloidal stability; Particle size stable under different pH conditions | Excellent biocompatibility (low hemolysis, no organ damage in vivo); Biodegradable (CMCS and silica components) | Cumulative release after 72h: 21.6% (pH 7.4), 40.3% (pH 6.5), 58.8% (pH 5.0) | pH-sensitive (faster release at acidic pH 5.0-6.0); No temperature sensitivity studied | Enhanced uptake vs. free drug; Mechanism: Macropinocytosis (for CMCS-DFNS); Energy-dependent | Induces apoptosis (53.5% apoptotic rate in MCF-7 cells); Higher cytotoxicity to cancer cells than free PTX | [26] |
| **Folate-conjugated Nano-lipid Constructs (F-NLCs)** | Spherical | Not specified (Hemolysis test used for biocompatibility) | NCI-H226 (Human lung squamous carcinoma cells) | 231.3 ± 2.3 | +10.27 ± 0.2 | Low hemolytic toxicity (4.36 ± 0.6%); Good in vivo safety profile | 24.2 ± 1.3 % (Drug Loading) | 82.42 ± 1.2 % | Good colloidal stability (PDI = 0.621 ± 0.12) | Biocompatible (reduced hemolysis vs. P-NLCs); Biodegradable (lipid components) | pH-sensitive & sustained release; 94.21% at pH 4.0 after 16h; 88.92% | pH-sensitive (faster & more complete release at acidic pH 4.0 & 6.4) | Enhanced uptake in lung squamous cells via folate receptor-mediated endocytosis | Significant cytotoxicity to cancer cells (GIS0 = 5.84 µM); Induces | [27] |

| | | | | | | | | | | | | | | | |
|---|---|---|---|---|---|---|---|---|---|---|---|---|---|---|---|
| | | | | | | | | | | | at pH 6.4 after 16h; 87.28% at pH 7.4 after 30h | | ; Higher accumulation observed vs. non-targeted NPs | cell death (apoptosis likely, based on PTX mechanism); High in vivo tumor targeting efficacy | |
| **Amphiphilic Peptide $I_2Q_4$ Self-Assembled Rod-like Nanomicelles Loaded with Paclitaxel** | Rod-like | MCF-10A (human normal mammary epithelial cells) | 4T1 (mouse breast cancer cells) | Length: 286.1 ± 23.2; Width: 48.6 ± 7.5 (for PTX-loaded) | -25.5 at pH 7.0 ($I_2Q_4$); Isoelectric point ~5.5 | No significant cytotoxicity ($I_2Q_4$ and HSA showed no significant cytotoxicity on MCF-10A and 4T1 cells) | 0.123 | Not explicitly stated | Stable for 6 days at room temperature (size/morphology/drug loading stable); unstable after 7 days | Biocompatible (Hemolysis <5%; No vascular irritation; No significant organ damage in vivo; $I_2Q_4$ peptide is biodegradable) | Sustained & pH-sensitive release; 91.27 ± 1.94% at pH 6.5 vs 57.18 ± 2.98% at pH 7.4 after 96h | pH-sensitive (faster release at acidic pH 6.5) | Enhanced cellular uptake,Mechanism: Macropinocytosis (inhibited by amiloride) | Induces Apoptosis (52.24 ± 0.87% apoptotic cells for PTX@$I_2Q_4$,Lower $IC_{50}$ (0.48 µg/mL for PTX@$I_2Q_4$ ,High in vivo antitumor efficacy and reduced systemic toxicity | [28] |
| **P-Glycoprotein Antibody-Conjugated Paclitaxel Liposomes** | Near-spherical (lipid bilayer structure) | Not specified | A549 (human lung adenocarcinoma), A549/T (paclitaxel-resistant) | 172.2 ± 0.8 | -3.11 | Not explicitly tested on normal cells | Not explicitly stated | High (determined by HPLC) | Good stability in PBS; more stable than Lipusu in liver homogenate | High biocompatibility (minimal toxicity in vivo, safe carrier) | Sustained release over 48h; Pab-PTX-L > Lipusu > Taxol; follows first-order release model | Not pH/temperature sensitive; relies on active targeting | Enhanced uptake in A549/T cells via Pgp antibody-mediated targeting (Pab binds Pgp receptor) | Induces apoptosis (higher in A549/T cells vs. Lipusu); Stronger inhibitory effect on Pgp-overexpressing cells (A549/T); Significant tumor growth inhibition in vivo | [29] |
| **FFPG-Lip-PTX (Fructooligosaccharides and fructans from** | Spherical (uniform, double-layer membra | Not explicitly tested (in vivo safety in mice) | A549 (human NSCLC), LLC (mouse Lewis | 184.2 ± 2.1 | +31.13 ± 0.15 | No severe systemic toxicity in mice; No significant organ | Not explicitly stated | 80.8% to 91.5% | Stable in PBS with 50% FBS for 72h; Good | High biocompatibility; No organ damage or inflammation | Sustained release; ~73% cumulative release at | Not pH/temperature sensitive; relies on active targeting | Enhanced uptake via Rab21-mediated endocytosis; Activation | Induces apoptosis (33.30% in A549, 18.30% in LLC); | [30] |

| | | | | | | | | | | | | | | |
|---|---|---|---|---|---|---|---|---|---|---|---|---|---|---|
| **Platycodon grandiflorum modified liposomes)** | ne structure) | | lung carcinoma) | | | damage or weight change | | | colloidal stability | in vivo; Safe carrier | 10h in pH 7.4 | | of Golgi-ER transport system; Pre-incubation with FFPG further enhances uptake | Inhibits migration and invasion; High in vivo antitumor efficacy and anti-metastatic activity | |
| **Mesoporous Polydopamine Nano-Bowls (mPDA-PTX-nb)** | Bowl-shaped | HUVEC (human umbilical vein endothelial cells) | A549 (human lung adenocarcinoma) | 200.4 ± 5.2 | -39.2 ± 1.3 | >95% viability at all concentrations (up to 100 µg/mL) | 8.7% (Drug Loading Capacity) | 0.957 | Stable in PBS for 7 days (size and zeta potential unchanged) | Biocompatible (no toxicity to HUVEC); biodegradability not explicitly studied | 85.1% at pH 5.9; 36.5% at pH 7.4 after 48h | pH-sensitive (higher release at acidic pH) | Enhanced cellular uptake via caveolin-mediated endocytosis due to anisotropic bowl shape | Significant anti-proliferative effect; induces apoptosis (implied by cell death); no ROS data | [31] |
| **N-oxide-modified Paclitaxel Prodrug Nanoparticles (DPNO NPs)** | Spherical | Not explicitly tested for cytotoxicity (in vivo safety shown) | HepG2 (human liver cancer), A2780 (human ovarian cancer), 4T1 - in vivo | 141.7 ± 2.4 | -35 ± 1.8 (pH 7.4); ~0 mV (pH 6.5) | Negligible systemic toxicity in vivo; good biosafety profile | Not Applicable (Self-assembled prodrug system) | Not Applicable (Self-assembled prodrug system) | Excellent colloidal stability in 10% FBS, PBS, and physiological fluids for 24h; good storage stability | High biocompatibility (low hemolysis <5%; no organ damage in vivo); biodegradable ester bond | 59.6% PTX release in 4T1 cell lysates after 24h | pH-sensitive (charge reversal and enhanced uptake/release at acidic pH ~6.5) | Enhanced endocytosis via caveolae- and macropinocytosis-mediated pathways; promoted by protonation at acidic pH | Induces apoptosis (confirmed by FCM and microtubule disruption); high cytotoxicity at acidic pH; significant tumor growth inhibition (90% inhibition rate) in vivo | [32] |
| **cRGD-modified TPGS-poly(β-thioester) copolymer nanoparticles (PTX@TPGS-PBTE)** | Spherical | In vivo safety was evaluated in mice | SCC-7 (head and neck squamous cell carcinoma) | 127.0 ± 1.1 (DLS); ~115.4 (TEM) | Not reported | Not explicitly tested (in vitro). Demonstrated low systemic toxicity and good biosafety in vivo. | 11.54% (Drug Loading) | 0.7553 | Good stability in PBS and FBS for 96h at 37°C; ROS-responsive disassembly in $H_2O_2$ | Biocompatible (TPGS is FDA-approved); biodegradability of PBTE implied | 73.33% release in 12h with 10 mM $H_2O_2$; only 4.79% without $H_2O_2$ in 12h | Not pH-sensitive; ROS-sensitive ($H_2O_2$) | Effective uptake within 4h; Enhanced tumor accumulation with cRGD active targeting | Induces apoptosis (higher late apoptosis/dead cells vs Taxol); Self-promoted ROS-responsive release; High in | [33] |

| | | | | | | | | | | | | | | | |
|---|---|---|---|---|---|---|---|---|---|---|---|---|---|---|---|
| | | | | | | | | | | | | | | vivo tumor inhibition (84.9% TIR) | |
| **Iron oxide nanoparticles loaded with paclitaxel** | spherical | HMC3 (Human Microglia Clone 3) | U251 (Glioblastoma cell line) | Core size: ~10; Hydrate diameter: ~36 | -29 ± 7.65 | Lower cytotoxicity on HMC3 cells compared to free PTX | Not directly given; Loading content: 273.5 µg PTX per 1 mg/ml IONP@PTX | Not explicitly mentioned | Good colloidal stability (no aggregation after 5 weeks) | Biocompatible (low toxicity in mice; IONP is FDA-approved) | Quick release within 12 h, sustained release up to 60 h in PBS (pH 7.4) | Not explicitly studied | Passive targeting via EPR effect; lysosomal uptake; autophagy-enhanced ferroptosis | Selective toxicity via autophagy-dependent ferroptosis; increased ROS, lipid peroxidation; decreased GPX4; not apoptosis-dependent | [34] |
| **Bovine Serum Albumin Nanoparticles loaded with Paclitaxel, coated with Polysorbate 80 (BSA-NPs-PTX-Ps 80)** | Spherical | Hep G2 (Human hepatoma cell line) | Not explicitly tested in vitro; in vivo glioma model used. | BSA-NPs-PTX: 58.1; BSA-NPs-PTX-Ps 80: 43.6 | BSA-NPs-PTX: -6.9 ; BSA-NPs-PTX-Ps 80: -2.9 | Lower IC50 for NPs (13.9 µM) vs free PTX (16.6 µM) on Hep G2 cells, indicating enhanced cytotoxicity of the nanoformulations. | BSA-NPs-PTX: 49.2%; BSA-NPs-PTX-Ps 80: 39.0% (for DP 1:1 ratio) | BSA-NPs-PTX: 61.0%; BSA-NPs-PTX-Ps 80: 63.8% (for DP 1:1 ratio) | Good colloidal stability implied by zeta potential and physical stability over time | Biocompatible (BSA is endogenous, non-immunogenic); biodegradable (protein-based) | Sustained release over 24h; BSA-NPs-PTX: ~101.82% released; BSA-NPs-PTX-Ps 80: ~98.94% released. Best fit: Higuchi model (non-Fickian diffusion). | Not explicitly studied. Release studied at pH 7.4 and 37°C. | Passive targeting via EPR effect; active targeting via gp60 receptor (albumin) and Ps 80-mediated BBB transport. | Enhanced cytotoxicity (lower IC50); mechanism (e.g., ROS/Apoptosis) not investigated. | [35] |
| **Hyaluronan oligosaccharides-coated paclitaxel-casein nanoparticles (HA-PT-Cas NPs)** | Spherical | Not specified | Human malignant melanoma cells (A375) | ~235.3 | –17.17 | Not specified | Up to 0.1297 mg/mg casein (varies with PT concentration and HA/Cas ratio) | 0.931 | Stable at 4 °C for 12 days and 37 °C for 3 h; retained 81.4% and 64.7% PT, respectively | Biocompatible and biodegradable (HA and casein are endogenous/biocompatible) | Sustained release due to HA coating; degradation by hyaluronidase in tumor tissues enables | Not explicitly studied; stable at 4 °C and 37 °C | CD44-mediated targeting and uptake; hyaluronidase degradation facilitates drug release in tumor cells | Enhanced antitumor activity (74.6% tumor inhibition in vivo); induces aggregative apoptosis | [36] |

| | | | | | | | | | | | | | | | |
|---|---|---|---|---|---|---|---|---|---|---|---|---|---|---|---|
| | | | | | | | | | | | targeted release | | | in A375 cells | |
| **PEG-PLA/Zein nanoparticles** | Spherical | Not specified | HeLa (human cervical cancer cells) | < 75 (optimized PTX-5k-16k-12 NPs via FNP); size depends on PEG-PLA structure and zein content | ≈ -0.4 | Not explicitly tested on normal cells | Not directly provided as a percentage | 51.17% – 78.14% (depending on PEG-PLA structure and zein content); up to 78.14% for PTX-5k-16k-12 NPs | Stable for 7 days at room temperature; PTX-5k-16k-12 NPs stable in PBS (pH 7.4) for 5 days without significant size change | Biocompatible (PEG-PLA FDA-approved, Zein GRAS); biodegradable (PLA and zein are biodegradable) | Sustained release over 96 h; faster release at pH 5.5 than pH 7.4; release slows with higher zein content | pH-sensitive (faster release at acidic pH 5.5); temperature: release studied at 37°C | Efficient internalization into HeLa cells within 2-4 hours (observed via coumarin-6 fluorescence); mechanism likely endocytosis (inferred from NP properties) | Induces apoptosis and necrosis in tumor tissues (confirmed by TUNEL and H&E staining); high anti-tumor efficacy in vivo; no significant toxicity to major organs | [37] |
| **Paclitaxel-loaded polymeric micelles (PTX-PMCs) and Paclitaxel-loaded PLGA nanoparticles (PTX-PNPs)** | Spherical | NIH3T3 (Mouse embryonic fibroblasts) | 4T1 | 77 ± 13(PTX-PMCs) and 159 ± 9.2 (PTX-PNPs) | -5.0 ± 0.31(PTX-PMCs) and -25.3 ± 3.16 (PTX-PNPs) | Cytotoxic to NIH3T3 fibroblasts in 2D monolayer ($IC_{50}$ = 86 + 1.3 nM)(PMCs) and ($IC_{50}$ = 1438 + 1.35 nM)(PNPs) | 23 ± 3%(PMCs) and 1.4 ± 0.9%(PTX-PNPs) | 81 ± 15%(PMCs) and 45 ± 8%(PNPs) | Good stability (prepared by solvent evaporation, stable dispersion) | Biocompatible. | Sustained release; 60% of loaded PTX released in 48 h(PMCs) and Sustained release; 22% of loaded PTX released in 48 h (PNPs) (inferred from reference to other study) | Not pH/temperature sensitive (standard release in PBS pH 7.4) | Efficient uptake by 4T1 cells; internalization and perinuclear accumulation observed; mechanism likely endocytosis. | Induces cytotoxicity in both 2D and 3D models; higher efficacy than free PTX in 2D; induces cell death (apoptosis likely, based on PTX mechanism) (PMCs) andInduces cytotoxicity in both 2D and 3D models; lower efficacy than PTX-PMCs and free PTX .(PNPs) | [38] |

| | | | | | | | | | | | | | | | |
|---|---|---|---|---|---|---|---|---|---|---|---|---|---|---|---|
| **Aptamer Tethered Bio-Responsive Mesoporous Silica Nanoparticles (DMSNPs-PEG-MUC-1)** | Spherical | NIH-3T3 | OVCAR-3, PA-1 (Ovarian cancer) | 72.07 ± 1.36 (DMSNP-$NH_2$); 106.6 ± 1.49 (Targeted) | 27.5 ± 3.91 (DMSNP-$NH_2$); 19.43 ± 2.20 (Targeted) | >90% cell viability (up to 100 µg/mL) | Not explicitly stated | ~40.26% (Targeted DMSNPs) | Good colloidal stability | Biocompatible and biodegradable (tetrasulfide bonds cleaved by GSH) | 93.66 ± 1.46% at pH 5.5 + 10mM GSH in 72h | GSH-responsive (redox-sensitive); not temperature-sensitive | Enhanced uptake via MUC-1 aptamer-mediated endocytosis; co-localization with endolysosomal pathway | Significant apoptosis induction (89.3% late apoptosis in OVCAR-3); $IC_{50}$ = 25.66 nM (OVCAR-3), 42.93 nM (PA-1) | [39] |
| **Mannose-modified, GSH/ROS dual-responsive paclitaxel prodrug nanoparticles** | spherical | Not explicitly tested for cytotoxicity in this study | MCF-7, HepG2, MDA-MB-231 | 132.90 ± 1.81 | -8.65 ± 0.50 | Not explicitly tested | Drug Loading (DL%): 13.65 ± 2.31 | 95.46 ± 1.57 | Good colloidal stability in PBS with 10% FBS for 24h (stable particle size) | Biocompatible (PEG & PLGA are FDA-approved, Mannose is natural sugar); Biodegradable (PLGA) | GSH and ROS dual-responsive release; Consumes ROS/$H_2O_2$ for PTX release; Faster drug release and higher cytotoxicity in high GSH/ROS tumor microenvironment | Not pH/temperature sensitive; Primary triggers are redox (GSH and ROS) | Enhanced uptake via CD206 receptor (Mannose) targeting; Mechanism: Energy-dependent endocytosis co-mediated by non-clathrin, non-caveolin, lipid raft/caveolin, and cyclooxygenase (COX)/caveolin pathways | High selective toxicity to cancer cells; Induces apoptosis (74.95% apoptosis rate for Man-ProPTX-SS-NPs in MDA-MB-231); Mechanism involves consumption of intracellular ROS for prodrug activation and subsequent apoptosis induction. | [40] |
| **Bacterial Outer Membrane Vesicles-cloaked Sodium Caseinate-modified Zein Nanoparticles** | Spherical | Not explicitly tested for cytotoxicity (In vivo safety in rats) | A549 (human non-small cell lung cancer), HepG2 (human hepatocellular | 175.7 ± 3.6 (after OMV coating) | -17.5 ± 1.3 (after OMV coating) | Not explicitly tested (Blank carriers showed negligible cytotoxicity on A549 and | Not explicitly stated | >93% (for optimal Zein:CAS = 4:5 formulation) | Good colloidal stability; Stable at 4°C for 30 days; CAS modification and OMV coating significant | Biocompatible (Zein and CAS are natural, biodegradable, food-grade materials; OMVs are non-replicating bacterial | Sustained and delayed release; 8.89% in Simulated Gastric Fluid (SGF, pH 1.2) after 2h; | Not pH/temperature sensitive for triggered release; Designed for stability in GI tract; Release relies on enzymatic | Enhanced uptake via OMV coating; Mechanism: Adhesin/protease-mediated interaction with | Significant antitumor activity in vitro (Cell inhibition rates: 67.22% for A549 and 69.26% | [41] |

| | | | | | | | | | | | | | | | |
|---|---|---|---|---|---|---|---|---|---|---|---|---|---|---|---|
| | | | carcinoma) | | | HepG2 cells) | | | ly improved stability and redispersibility | derivatives with reduced toxicity); Biodegradable components | 35.84% in Simulated Intestinal Fluid (SIF, pH 6.8) after 48h; OMV coating provided extra protection and further slowed release. | degradation and OMV-mediated uptake | epithelial cells, entry via dynamin-dependent endocytosis & paracellular transmigration. | for HepG2 at 30 μmol/L); Induces cell death (apoptosis likely, based on PTX mechanism). | |
| **PLGA (poly(lactic-co-glycolic acid)) Nanoparticles coated with polydopamine and conjugated with ATP (NPpD-ATP)** | Spherical | JAWSII (dendritic cells), THP-1 (monocytes), J774A.1 (macrophages), BMDM (bone marrow-derived macrophages) | CT26 (murine colon carcinoma), B16F10 (murine melanoma), 4T1 (murine breast carcinoma) | ~206 nm (z-average by DLS); ~100 nm (by TEM) | ≈ -8 mV (for PTX-loaded NPpD-ATP, considered neutral) | Minimal toxicity to JAWSII dendritic cells, THP-1 monocytes, J774A.1 macrophages, and BMDMs. Immune cells are relatively resistant compared to tumor cells. | PTX: 3.4 wt%; CFZ: 4.4 wt% | Not explicitly stated | Not explicitly tested | PLGA is FDA-approved, biodegradable, and biocompatible. The formulation showed no adverse effects on body weight in mice. | PTX@NPpD-ATP: 69.7% in 24h, 82.5% in 96h (in PBST). | Release studies were conducted at 37°C in PBS. | Very low uptake by both tumor cells (CT26, B16F10) and immune cells (JAWSII). No significant difference in uptake between NP, NPpD, and NPpD-ATP. Suggests the NPs likely function extracellularly. | PTX induces Immunogenic Cell Death (ICD), not directly ROS/Apoptosis. This involves the exposure/release of DAMPs (CRT, HMGB1, ATP). The formulation is more cytotoxic to rapidly proliferating tumor cells than to immune cells. | [42] |
| **PD-1 cell membrane-coated paclitaxel dimer nanoparticle** | Spherical | RAW264.7 (mouse macrophage) | 4T1 | 203.7 | -13.6 | Little cytotoxicity | Not explicitly stated | Not explicitly stated | Not explicitly stated, but shows good colloidal stability | Good biocompatibility (in vitro & in vivo), biodegradability inferred from cell membrane and redox- | Redox-sensitive; 88.67% release in 72h with DTT (reducing agent) vs. negligibl | Redox-sensitive (GSH-responsive, triggered by DTT). No explicit mention of pH or | Efficient cellular uptake observed. Mechanism involves PD-1/PD-L1 binding (16.5% | Enhanced cytotoxicity against 4T1 cancer cells. Induces Immunogenic Cell | [43] |

| | | | | | | | | | | | | | | |
|---|---|---|---|---|---|---|---|---|---|---|---|---|---|---|
| | | | | | | | | | | sensitive linker | e release without DTT | temperature sensitivity. | binding reduction with aPD-L1 blocking). | Death (ICD), indicated by calreticulin (CRT) exposure. | |
| **PTX-loaded $TPGS_{2k}$/Gelatin-grafted Cyclodextrin/Hyaluronic Acid-grafted Cyclodextrin Nanoparticles** | Spherical | Not explicitly tested. (In vivo model used: SD rats) | HeLa | 253.57 ± 2.64 | 0.087 ± 0.005 | Not explicitly stated. | 6.86 ± 0.32% | 61.77 ± 0.47% | Not explicitly stated. Shows good colloidal stability during preparation. | Components (TPGS, Gelatin, CD, HA) are known to be biocompatible and/or biodegradable. | Sustained release; ~46% at 12h, ~86% at 48h. Fits Higuchi model ($R^2=0.9931$). Non-Fickian diffusion mechanism. | No explicit pH or temperature sensitivity tested. Release studied at physiological pH 7.4. | Enhanced uptake in HeLa cells via CD44 receptor targeting (HA-mediated). Intestinal uptake involves caveolin-mediated endocytosis. | Selective targeting demonstrated via CD44 receptor. | [44] |
| **Zein-PEG/HA Nanoparticles** | Spherical | Not specified | SKOV3 (Ovarian cancer) | PTX@zein-PEG: 78.6 ± 1.3<br>PTX@zein-PEG/HA: 143.6 ± 2.1 | PTX@zein-PEG: +17.2 ± 0.3 mV<br>PTX@zein-PEG/HA: -15.3 ± 1.1 mV | Not tested | PTX@zein-PEG: 2.1 ± 0.1%<br>PTX@zein-PEG/HA: 1.7 ± 0.1% | PTX@zein-PEG: 72.5 ± 2.1%<br>PTX@zein-PEG/HA: 69.7 ± 2.0% | Stable in $ddH_2O$ at 4°C for 28 days ($S_f/S_i$ ratio 0.9-1.2, PDI <0.3) | Biocompatible (Hemolysis <3%, Blank NPs >80% cell viability), Biodegradable (Zein, HA, PEG) | Sustained release over 144h. Faster release at pH 4.0 with hyaluronidase (78.9% vs 46.0% without enzyme) | pH-sensitive release (faster in acidic pH 4.0 with enzyme) | Enhanced uptake for HA-modified NPs. Mechanism: CD44 receptor-mediated endocytosis. | Induced apoptosis (↑Caspase-3, ↑PARP). Highest with PTX@zein-PEG/HA NPs. Lower $IC_{50}$ (0.55 µg/mL) vs free PTX (3.37 µg/mL). | [45] |
| **A549 Cancer Cell Membrane-camouflaged PLGA Nanoparticles (AM@PTX-NPs)** | Spherical | Not specified | A549 (Human non-small cell lung cancer), MDA-MB-231 (Human breast cancer, used for heterologous | PTX-NPs: 162.60 ± 1.27 nm<br>AM@PTX-NPs: 169.20 ± 0.78 nm | A549 Cell Membrane: -28.40 ± 2.30 mV<br>AM@PTX-NPs: -29.10 ± 0.67 mV | Not tested | 10.90 ± 0.06 % | 83.89 ± 0.46 % | Stable (PDI < 0.3 indicates homogeneous size, low aggregation) | Biocompatible (PLGA is FDA-approved, good safety profile in vivo). Biodegradable (PLGA polymer) | Sustained release over 50h. Cumulative release at 24h: ~54% for NPs vs ~73% for free PTX. | Not specified (Release study conducted only at pH 7.4 and 37°C). | Enhanced uptake in homologous A549 cells. Mechanism: Homotypic targeting (mediated by membrane proteins like E-cadherin) | Superior in vivo antitumor effect (73% tumor inhibition). Induced cell death (confirmed by H&E, TUNEL staining) and reduced | [46] |

| | | | | | | | | | | | | | | | |
|---|---|---|---|---|---|---|---|---|---|---|---|---|---|---|---|
| | | | targeting test) | | | | | | | | | | and immune evasion (mediated by CD47 "don't eat me" signal). | proliferation (Ki-67 staining). | |
| **Transferrin-decorated Pullulan-Paclitaxel Prodrug Nanoparticles (Redox-sensitive)** | Spherical | BEAS-2B (Human Bronchial Epithelial Cells) | B16-F10 (Murine Melanoma), LLC-luc (Lewis Lung Carcinoma) | PULL–SS–PTX NPs: 133.5 ± 2.0 nm TF–PULL–SS–PTX NPs: 162.6 ± 7.4 nm | PULL–SS–PTX NPs: -12.6 ± 2.3 mV TF–PULL–SS–PTX NPs: -13.3 ± 0.8 mV | High $IC_{50}$ on BEAS-2B cells (~41-42 µg/mL), indicating low cytotoxicity to normal cells. | ~37% (Drug content: PULL–SS–PTX: 37.2%, TF–PULL–SS–PTX: 37.5%) | Not Applicable (This is a prodrug system, drug is chemically conjugated, not encapsulated) | Excellent colloidal stability in PBS + 10% FBS for 72h. Stable at 4°C for 1 week. Low CMC (0.036 mg/mL). | Biocompatible (Low hemolysis, minimal systemic toxicity in vivo). Components (Pullulan, PTX prodrug) are biodegradable. | Sustained release. Redox-triggered: ~75-86% in 24h with 10mM DTT (GSH mimic). Without DTT: ~23-29% in 24h. | Redox-sensitive (GSH-triggered). pH/Temperature sensitivity not a primary feature. | Enhanced uptake for TF-modified NPs via Transferrin Receptor (TFR)-mediated endocytosis. Also non-specific adsorption. | Selective toxicity to cancer cells due to GSH-triggered drug release. Induced apoptosis (implied by efficacy). Demonstrated significantly higher $IC_{50}$ in normal cells vs. cancer cells. ROS not explicitly measured. | [47] |
| **PEG-coated Gold Nanoparticles (GNPs) conjugated with Paclitaxel** | Spherical | Not tested in this study | MCF7 (Breast Cancer Cells) | GNP-PEG-Paclitaxel: ~24 nm (TEM), ~123.6 nm (DLS) | GNP-PEG-Paclitaxel: -8.96 mV | Not tested in this study | Up to 73.73% (Depends on initial Paclitaxel concentration, pH, and incubation time) | Not Applicable (Drug is conjugated, not encapsulated) | Good colloidal stability implied by PEG coating. Limited loading capacity observed. | Biocompatible (PEG coating). Biodegradability of gold core is low, but coating is biocompatible. | Not explicitly measured. Conjugation implies sustained release, but stability decreases after 48h incubation. | pH-sensitive loading. Highest loading efficiency in acidic pH (4.1) | Not explicitly studied in this work. PEG coating generally reduces non-specific uptake. | Selective toxicity not compared to normal cells. Induced ~45% cell death in MCF7 at 690 µM. | [48] |
| **PEGylated mesoporous silica core-shell redox-responsive nanoparticle** | Oval-round | Not specified | MCF-7 | Final PEGylated nanoparticle (MSN- | Final PEGylated nanoparticle (MSN- | Not tested | ~16% (DL%, for the 4:1 PTX:NP ratio) | ~80% (EE%, for the 4:1 PTX:NP ratio) | Not explicitly discussed | Silica is "generally regarded as safe." The silica shell is redox- | Redox-responsive, sustained release. ~20% in | Redox-sensitive (GSH). pH sensitivity not mentioned as | Significantly higher uptake than free drug (confirmed by CLSM | Induces apoptosis (not necrosis). Higher cytotoxicit | [49] |

| | | | | | | | | | | | | | | | |
|---|---|---|---|---|---|---|---|---|---|---|---|---|---|---|---|
| | | | | NH2@PTX@SiSS-PEG): 457 nm (Z-Average, DLS) | NH2@PTX@SiSS-PEG): -10.4 mV | | | | | responsive (biodegradable in high GSH). | 48h at 2µM GSH; significantly higher and faster at 10µM GSH | a primary trigger. | & Flow Cytometry). Mechanism: Likely endocytosis/pinocytosis. | y (lower IC50) and apoptosis rate in MCF-7 cells compared to free PTX. | |
| **Biofilm-encapsulated paclitaxel silk fibroin nanoparticles (OMV-PTX-SF-NPs)** | Regular spherical | Not specified | HCT-116 (human colon cancer), A549 (human non-small cell lung cancer), S180 (mouse ascitic tumor), HepG2 (human hepatocellular carcinoma) | PTX-SF-NPs: 164.8 ± 2.6 nm<br>OMV-PTX-SF-NPs: 199.8 ± 2.8 nm | PTX-SF-NPs: -14.8 ± 1.74 mV<br>OMV-PTX-SF-NPs: -17.8 ± 1.3 mV | Not tested on normal cells. Blank vector (OMV-SF-NPs) was essentially harmless to the tested tumor cells. | 0.0874 | 0.7521 | Spontaneous binding ($\Delta G < 0$). Stable at 4°C for 6 months (PTX-SF-NPs) and 10 days (OMV-PTX-SF-NPs) with no significant change in size/PDI. | Silk fibroin is biocompatible, non-toxic, and FDA-approved. E. coli OMVs improve biocompatibility and targeting. | Sustained release. OMV-PTX-SF-NPs showed no burst release and slower release compared to PTX-SF-NPs, especially in gastric fluid. | Sensitive to gastric acid (pH 1.2). OMVs provide protection, slowing drug release in the stomach. Interaction study conducted at 293K and 303K. | Different uptake mechanisms suggested for PTX-SF-NPs and OMV-PTX-SF-NPs. OMVs can adhere to and be engulfed by intestinal cells. | Induces apoptosis (confirmed by AO-EB staining). Shows passive tumor targeting (EPR effect) with higher drug concentration in tumors vs. normal organs. | [50] |
| **Mucoadhesive nanoparticles (mucoNPs) from AmPAS-PLA block copolymer** | Spherical | Not specified | OE33 (esophageal adenocarcinoma), OE19 (gastric cardia/esophageal gastric junction adenocarcinoma) | Unloaded mucoNPs: 176.3 ± 8.9 nm<br>mucoNPs combo: 187.1 ± 14.2 nm<br>SEM: 170.5 ± 35 nm | +25 mV | Not tested. | PTX weight percent loading: 20% | mucoNPs combo: Approximately 60%<br>mucoNPs PGC-PTX: Nearly 100% (for the polymer)<br>mucoNPs freePTX: Less than 25% | Stable for 1 month (maintained diameter, no aggregation). Low CMC (0.5 µM for 1:2 AmPAS-PLA). | PLA is FDA-approved. PAS degrades into sugars. PGC-PTX degrades into glycerol, $CO_2$, and succinic acid. | Sustained release over 28 days. mucoNPs combo: Approximately 50% released within first 4 days, then slow release. mucoNPs PGC-PTX: Roughly 50% released over 28 days. | Not explicitly tested for sensitivity. Release study conducted at pH 7.4. | Rapid cellular uptake, saturating after 12-24 hours. mucoNPs showed greater uptake in OE33 cells compared to non-mucoadhesive NPs after 8 hours. | Cytotoxic to cancer cells. Specific mechanism (ROS/Apoptosis) not investigated. IC50 values: OE33: 12.8 ng/mL, OE19: 1.68 ng/mL (for mucoNPscombo). | [51] |

| | | | | | | | | | | | | | | | |
|---|---|---|---|---|---|---|---|---|---|---|---|---|---|---|---|
| **Palmitic acid-modified human serum albumin paclitaxel nanoparticles (PTX-PSA NPs)** | Uniform spheres | Not specified | 4T1 | PTX-HSA NPs: 116.5 ± 2.64; PTX-PSA NPs: 109.9 ± 2.51 | PTX-HSA NPs: -20.4 ± 1.27; PTX-PSA NPs: -32.6 ± 1.14 | Not significant cytotoxicity to RAW264.7 macrophages; cell viability >100% at certain concentrations due to nutrient effect of albumin | Not specified | Not specified | Stable at 4°C and 37°C for 6 days; stable in plasma and serum for 24 h | Biocompatible (human serum albumin-based); no significant systemic toxicity in vivo | Macrophages preincubated with PTX-PSA NPs released ~10 times more paclitaxel than PTX-HSA NPs | Not specified | 4T1 cells: clathrin-mediated and lipid raft/caveolae-mediated endocytosis; RAW264.7 cells: mainly scavenger receptor-A mediated, also clathrin and lipid raft/caveolae-mediated | Selective toxicity to 4T1 cells; induces M1 macrophage polarization; no apoptosis in macrophages; inhibits tumor cell proliferation (Ki67 reduction); no ROS data provided | [52] |
| **Paclitaxel prodrug nanoassemblies (Adipate,-DisulfideProdrug Nanofibers,Phenylcapped Prodrug Nanoparticles)(PCCB,PSCB NFs,PSP NPs)** | Nanofibers (PCCB, PSCB), Spherical nanoparticles (PSP), Nanorods (with PTX co-assembly) | L929, NIH 3T3 | HeLa, B16F10, 4T1 | PCCB NFs: Diameter 22.2 ± 10.3 nm, Length up to 1.13 µm; PSCB NFs: Diameter 18.0 ± 4.9 nm, Length up to 1.18 µm; PSP NPs: 287.7 ± 10 nm | PCCB NFs: -27.3 mV; PSCB NFs: -28.1 mV; PSP NPs: -33.8 mV | Lower toxicity to normal cells (NIH 3T3, L929) compared to cancer cells | Not explicitly provided for prodrugs; Co-assembly with PTX: Up to 26.5 wt% drug loading content (DLC) | Not explicitly provided | Stable at 4°C for one month; PSCB and PCCB NFs show superior colloidal stability in PBS | Good biosafety in vivo; No significant organ damage or weight loss; Biodegradable via redox cleavage | Redox-responsive: PSCB NFs release PTX rapidly in DTT (reduction) and $H_2O_2$ (oxidation) conditions; More efficient than PSP NPs and PCCB NFs | Temperature-sensitive morphology change (nanofibers to spheres at >25°C) | Enhanced cellular uptake and drug release in cancer cells due to redox-triggered degradation | Selective toxicity to cancer cells; Induces apoptosis (Annexin V/PI staining); Disrupts microtubule networks; Enhanced in high GSH/$H_2O_2$ tumor microenvironment | [53] |
| **Polycaprolactone/Chitosan (PCL/CS) Nanofibrous Scaffold co-loaded with Selenium Nanoparticles (Se NPs) and Paclitaxel (PTX)** | Spherical (Se NPs), Ribbon-like Nanofibers (Scaffold) | Human Dermal Fibroblast (HDF) | A375 Melanoma Skin Cancer Cells | Se NPs: ~124 nm (DLS), <100 nm (TEM); Scaffold Fiber Diameter: 253 ± 35 nm (PTX-Se NPs PCL/CS) | Se NPs: -10.7 mV | Low cytotoxicity to HDF cells (<15% at 48h for PTX-Se NPs PCL/CS scaffold) | 5 wt% (Total loading for PTX and Se NPs combined) | Not explicitly provided | Scaffold stable at 4°C for storage; Se NPs stable colloid (PDI=0.156, Zeta potential -10.7 mV) | Highly biocompatible (low hemolysis <2%, low cytotoxicity to HDF); PCL and CS are biodegradable | Sustained release over 120h; PTX: 73 ± 5.7%; Se NPs: 93 ± 4.2% | Not explicitly mentioned | Not explicitly mentioned | High selective toxicity to A375 cells (>90% cytotoxicity, >85% apoptosis); Mechanisms include ROS production | [54] |

| | | | | | | | | | | | | | | |
|---|---|---|---|---|---|---|---|---|---|---|---|---|---|---|
| | | | | | | | | | | | | | , mitochondrial dysfunction, and apoptosis induction | |
| **Folic Acid-Modified Polydopamine-Paclitaxel-Loaded Poly(3-hydroxybutyrate-co-3-hydroxyvalerate) Nanoparticles (PTX-PHBV@PDA-FA NPs)** | Spherical | Human hepatocyte cell line (L02) | HepG2 (Hepatocellular Carcinoma) | PTX-PHBV@PDA-FA NPs: 101.4 ± 5.4 nm (Hydrodynamic Diameter) | PTX-PHBV@PDA-FA NPs: -29.3 ± 2.2 mV | Low cytotoxicity to L02 cells (>94% cell viability at 1000 µg/mL of PTX-free carrier) | Not explicitly provided | PTX-PHBV@PDA-FA NPs: 71.35% ± 2.53% | Stable in PBS (pH 7.4) for 72h; stable in 20% FBS and 35 mg/mL HSA for 72h with slight size increase but <200 nm | Highly biocompatible (low hemolysis, low cytotoxicity to L02); PHBV and PDA are biodegradable | pH-dependent sustained release over 120h; Cumulative release: 21.5% (pH 7.4), 64.1% (pH 6.5), 83.2% (pH 5.0) | pH-sensitive (responsive to acidic tumor microenvironment and lysosomes) | Enhanced cellular uptake via folate receptor (FOLR1)-mediated endocytosis; Confirmed by knockdown experiments | Higher cytotoxicity to HepG2 cells (IC50 = 42.34 µg/mL) vs. raw PTX (IC50 = 63.43 µg/mL); Selective due to FA targeting | [55] |
| **Poly(lactide-glycolide) (PLGA) nanoparticles** | Spherical | Not explicitly tested (in vivo safety in rats) | U87EGFRwt (human glioblastoma) | 216 ± 0.8 (DLS); 191.9 ± 10.7 (TEM) | −16 ± 2 | No toxicity observed in animal study; no significant organ damage or weight change | ~98% | Not explicitly stated | Stable at −20 °C (no crystallization) | Biocompatible (PLGA biodegradable); no toxicity in vivo | Sustained release; ~30% cumulative release over 20 days in PBS + 1% Tween 80 | Not sensitive; release studied at pH 7.4 and 37°C | Brain delivery via intranasal (IN) and intravenous (IV) routes; possible BBB penetration; surfactant Solutol HS15 may enhance uptake | Anti-proliferative effect on GBM cells; significant reduction in cell viability at 25 µM compared to free PTX; apoptosis implied (PTX mechanism) | [56] |
| **Hyaluronic acid-coated polylactic acid-paclitaxel prodrug nanoparticles (HA-PLA-PTX NPs)** | Spherical | Not specified | SKOV3 (CD44-positive), A2780 (CD44-negative) | ~40-50 nm | Not specified | Not tested | Not explicitly stated | Not explicitly stated | Not specified | Biocompatible and biodegradable (PLA and HA are biocompatible polymers) | Sustained release; cumulative release of PTX was 19.3 ± 2.9% for HA-PLA-PTX NPs and 17.8 ± 2.2% | Not specified | Enhanced uptake in CD44-positive SKOV3 cells via HA-CD44 receptor-mediated endocytosis | Induced apoptosis and cell cycle arrest (G2/M phase); showed higher cytotoxicity and apoptosis in CD44- | [57] |

| | | | | | | | | | | | | | | |
|---|---|---|---|---|---|---|---|---|---|---|---|---|---|---|
| | | | | | | | | | | | for PLA-PTX NPs over the study period, compared to 79.9 ± 2.7% for Taxol within 24 hours | | | positive SKOV3 cells compared to CD44-negative A2780 cells; no ROS data provided | |
| **DBCO-functionalized Paclitaxel-loaded PLGA-b-PEG Nanoparticles (PTX NPs) carried by Mesenchymal Stem Cells (MSCs)** | Spherical | Human Bone Marrow-derived Mesenchymal Stem Cells (MSCs) | KPC (murine pancreatic cancer), PANC-1 (human pancreatic cancer) | 276 ± 3.9 | -17.6 ± 2.2 | Nano-MSCs (MSC-Az-PTX NP) maintained ≥80% viability without media replacement; no significant toxicity to the carrier MSCs themselves. | Drug Loading 24.5 ± 2.2 % (w/w) | 63.1 ± 3.7 % (w/w) | Not specified | PLGA is FDA-approved, biodegradable, biocompatible. Nano-MSCs maintained MSC phenotype and differentiation ability | Initial burst release of ~17% within 1 hour, followed by sustained release over 14 days, reaching 90% cumulative release. | Not specified | Dual loading strategy: 1) Endocytosis into MSCs. 2) Surface conjugation to MSCs via click chemistry between DBCO on NPs and azide groups on engineered MSCs (MSC-Az). | Demonstrated significant in vitro cytotoxicity ($IC_{50}$: 53.7 nM for KPC, 95.3 nM for PANC-1) and superior in vivo antitumor efficacy. Mechanism: Targeted paclitaxel delivery causing mitotic arrest and cell death. | [58] |
| **Poly(Lactic-co-Glycolic Acid)-block-Polymer(Diethyl sulfide@Cystamine) dual redox-responsive nanoparticles** | Spherical | Not specified in the study | CT26 (mouse colon cancer), LLC (mouse lung cancer) | PLGA: 176.1 ± 3.4 nm; PLGA-b-P: 198.3 ± 1.2 nm; PLGA-b-P-PTX: 262.6 ± 1.1 nm | PLGA: -21.3 ± 1.9 mV; PLGA-b-P: -23.5 ± 2.5 mV; PLGA-b-P-PTX: -24.5 ± 1.5 mV | Not tested | 0.1382 | 0.8296 | Stable in PBS for 14 days; no significant change in size or zeta potential | Biocompatible (hemolysis <5%); biodegradable (PLGA-based) | ustained release in redox environments ($H_2O_2$/GSH); 19% in 24h in blank PBS; faster and more complete release in 40mM DTT or 100μM $H_2O_2$ | Not pH/temperature sensitive; redox-sensitive (ROS/GSH) | High cellular uptake via endocytosis; confirmed by CLSM using NR-loaded NPs; uptake higher for PLGA-b-P-NPs than PLGA-NPs | Selective toxicity due to redox-responsive drug release in high ROS/GSH tumor microenvironment; significantly higher cytotoxicity against CT26 and LLC cells | [59] |

| | | | | | | | | | | | | | | | |
|---|---|---|---|---|---|---|---|---|---|---|---|---|---|---|---|
| | | | | | | | | | | | | | | compared to free PTX | |
| **Hyaluronic Acid-Human Serum Albumin-Indocyanine Green-Paclitaxel Nanoparticles (HSA-ICG-PTX@HA)** | Spherical | 293 (human embryonic kidney cell line) | HeLa , MCF-7 , U14 (murine-derived cervical cancer cell line) | HSA-ICG-PTX: 149.2 nm; HSA-ICG-PTX@HA: 163.7 nm | HSA-ICG-PTX: -8.7 mV; HSA-ICG-PTX@HA: -10.3 mV | Low cytotoxicity on 293 cells; no significant difference in survival rates between HSA-ICG-PTX and HSA-ICG-PTX@HA treatments, indicating good selectivity and safety for normal cells. | Not explicitly stated | HSA-ICG-PTX: ICG 86%, PTX 90%; HSA-ICG-PTX@HA: ICG 96%, PTX 98% | Good stability in aqueous solution at 4°C and 25°C for one week; particle size and PDI showed no obvious difference. | Biocompatible (components HSA, HA, ICG, PTX are FDA-approved); biodegradable (based on natural protein and polysaccharide) | Sustained release over 48h; HSA-ICG-PTX@HA released 0.5% ICG and 0.3% PTX; HSA-ICG-PTX released ~40% ICG and 6% PTX. | Not pH/temperature sensitive; functionality is based on receptor targeting and NIR laser irradiation for photothermal/photodynamic effects. | High and specific uptake in CD44-overexpressing cancer cells (HeLa, MCF-7) via receptor-mediated endocytosis; significantly higher for HSA-ICG-PTX@HA than HSA-ICG-PTX. | Selective toxicity towards CD44+ cancer cells; induces apoptosis and necrosis primarily upon NIR irradiation via combined Chemo/Photothermal/Photodynamic Therapy (generates ROS and heat). HSA-ICG-PTX@HA + NIR induced 67.84% apoptosis in HeLa cells and 50.25% in MCF-7 cells. | [60] |
| **PLGA and PLGA-PEG nanoparticles** | Spherical (some worm-like structures in PEGylated NPs due to coalescence) | MRC-5 (human lung fibroblasts) | HeLa , SKOV-3 | 179–290 nm (depending on PTX loading and polymer type) | PLGA NPs: –13 to –21 mV; PLGA-PEG NPs: –3 to +2 mV | Lower cytotoxicity in MRC-5 compared to cancer cells; IC50 after 72h: 10.35 µg/mL (PLGA), 24.07 µg/mL (PLGA-PEG) | Up to 7.3 wt% (PLGA-PEG), up to 6.4 wt% (PLGA) | 64–95% (depending on initial PTX and polymer type) | Predicted by COSMO-RS; amorphous PTX kinetically stabilized in PLGA; PEGylation improves solubility but reduces | Biocompatible and biodegradable (PLGA and PLGA-PEG) | Slower release from PLGA-PEG NPs compared to PLGA NPs (based on cytotoxicity kinetics) | Not explicitly studied | Not explicitly studied | Higher toxicity in cancer cells (HeLa, SKOV-3) than in normal cells (MRC-5); mechanism not detailed (likely apoptosis via PTX | [61] |

| | | | | | | | | | | | | | | | |
|---|---|---|---|---|---|---|---|---|---|---|---|---|---|---|---|
| | | | | | | | | | kinetic stability | | | | | microtubule stabilization) | |
| **Ascorbic acid-conjugated polycaprolactone polymeric nanoparticles (AA-PTX-PNPs)** | Spherical | Not specified | Not specified | PTX-PNPs: 114.7 ± 2.96 nm; AA-PTX-PNPs: 135.6 ± 6.23 nm | PTX-PNPs: -27.6 ± 1.63 mV; AA-PTX-PNPs: +18.3 ± 3.6 mV | Minimal alteration in nasal mucosa; no necrosis; intact cilia; biocompatible | Drug Loading (DL): 35.3 ± 0.38 %(Polymer:Lipid:Drug = 1:1:1) | 97.3 ± 0.41% | Stable at 4–8°C and 25 ± 2°C, 60% RH for 3 months | Biocompatible (no significant nasal mucosa damage); biodegradable polymer (PCL) used | Biphasic release: initial burst followed by sustained release over 72 h; pH-dependent (96.3% at pH 5.5, 91.3% at pH 6.5, 86.7% at pH 7.4) | pH-sensitive (higher release in acidic pH); temperature stability up to 25°C | Enhanced brain uptake via SVCT2 and GLUT1 transporters; ascorbic acid-mediated targeting | Not explicitly studied; focus on brain targeting and pharmacokinetics | [62] |
| **Paclitaxel-loaded Poly(lactide-co-glycolide) Nanoparticles (PTX-PLGA NPs)** | Not specified | Not specified | Human pharyngeal squamous cell carcinoma (FaDu, ATCC HTB-43) | PTX-PLGA NPs: 71.20 ± 2.23 nm; Blank PLGA NPs: 78.4 ± 3.9 nm | PTX-PLGA NPs: -12.6 ± 0.45 mV; Blank PLGA NPs: -13.8 ± 3.33 mV | Not specified | Not explicitly mentioned | 92.3 ± 5.567 % | Not specified | Biocompatible and biodegradable (PLGA is FDA-approved) | Not explicitly detailed; controlled release properties mentioned | Not specified | Enhanced cellular uptake compared to free drug; mechanism involves endocytosis and improved intracellular accumulation | Induces higher apoptosis than free PTX; causes G1/S phase cell cycle arrest; increases DNA damage marker (γ-H2AX); decreases anti-apoptotic protein Survivin; increases Caspase-3 cleavage; multi-omics reveals disruption of tubulin, metabolic pathways, and induction | [63] |

| | | | | | | | | | | | | | | | |
|---|---|---|---|---|---|---|---|---|---|---|---|---|---|---|---|
| | | | | | | | | | | | | | | of ER stress | |
| **Folate-engineered PEGylated Zein Nanoparticles (Z-PEG-FA)** | Spherical | Not specified | HeLa | Z-PEG (Blank): 87.6 ± 9 nm; Z-PEG (Paclitaxel): 129 ± 24 nm; Z-PEG-FA (Blank): 147 ± 28 nm; Z-PEG-FA (Paclitaxel): 160 ± 11 nm | Z-PEG (Blank): -13.2 ± 1.5 mV; Z-PEG (Paclitaxel): -5.5 ± 3.8 mV; Z-PEG-FA (Blank): -15.4 ± 1.2 mV; Z-PEG-FA (Paclitaxel): -4.5 ± 1.7 mV | Not specified | (DL) For Z-PEG (Paclitaxel): 3.96 ± 0.085 %<br><br>For Z-PEG-FA (Paclitaxel): 4.17 ± 0.01 % | Z-PEG (Paclitaxel): 83.3 ± 0.054 %; Z-PEG-FA (Paclitaxel): 87.6 ± 0.01 % | Stable in serum for up to 72 h; stable in simulated gastric fluid (SGF, pH 1.2) and simulated intestinal fluid (SIF, pH 7.2) | Biocompatible (Zein is FDA-approved as safe for human use); biodegradable | Not explicitly detailed; controlled release properties mentioned | Stable under gastrointestinal pH conditions (SGF pH 1.2 and SIF pH 7.2); stable at 37°C | Enhanced uptake via folate receptor-mediated endocytosis; confirmed in HeLa spheroids and intestinal organoids; clathrin-mediated and non-clathrin pathways | Not explicitly studied; primary focus was on enhanced oral bioavailability and targeted delivery; multi-omics analysis for specific toxicity mechanisms not performed | [64] |
| **Dual sensitization anti-resistant nanoparticles (based on HA-α-TOS polymer and Ce6-$TPGS_{1000}$ conjugate)** | Spherical | Not specified | MCF-7, MCF-7/adr (drug-resistant human breast cancer) | Paclitaxel NPs: 68.1 ± 3.2 nm; Ce6 NPs: 92.4 ± 4.3 nm; Dual NPs: 108.5 ± 5.5 nm | Paclitaxel NPs: -15.9 ± 0.4 mV; Ce6 NPs: -15.2 ± 0.6 mV; Dual NPs: -14.3 ± 0.5 mV | Not specified | Not specified | Paclitaxel: >95% (for paclitaxel NPs and dual NPs); Ce6-$TPGS_{1000}$: ~80% (for Ce6 NPs and dual NPs) | Demonstrated good stability in normal saline and 50% FBS solution over 48 hours | Demonstrated favorable biocompatibility and safety in vitro and in vivo (no body weight loss in mice) | Paclitaxel NPs: 6.0 ± 0.5% released at 48h; Dual NPs: 0.5 ± 0.1% released at 48h (in PBS pH 7.4) | Not specified | Enhanced uptake via endocytosis (observed as bright intracellular spots in confocal microscopy) | Induced apoptosis via multiple pathways (activation of Caspase 3, 8, 9, Bax, Cytochrome c; inhibition of Mcl-1). Synergistic effect of PDT and chemotherapy. Selective toxicity achieved by controlled laser irradiation. | [65] |
| **SPION@Cs-PTX-PEG-FA (Superparamagnetic iron** | Spherical / Nearly Cubic | MEF-1 (Mouse Embryonic | WEHI-164 (BALB/c mouse | SPION: 31.89 ± 6.9 nm; SPION@Cs-PTX: | SPION: -21.8 ± 5.8 mV; SPION@Cs-PTX: | Cytocompatible (More than 90% of MEF-1 | Drug Loading Content: 15.28 ± 0.5% | 84.7 ± 0.19% | Demonstrated good physical stability; high | Demonstrated favorable biocompatibility (cytocompatib | Evaluated in buffers from pH 2.0 to | pH-sensitive drug release (tested across pH 2.0 to 8.0). | Enhanced uptake observed via fluorescenc | Selective toxicity towards cancer cells | [66] |

| | | | | | | | | | | | | | | | |
|---|---|---|---|---|---|---|---|---|---|---|---|---|---|---|---|
| **oxide nanoparticles coated with Chitosan, loaded with Paclitaxel, and functionalized with Polyethylene Glycol and Folic Acid)** | | Fibroblast) | fibrosarcoma) | 63.3 ± 12.55 nm; SPION@Cs-PTX-PEG-FA: 102.6 ± 17.66 nm | -14 ± 6.16 mV; SPION@Cs-PTX-PEG-FA: -47.5 ± 7.36 mV | cells were still alive after 48 h of incubation even at the highest concentration of 30 μg) | | | negative zeta potential (-47.5 mV) prevents aggregation. | le with normal cells, low hemolysis rate). Components (Chitosan, $Fe_3O_4$, PEG) are known for their biocompatibility and biodegradability. | 8.0; showed a pH-dependent release profile. | Temperature sensitivity not specified. | e imaging (FITC-labeled NPs). Mechanism involves receptor-mediated endocytosis facilitated by Folic Acid (FA) targeting FA receptors overexpressed on cancer cells. | (WEHI-164) with low $IC_{50}$ (6.72 μg at 48h), unlike normal cells (MEF-1). Induced apoptosis (approx. 75% apoptotic cells in WEHI-164). Mechanism involves upregulation of pro-apoptotic genes (BAX, BAK) and downregulation of anti-apoptotic genes (Bcl-2, Bcl-xl). ROS involvement is implied as part of the apoptosis mechanism. | |
| **UA-PTX NPs (Ursolic Acid self-assembled nanoparticles co-assembled with Paclitaxel)** | Spherical | Not specified (HCMEC/D3 cerebral microvascular endothelial cells were used for | U87MG (human glioblastoma cells) | UA NPs: 160 nm; UA-PTX NPs: 175 nm | UA NPs: -10.8 mV; UA-PTX NPs: -8.78 mV | Excellent biocompatibility in vivo; no significant weight loss or pathological lesions in organs (heart, liver, | Drug Loading: 25.1% (when feed mass ratio of PTX was 10%) | Not explicitly stated | Exhibited strong stability in PBS with no significant changes in particle size over 7 days. | Demonstrated excellent biocompatibility in vivo. Components (Ursolic Acid) are natural bioactive molecules. | Sustained release: ~52% of PTX released at 12 h, ~83% released at 72 h. | Not specified | Time-dependent internalization into U87MG cells. Crosses BBB via clathrin-mediated endocytosis (inhibited by | Enhanced PTX-induced apoptosis in U87MG cells. Mechanism involves suppression of P-gp protein expression | [67] |

| | | | | | | | | | | | | | | | |
|---|---|---|---|---|---|---|---|---|---|---|---|---|---|---|---|
| | | BBB model, not for cytotoxicity) | | | | kidneys) of mice. | | | | | | | chlorpromazine). | via the ERK1/2 pathway, reducing drug efflux and increasing chemosensitivity. Selective toxicity inferred from enhanced efficacy in tumor models with good biocompatibility. | |
| **Transferrin-tethered fluorescent organic nanoparticles (NDI-OH-Tf)** | Spherical | HEK-293 | HeLa , MCF-7 | 60–80 nm (NDI-OH), ~90 nm (NDI-OH-Tf) | Approximately -15 mV (NDI-OH) | ~70% cell viability after treatment with NDI-OH-Tf-PTX (200 µg/mL PTX) | ~39% (PTX) | ~64% (PTX) | Stable over 7 days in UV-vis and fluorescence studies | Excellent biocompatibility (>80% cell viability up to 150 µM), biodegradability not explicitly tested | ~90% release at pH 7.4 and ~95% at pH 5.5 over 48 hours | pH-sensitive drug release (higher release at acidic pH) | TfR-mediated endocytosis; confirmed by competitive inhibition with free transferrin | ~2.9-fold higher cytotoxicity in TfR+ cancer cells vs. normal cells; induces early to late apoptosis | [68] |
| **Paclitaxel-β-cyclodextrin inclusion complex-capped gold nanoparticles (PTX-β-CD-AuNPs)** | Predominantly spherical | Not specified in the study | MDA-MB-231 (human triple-negative breast cancer) | ~43 (average, by NTA and TEM) | Not specified | Not evaluated | Not explicitly given; highest entrapment efficiency at 1:2 molar ratio (PTX:β-CD) | Highest with 1:2 molar ratio (specific value not provided) | High colloidal stability at pH 7.4; minor variations at pH 5.0 over 72 h | Biocompatible (β-CD is FDA-approved; AuNPs are biocompatible) | Not explicitly detailed; pH-responsive behavior suggested at pH 5.0 | pH-sensitive (stable at pH 7.4, minor changes at pH 5.0) | Enhanced cellular uptake suggested via β-CD and AuNPs; EPR effect mentioned | Significant apoptosis induction (~70% with PTX-β-CD-AuNPs); cytoskeletal disruption; reduced migration and colony formation; no ROS data provided | [69] |
| **Platelet membrane-coated, paclitaxel-** | Spherical | Not explicitly tested (hemoly | MCF-7 (human breast cancer | ~150 (from DLS) | ~ -25 | Hemolysis <5% at 100 µg/mL; | 14.5% (DL for SPION/PTX/PM) | 95.5% (for SPION/PTX/PM) | Good colloidal stability; stable | Hemocompatible; platelet membrane provides | Sustained release; 63% at pH 5.5, | pH-sensitive (higher release at pH 5.5); | Enhanced uptake via platelet membrane | $IC_{50}$ = 5 µg/mL (without AMF), 1 | [70] |

| | | | | | | | | | | | | | | | |
|---|---|---|---|---|---|---|---|---|---|---|---|---|---|---|---|
| **loaded superparamagnetic iron oxide nanoparticles (SPION/PTX/PM)** | | sis assay used RBCs) | cells); 4T1 (mouse breast cancer cells, in vivo) | | | good blood compatibility | | | under storage.magnetic properties retained after coating | immune evasion | 47% at pH 7.4 after 72h; AMF enhanced release (5.7x increase in 60 min) | temperature-sensitive via AMF-induced hyperthermia | (3.1x higher MFI than uncoated SPIONs); mechanism: PM surface proteins mediate tumor targeting | µg/mL (with AMF); induces apoptosis via hyperthermia + PTX; high in vivo tumor inhibition (92.14%) | |
| **Zein protein-based nanoparticles** | Spherical | Not tested | HEY (chemo-sensitive), COV362 (chemo-resistant) | 158 (NanoPTX) | -31 (NanoPTX) | Not applicable (Not tested on normal cells) | 0.0384 | 0.4 | Stable (negative zeta potential prevents aggregation) | Biocompatible and biodegradable (Zein is a natural protein) | Prolonged release over several days; best fit to Higuchi model (diffusion-controlled); slightly faster at pH 5.5 than pH 7.4 | pH-sensitive (increased release in acidic pH) | Efficiently internalized and localized in the cytoplasm | Nanozein reduces intracellular ROS. NanoPTX induces significantly higher apoptosis in HEY cells (55.2% live cells) compared to free PTX (70.25% live cells). Less effective on resistant COV362 cells. | [71] |
| **Layer-by-layer acetate-coated PLGA nanoparticles** | Spherical | Not tested | LNCaP (human prostate adenocarcinoma) | 114.4 ± 7.6 nm (F2, the final formulation) | Not reported | Not tested on normal cells | ~2.7% w/w (27.17 ± 0.36 pg PTX/mg NP for F2) | 86.74 ± 2.22% (F2, the final formulation) | Stable (sodium acetate coating prevents aggregation) | Biocompatible and biodegradable (PLGA is FDA-approved) | Zero-order release; Case II transport mechanism (n=1) | Not explicitly tested for sensitivity | Uptake is hypothesized to be potentiated by ethyl phenylphosphinate (a potential PSMA ligand) for active targeting. | Dose-dependent cytotoxicity. F2 showed strong cytotoxicity (45.08% viability at 10 µg/mL; 30.83% at 1000 µg/mL). Mechanism specifically studied | [72] |

| | | | | | | | | | | | | | | | |
|---|---|---|---|---|---|---|---|---|---|---|---|---|---|---|---|
| | | | | | | | | | | | | | | was cell viability, not ROS/Apoptosis. | |
| **Folate-functionalized mesoporous silica nanoparticles (MNPs)** | Spherical | Human Dermal Fibroblast (HDF) | MCF-7 | 140 ± 6 nm (optimized formulation F6) | −29.2 ± 1.5 mV (optimized formulation F6) | High $IC_{50}$ (>50 µg/mL), indicating low toxicity to normal cells | Drug Loading Capacity 11.3 ± 0.8% (w/w) for F6 | Entrapment Efficiency 89.5 ± 1.7% for F6 | Stable in biological fluids (low aggregation and drug leakage) | Biocompatible (no significant toxicity in vivo), biodegradable silica framework | Sustained release over 48 hours; 88.7% cumulative release for F6 | Not explicitly mentioned | Caveolae-mediated endocytosis (68% uptake for F6); enhanced by folate receptor targeting | Induced apoptosis and necrosis in tumor cells (TUNEL assay); high selective toxicity to cancer cells; no significant ROS data provided | [73] |
| **Paclitaxel-loaded PLGA nanoparticles (Paclitaxel-PLGA-NPs)** | Spherical | MCF-10A | MCF-7 | 85.54 nm ± 0.64 | -27.8 ± 2.76 | Minimal insignificant cytotoxic effects on MCF-10A | Not explicitly stated | 0.59 | Not explicitly stated | PLGA is biodegradable and biocompatible with minimal systemic toxicity (FDA and EMA approved) | Biphasic pattern: ~50% rapid release in first 12 h, then slow release for next 60 h. >80% cumulative release after 72 h. | Not explicitly stated | High uptake in MCF-7 (>98%) via Macropinocytosis (confirmed by inhibition and co-localization assays) | Induces mitotic arrest and apoptosis in MCF-7 cells. High efficacy against MCF-7 (IC50 = 39.41 nM) vs. low toxicity to MCF-10A. | [74] |
| **Magnetic Core-Shell $Fe_3O_4@mSiO_2$-Amine-Folic Acid Nanocomposites for Paclitaxel Delivery** | Spherical | Not Tested | MCF-7 | $Fe_3O_4$: 20.2 ± 3.0 nm; $Fe_3O_4@mSiO_2$-$NH_2$-FA: ~27.81 nm | -14.1 mV | Not Evaluated | 11.38% (Drug Load) | 0.4426 | Improved stability compared to free paclitaxel | Good biocompatibility (73.8% cell viability at 1200 µg/mL after 72h) | Sustained release; Cumulative release: 53.2% (pH 7.4), 76.4% (pH 6.5), 80.1% (pH 5.5) | pH-sensitive (higher release in acidic pH) / Temperature sensitivity: Not Reported | Enhanced uptake via magnetic targeting and folate receptor-mediated endocytosis (confirmed by Prussian blue staining and electrochemistry) | Induces apoptosis and ferroptosis; Mechanism: Increases ROS, upregulates HIF-1α and p53, increases Bax/Bcl-2 ratio, activates caspases, | [75] |

| | | | | | | | | | | | | | | | |
|---|---|---|---|---|---|---|---|---|---|---|---|---|---|---|---|
| | | | | | | | | | | | | | | inhibits GPX4, decreases FTH1 | |
| **Microfluidically-fabricated, paclitaxel-encapsulated liposomal nanoparticles** | Spherical / Circular (confirmed by AFM) | Not Tested | Not Tested | Optimal: ~147-193 nm (Empty); Changes after loading (DMPC increases, DPPC decreases) | Slightly anionic; Empty: ~ -5.5 to -7 mV; Loaded: ~ -10 to -11 mV | Not Evaluated | (DL%): DPPC: 6.8%; DMPC: 6.5% | DPPC: 91%; DMPC: 88% | Good physical stability at 4°C and 25°C; less stable at 37°C. Stability improved after drug loading, especially for DPPC. | Good biocompatibility, biodegradability, and low immunogenicity (inherent properties of liposomes). | Sustained release over 72 hours; Delayed start (~24h), then steady state reached by ~60h. DPPC release % > DMPC release %. | Not explicitly tested for sensitivity. Standard release study conducted at physiological pH 7.4. | Not directly studied in this work. Mechanism inferred: Passive targeting due to small size and neutral/anionic surface for prolonged circulation. | Not evaluated in this study. The research focused on physicochemical characterization, encapsulation, and in vitro release. | [76] |
| **Paclitaxel encapsulated in 1,2-distearoyl-sn-glycero-3-phosphoethanolamine-polyethylene glycol 2000-pyridylboronic acid modified polymeric nanoparticles** | Rod-like with spherical protrusions | AML12 (mouse hepatocytes) | 4T1 | 189.0 ± 3.5 nm | -25.4 ± 0.8 mV | Low cytotoxicity on AML12 cells ($IC_{50}$ = 9.49 mg/mL) | (DLC)48.75% | 0.964 | Stable in physiological media (5% glucose, saline, PBS, FBS) for at least 12 h | Hemolysis rate <5% at 12.8 mg/mL; good blood compatibility; biodegradable via ester hydrolysis | Sustained release: ~13% in 4 h, ~21% in 24 h, ~93.2% in 120 h | Enhanced cellular uptake at pH 6.5 compared to pH 7.4 | Enhanced uptake via BPA-sialic acid binding; transcytosis via ER-Golgi pathway; avoids lysosomal degradation | Higher cytotoxicity against 4T1 cells ($IC_{50}$ = 0.95 µg/mL) compared to non-targeted NPs; no specific ROS/apoptosis data provided | [77] |
| **PTX-loaded 1,2-distearoyl-sn-glycero-3-phosphoethanolamine-polyethylene glycol 2000 nanoparticles (DP NPs)and pyridylboronic acid nanoparticles (DPB NPs)** | Rod-like with spherical protrusions | AML12 (mouse hepatocytes) | 4T1 | DP NPs: 170.4 ± 3.0 nm; DPB NPs: 189.0 ± 3.5 nm | −31.1 ± 0.9 mV; DPB NPs: −25.4 ± 0.8 mV | DPB carrier showed very weak cytotoxicity against AML12 cells (IC50 = 9.49 mg/mL) | DP NPs: 47.52%; DPB NPs: 48.75% | DP NPs: 95.2%; DPB NPs: 96.4% | Stable in physiological media (5% glucose, 0.9% NaCl, PBS, FBS) for at least 12 h | Hemolysis rate <5% at 12.8 mg/mL DPB, suitable for intravenous injection | Sustained release; ~13% burst release in first 4 h, cumulative release ~83.3% (DP NPs) and ~93.2% (DPB NPs) at 120 h | Enhanced cellular uptake of DPB NPs at pH 6.5 vs. pH 7.4 | Enhanced uptake of DPB NPs via BPA-sialic acid binding; transcytosis via ER-Golgi pathway; lysosomal escape | DPB NPs showed higher cytotoxicity against 4T1 cells (IC50 = 0.95 µg/mL) compared to DP NPs (IC50 = 2.88 µg/mL) and PTX injections (IC50 = 2.14 | [77] |

| | | | | | | | | | | | | | | | |
|---|---|---|---|---|---|---|---|---|---|---|---|---|---|---|---|
| | | | | | | | | | | | | | | µg/mL); mechanism involves enhanced tumor targeting and penetration | |
| **PTX prodrug with acrylic acid, assembled with DSPE-PEG2000 into nanoparticles** | Spherical | L929, NIH 3T3 | 4T1, B16-OVA | PA NPs: 142 ± 2.3; PC NPs: 184 ± 7.2 | PA NPs: −26.3 ± 3.7; PC NPs: −33.0 ± 4.1 | Reduced systemic toxicity in vivo compared to Taxol | PA NPs: 20.8 ± 0.9%; PC NPs: 20.6 ± 0.8% | PA NPs: 75.5 ± 4.8%; PC NPs: 72.5 ± 7.8% | Stable in 5% glucose and 0.9% NaCl; stable for 1 week at 4°C in deionized water; stable after lyophilization and redissolution | Biocompatible and biodegradable via cysteine-triggered release | >90% PTX released within 6 h with cysteine | Not explicitly sensitive | Endocytosis via endosome/lysosome pathway; energy- and time-dependent | Induced ROS elevation, GSH depletion, lipid peroxidation (MDA increase), mitochondrial membrane potential loss, apoptosis, and ferroptosis (inhibited by Lip-1). Enhanced cytotoxicity in cancer cells. | [78] |
| **Peptide-based nanoassembly (PTX@CPG) composed of PTX, Ce6, and FFVLKPLGLAGK-(PEG8)3** | Spherical (before MMP-2), nanofibers (after MMP-2) | Not explicitly stated | 4T1 (mouse TNBC), MCF-7/Taxol (human breast cancer, PTX-resistant) | 83.47 ± 4.74 nm (PTX@CPG) | −1.48 mV (PTX@CPG) | Not explicitly quantified; hemolysis rate <5% at 5000 µg/mL PTX equivalent; in vivo safety confirmed | Not explicitly provided | Not explicitly provided | Stable at 25°C and 37°C; stable at different pH; stable in 10% FBS | Biocompatible (in vivo safety via H&E, blood tests); biodegradable via MMP-2 cleavage | 80.50 ± 5.38% PTX release within 4 h with MMP-2 at pH 6.5 | Not explicitly pH/temperature-sensitive; enzyme-responsive (MMP-2) | Enhanced uptake via MMP-2-triggered shape transformation; internalized via endocytosis; lysosomal escape observed | Induces ROS accumulation, lipid peroxidation, GSH depletion, mitochondrial damage, ferroptosis, and apoptosis; inhibits GPX4 and P-gp to overcome resistance | [79] |
| **Self-assembled** | Spherical | NCM460 | HCT116, RKO | 82.1 nm (LPK- | Not provided | Lower cytotoxici | Not provided | Not provided | Stable in PBS, | Biocompatible; in vivo | 79.4% PTX | Not explicitly | Enhanced uptake via | Induces apoptosis | [80] |

| | | | | | | | | | | | | | | |
|---|---|---|---|---|---|---|---|---|---|---|---|---|---|---|
| **peptide-paclitaxel conjugate nanoparticles (LPK-PTX NPs)** | | (human normal intestinal epithelial) | (human colorectal cancer) | PTX NPs), 100 nm (Rev-PTX NPs) | | ty against NCM460 compared to cancer cells; IC50 not explicitly given | | | culture medium, and medium with FBS for 7 days | safety confirmed (reduced systemic toxicity) | release in HCT116 cells at 48 h; 7.9% in PBS, 8.7% in culture medium at 48 h | pH/temperature-sensitive | P-LPK targeting; lysosomal localization; energy-dependent endocytosis | in cancer cells; higher apoptosis rate compared to free PTX; selective toxicity to cancer cells over normal cells | |
| **Paclitaxel-loaded hyaluronic acid-polyethylene glycol-β-cyclodextrin oxidation-responsive prodrug nanoparticles (HPPCD-PTX NPs).** | Spherical | HUVECs (Human Umbilical Vein Endothelial Cells). | A549 (human lung adenocarcinoma) and MCF-7 | 457.3 nm (for the optimal formulation HPPCD-PTX3, by DLS). | -19.1 mV (for HPPCD-PTX3 nanoparticles) | Very low toxicity. Cell viability remained nearly 100% for HUVECs after treatment with HPPCD-PTX3 nanoparticles. | Total solubility was 2 mg/mL PTX from a conjugate solution. Chemical drug loading (DLC) from conjugation: ~17.6% degree of substitution for β-CD. | 90.60% (for the optimal nanoparticle HPPCD-PTX3). | Stable. Nanoparticles showed no significant changes in size or PDI over 5 days at ambient temperature, in 10% FBS for 72 hours, and upon dilution. | Good hemocompatibility (hemolysis rate < 2% at concentrations up to 250 µg/mL). The conjugates are based on biodegradable/biocompatible polymers (HA, β-CD, PEG). | Sustained and oxidation/pH-dependent release. At pH 7.4 or 5.0 without $H_2O_2$: ~55% release by 52 h. At pH 7.4 with 10 mM $H_2O_2$: >80% release by 52 h. At pH 5.0 with 10 mM $H_2O_2$: >92% release by 52 h. | pH-sensitive drug release (enhanced release in acidic pH 5.0 with $H_2O_2$) | Time-dependent internalization. Actively mediated by CD44 receptor (HA-mediated endocytosis), as competitive inhibition with free HA reduced uptake. | Selective toxicity towards cancer cells. Induced apoptosis (total apoptotic rate 83.4% in A549 cells). Caused cell cycle arrest at G2/M phase (increased from 1.56% to 35.00%). The system is oxidation-responsive, designed to release drug in high ROS tumor microenvironment. | [81] |
| **Paclitaxel-loaded silver nanoparticles (AgNPs-PTX)** | Spherical | WI-38 (fibroblast normal cell line) | MCF-7 (breast adenocarcinoma), A549 (lung carcinoma), C6 | AgNPs: 2.32–5.61 nm; AgNPs-PTX: 24.36–58.77 nm | AgNPs: -47.3 mV; AgNPs-PTX: -25.4 mV | AgNPs-PTX showed low toxicity in WI-38 cells; SI values >3 | Not measured | Not measured | AgNPs-PTX exhibited good colloidal stability; PDI increased | AgNPs are biocompatible; no significant cytotoxicity in normal cells | Not explicitly stated | Not explicitly stated | AgNPs-PTX showed enhanced cellular uptake and induced apoptosis; | AgNPs-PTX induced higher apoptosis (annexin V/PI staining) | [82] |

| | | | | | | | | | | | | | | | |
|---|---|---|---|---|---|---|---|---|---|---|---|---|---|---|---|
| | | | (brain glioma) | | | for cancer cells | | | from 0.200 (AgNPs) to 0.535 (AgNPs-PTX) | | | | more effective than PTX alone | and DNA fragmentation; selective toxicity toward cancer cells, especially A549 (SI = 6.53 µg/mL). ROS-mediated apoptosis suggested but not detailed in study. | |
| **Ultra-small $Fe_3O_4$ nanoparticles coated with amphiphilic polymer PLA-PEG and loaded with paclitaxel (Us-Fe NPs/PLA-PEG@PTX)** | Spherical | Not specified in the study | MDA-MB-231 | Hydrodynamic size: ~52.7 nm (DLS); TEM size: ~8 nm after PTX loading | -50.2 | Not tested | 0.0674 | 0.723 | Good colloidal stability over 30 days in water and DMEM medium at 4°C | Biocompatible due to PEG modification; PLA is biodegradable | Sustained release over 72 h: ~33% at pH 7.4, ~37% at pH 5.5 | Not pH-sensitive; temperature sensitivity not tested | Uptake via endocytosis; reduced uptake with PEG modification compared to uncoated Us-Fe NPs | Induces G2/M cell cycle arrest, apoptosis (total ~46.3%), and microtubule stabilization | [83] |
| **Paclitaxel-loaded ZIF-8 metal-organic framework nanoparticles modified with peptide dimers (Di-PEG@PTX@ZIF-8)** | Angular dodecahedra (PTX@ZIF-8); after modification, shape becomes less defined with blunted edges (Di-PEG@PTX@ZIF-8) | Not tested | Lncap (human prostate cancer cells) | PTX@ZIF-8: ~107.4 nm; Di-PEG@PTX@ZIF-8: ~126.1 nm | PTX@ZIF-8: +31.5 mV; Di-PEG@PTX@ZIF-8: -12.3 mV | Not tested | 0.128 | 0.5575 | Good stability in PBS (pH 7.4) at 4°C for 7 days; also stable in deionized water, RPMI-1640 medium, and 5% glucose | Biocompatible and biodegradable; ZIF-8 is nontoxic and shows low cytotoxicity; blank Di-PEG@ZIF-8 showed >90% cell viability | pH-sensitive release: ~60% release at pH 5.5 within 16 h; minimal release at pH 7.4 over 48 h | pH-sensitive (accelerated release in acidic pH 5.5) | Enhanced uptake via receptor-mediated endocytosis due to Di-peptide targeting PSMA on Lncap cells; uptake confirmed by CLSM and flow cytometry | Induces apoptosis (56.33% apoptotic cells with Di-PEG@PTX@ZIF-8); inhibits cell migration and proliferation; ROS data not provided; significant cytotoxicity to Lncap cells with $IC_{50}$ = 0.1052 | [84] |

| | | | | | | | | | | | | | | | |
|---|---|---|---|---|---|---|---|---|---|---|---|---|---|---|---|
| | | | | | | | | | | | | | | µg/mL after 48 h | |
| **Genetically engineered albumin-binding chimeric polypeptide nanoparticle loaded with paclitaxel (ABD-CP-PTX)** | Spherical micelles | Not tested | MDA-MB-231 (human triple-negative breast cancer), PC3 (human prostate cancer), SKOV-3 (human ovarian cancer), CT26 (mouse colon cancer) | Hydrodynamic radius ($R_h$): ~44 nm (ABD-CP-PTX), ~52 nm (CP-PTX); Cryo-TEM core size: ~18.2 nm (ABD-CP-PTX), ~45 nm (CP-PTX) | Not explicitly provided | Not tested | Drug loading: ≈2 PTX molecules per polypeptide chain (≈3.4% wt/wt for ABD-CP-PTX, ≈3.7% for CP-PTX) | Not explicitly provided; purity of conjugates >95% | Excellent stability; lyophilized powder stable at subzero temperatures for ≥1 year without cryoprotectants; reconstituted nanoparticles stable in solution at RT for ≥24 h | Biocompatible; elastin-like polypeptide (ELP) base is non-immunogenic and biocompatible; ABD is structurally robust | pH-sensitive release via hydrazone linker: >75% release at pH 5.3 within 12 h; <25% release at pH 7.4 over 48 h; slower release than nab-paclitaxel | pH-sensitive (accelerated release in acidic pH); temperature sensitivity not explicitly tested, but phase transition temperature ($T_t$) >37°C | Enhanced tumor accumulation via albumin-mediated transport (binding to gp60, SPARC, EPR effect); uptake not directly measured in cells but inferred from pharmacokinetics and tumor accumulation | High cytotoxicity across multiple cancer cell lines; $IC_{50}$ values comparable or superior to free PTX; induces tumor regression and improves survival in murine models | [85] |
| **Boronated chitosan/alginate nanoparticles (BCHIALG NPs)** | Spherical | Not specified | Not explicitly tested in this study; focus was on formulation and mucoadhesion for cervical cancer | Blank: 238–307 nm; Drug-loaded: 266–388 nm (DLS); TEM: 175–197 nm | Ranged from -37.0 to +38.5 mV depending on composition and drug loading | Not evaluated | (LC) ~ 332.3 µg/mg. | 93.9–99.8% | Not explicitly studied; colloidal stability inferred from zeta potential values (> ±30 mV for stable formulations) | chitosan and alginate are biocompatible, biodegradable, and FDA-approved; boronated chitosan safety supported by literature | Sustained release over 6 hours; PTX release ranged from 7.0% to 34.7%; best controlled release with BCHIALG NPs | Not pH/temperature-sensitive; designed for mucoadhesion and sustained release in vaginal pH (~4.5) | Not studied in this work; focus was on mucoadhesion and drug release | Not evaluated in this study | [86] |
| **Poly(N-isopropylacrylamide)-based polymer nanoparticles (NPs) with hydrophobic functional monomers (N-tert-butylacrylamide or N-** | Not specified | Not used | Colon26 NL-17 murine colon carcinoma (C26NL17) | ~80–150 nm at 37°C; up to ~609 nm at 25°C (swollen state) | Not provided. | Not tested. | Average Loading Capacity (37°C)~0.15 nmol/mg NP | ~40% to >70% (reported as PTX capture percentage at 37°C) | NPs swell below LCST (25°C) and shrink above LCST (37°C); stability depends on hydrophobic | Not explicitly tested; but PEG modification suggested for improved stability. | Temperature-dependent: PTX released upon cooling from 37°C to 25°C for NPs with swelling | Temperature-sensitive (LCST ~32°C) | Not studied directly | Not studied; cell viability assay (WST-8) used to measure cytotoxicity of released PTX | [87] |

| | | | | | | | | | | | | | | |
|---|---|---|---|---|---|---|---|---|---|---|---|---|---|---|
| **phenylacrylamide) and optionally acrylic acid as a co-monomer.** | | | | | | | | monomer content | | ratio >1.90. | | | | |
| **Hyaluronic acid (HA)-based conjugates (HPP and HAACP) self-assembled nanoparticles with thioether linkage for redox-sensitive PTX delivery** | Near spherical | HUVECs (human umbilical vein endothelial cells) | A549 (lung cancer), MCF-7 (breast cancer) | ~388.3 nm (HPP-PTX4, by DLS) | −19.0 mV (HPP-PTX4) | Non-toxic to HUVECs (high cell viability in MTT assay) | Not directly reported. Instead, total PTX solubility in nanoparticles is ~1 mg/mL, derived from a 4338.49-fold solubility enhancement compared to free PTX (0.25 µg/mL). | Not explicitly quantified. The system uses a combination of chemical conjugation (thioether bond) and physical entrapment based on binding affinity. | Stable in water for 5 days, in 10% FBS for 72 h, and upon dilution; negative zeta potential prevents aggregation | HA is biocompatible, biodegradable, non-immunogenic; hemocompatible (hemolysis <2%) | Redox/pH dual-sensitive: ~98% release at pH 5.0 + 10 mM $H_2O_2$ in 52 h; sustained release in physiological conditions | pH-sensitive (faster release at pH 5.0); redox-sensitive ($H_2O_2$-triggered) | Time-dependent uptake; HA-mediated active targeting via CD44 receptor (confirmed by competitive inhibition) | Selective toxicity to cancer cells (A549, MCF-7) vs. normal HUVECs; induces apoptosis (Annexin V/PI assay) and G2/M cell cycle arrest | [88] |
| **Polymeric nanoparticles composed of α-tocopheryl polyethylene glycol succinate-block-polycaprolactone (TPGS-b-PCL) loaded with the paclitaxel** | Spherical | HBL100 human normal cell line | MCF-7 | 132 ± 15 nm (hydrodynamic size), ~171.3 nm (NTA) | –30.3 ± 2.4 | Free T-b-P showed >80% viability in HBL100 cells, indicating low cytotoxicity to normal cells | (DL)4.99 ± 0.33% | 97.1 ± 1.0% | Stable at 4°C for 1 month with no significant change in size, PDI, or EE% | Biodegradable (PCL and TPGS are biocompatible and approved for medical use) | 5.3 ± 0.4% released over 1 month at 4°C (sustained release) | Not reported | Nanoparticles effectively internalized by MCF-7 cells; TPGS enhances cellular uptake and P-gp inhibition | Induced apoptosis in MCF-7 cells (AO/EB and DAPI staining confirmed chromatin condensation and nuclear damage). $IC_{50}$ values decreased over time (24h: 543.7 nM, 48h: 130.2 nM, 72h: 66.99 nM). High cytotoxicity in cancer cells, low | [89] |

| | | | | | | | | | | | | | | | |
|---|---|---|---|---|---|---|---|---|---|---|---|---|---|---|---|
| | | | | | | | | | | | | | | in normal cells. | |
| **Chitosan-coated magnetic iron oxide nanoparticles with METAC polymer network (CS-IONPs-METAC) loaded with Paclitaxel** | Spherical | L929 (Fibroblast) cells | MCF-7 | 166.40 ± 4.90 | Not reported | $IC_{50}$ = 213.54 µg/mL in L929 cells; >75% cell viability at 100 µg/mL | 88.28 ± 2.64% (at optimal drug concentration) | 96.70 ± 2.90% | Not explicitly reported | Biocompatible (chitosan, IONPs, METAC are biocompatible/biodegradable); >80% viability in normal cells | 93.50 ± 2.80% release at pH 5.5 in 24 h; pH-dependent release | pH-sensitive (higher release at pH 5.5 vs. 7.4) | Quantitative uptake confirmed via flow cytometry; mechanism not detailed but likely endocytosis + magnetic targeting | Selectivity Index (SI) = 2.12; apoptosis confirmed via Annexin V flow cytometry | [90] |
| **Human Serum Albumin–Polydopamine-coated Paclitaxel Dimer Self-assembled Nanoparticles(HSA–PDA@$PTX_2$-SS NPs)** | Spherical | Not tested | B16F10 (mouse melanoma), A549 (human non-small cell lung cancer) | $PTX_2$-SS NPs: ~100 nm (TEM), 148.5 nm (DLS)<br>PDA@$PTX_2$-SS NPs: 218 nm (DLS)<br>HSA–PDA@$PTX_2$-SS NPs: 261 nm (DLS) | $PTX_2$-SS NPs: −60.4 mV<br>PDA@$PTX_2$-SS NPs: Not explicitly given<br>HSA–PDA@$PTX_2$-SS NPs: −9.8 mV | Not tested | Not specified | Not specified | Not explicitly discussed | Enhanced biocompatibility due to HSA coating; PDA and HSA improve physiological stability | Release triggered by high GSH/$H_2O_2$ and NIR irradiation. Max release: 70.74% with $H_2O_2$ + NIR in 72 h | pH-sensitive (faster release at pH 5.0); temperature rise under NIR enhances release | Efficient uptake observed via fluorescence microscopy; likely endocytosis (ATP-dependent) | ROS-responsive (disulfide bond cleavage); induces apoptosis (TUNEL staining confirmed); enhanced under NIR due to photothermal effect | [91] |
| **Plasma complex component-functionalized manganese-doped mesoporous silica nanoparticles loaded with paclitaxel (PMMSN-PTX)** | Spherical | Not specified | Rat glioma cells (C6) | MMSN: 109.3 ± 3.05 nm<br>PMMSN: 121.7 ± 3.51 nm<br>PMMSN-PTX: 142.7 ± 6.11 nm | MMSN: −31.8 ± 1.73 mV<br>PMMSN: −28.76 ± 0.91 mV<br>PMMSN-PTX: −28.27 ± 0.45 mV | Not tested | 15.2 ± 1.35 % (drug loading) | Not specified | Not explicitly discussed | Improved biocompatibility due to plasma functionalization; manganese doping reduces toxicity and enhances BBB crossing; silica framework is generally biocompatible | pH-sensitive release: at pH 5.0, 84.1 ± 1.62% in 10 h; at pH 7.4, 53.7 ± 1.53% in 24 h | pH-sensitive (accelerated release in acidic tumor microenvironment) | Enhanced uptake via plasma component-mediated targeting (e.g., transferrin, LDL receptors); endocytosis likely; confirmed by fluorescence microscopy and flow cytometry | Induces oxidative stress (↑ROS, ↓SOD/GSH-Px, ↑MDA); promotes apoptosis via mitochondrial pathway (↓Bcl-2, ↑Bax, ↑Caspase-3); repolarizes M2 macrophages to M1 phenotype | [92] |

| | | | | | | | | | | | | | | | |
|---|---|---|---|---|---|---|---|---|---|---|---|---|---|---|---|
| **M1 macrophage membrane-coated PLGA nanoparticles co-loaded with paclitaxel and β-elemene (M1@PLGA/PTX/β-ELE)** | Spherical | Not specified | Hela and CaSki (human cervical cancer cell lines) | PLGA/PTX/β-ELE: ~140 nm; M1@PLGA/PTX/β-ELE: similar size (no significant change) | ~ -30 | Not tested on normal cells; hemocompatibility test showed low hemolysis rate | ~8%(DL) | ~80% | Excellent colloidal stability for 7 days in PBS (pH 7.4) | PLGA is biocompatible and biodegradable; M1 membrane coating enhances targeting and biocompatibility; low hemolysis rate | Sustained release over 96 h for both PLGA/PTX/β-ELE and M1@PLGA/PTX/β-ELE | Not pH/temperature sensitive; release is sustained without specific triggers | Enhanced uptake via M1 membrane coating; mechanism involves macrophocytosis and ATP-dependent endocytosis | Induces apoptosis via PI3K/Akt pathway inhibition; downregulates Bcl-2, upregulates Bax; inhibits P-gp efflux; modulates macrophage polarization (M2 to M1); reduces HIF-1α expression | [93] |
| **Polydopamine-capped bimetallic oxide (CuO-NiO) nanoparticles loaded with paclitaxel and functionalized with folic acid (CuO-NiO@PDA-PTX/FA)** | Irregular (CuO-NiO), Spherical (PDA), Core-shell structure (CuO-NiO@PDA-PTX/FA) | NIH 3T3 mouse fibroblast cells | MCF-7 | CuO-NiO: ~60 nm; PDA: ~97 nm; CuO-NiO@PDA: ~126 nm; CuO-NiO@PDA-PTX/FA: ~187 nm (hydrodynamic diameter) | CuO-NiO: -25 ± 0.92; PDA: -28 ± 1.98; CuO-NiO@PDA: -35 ± 1.46; CuO-NiO@PDA-PTX: -20 ± 1.22; CuO-NiO@PDA-PTX/FA: -31 ± 1.34 | High biocompatibility; >82% viability of NIH 3T3 cells at 250 µg/mL after 48 h | 16.8 ± 0.62% | 82.3 ± 2.34% | Good colloidal stability in PBS pH 7.4 for up to 30 days; size remained 187–202 nm | Biocompatible (low hemolysis <6.2% at 2 mg/mL); PDA is biodegradable | pH-dependent release: 73.1% at pH 5.0, 48% at pH 6.8, 26.3% at pH 7.4 over 120 h | pH-sensitive drug release | FA-mediated active targeting to folate receptors on cancer cells; enhanced cellular uptake via endocytosis | Induces ROS generation, mitochondrial membrane potential loss, and apoptosis in MCF-7 cells; higher toxicity than free PTX; IC50 = 80 µg/mL for CuO-NiO@PDA-PTX/FA vs. 50 µg/mL for free PTX | [94] |
| **Hyaluronic acid-coated glutathione-responsive chitosan-based nano-prodrug with aggregation-** | Spherical | Not explicitly tested; hemolysis assay used for | 4T1 | Hydrodynamic diameter: ~105 nm; TEM size: ~90 | +27.8 ± 2.16 | TPE-CS showed >90% cell viability, indicating high biocompatibility | 0.2932 | Not explicitly mentioned | Excellent colloidal stability at 4°C and 37°C for 48 h; size remained stable | Biocompatible (hemolysis <5% at 500 µg/mL); chitosan and HA are biodegradable | GSH-sensitive: ~80.35% release in 24 h with 10 mM GSH; ~17.55% | release is GSH-dependent (redox-sensitive) | Time-dependent uptake via CD44-mediated endocytosis (HA targeting) | Higher cytotoxicity than free PTX due to enhanced cellular uptake; | [95] |

| | | | | | | | | | | | | | | | |
|---|---|---|---|---|---|---|---|---|---|---|---|---|---|---|---|
| **induced emission (HA/TPE-CS-SS-PTX NPs)** | | blood compatibility | | | | | | | | | without GSH | | and electrostatic interaction; observed by CLSM and flow cytometry | induces apoptosis (H&E staining shows increased tumor cell death in vivo); no explicit ROS data mentioned | |
| **Peptide-drug conjugate (PDC) nanoparticles (NPs) based on PTX-SM-TAR (paclitaxel conjugated to TAR peptide)** | Spherical | EA.hy926 (human endothelial cell line used for toxicity assessment) | 4T1-mCherry-Luc (triple-negative breast cancer cells, murine) , HUVEC (human umbilical vein endothelial cells, used for uptake studies) | ~94.70 ± 1.87 | +14.53 ± 0.31 mV (positive due to TAR peptide) | Linker SM showed low toxicity to EA.hy926 cells , PTX-SM-TAR NPs showed toxicity similar to free PTX at high concentrations, but in vivo targeting reduces systemic exposure | Not applicable (conjugation-based system, not encapsulation) | Not applicable (conjugation-based system, not encapsulation) | Stable self-assembly above CAC ($3.95 \times 10^{-6}$ mol/L) , Good colloidal stability in aqueous solution | TAR peptide is biocompatible and low immunogenic , Ester bond is acid- and esterase-sensitive, degradable in tumor microenvironment | Without esterase: ~35–40% release in 48 h ,<br><br>With esterase: ~52–57% release in 48 h ,<br><br>Faster release at pH 6.8 with esterase (simulated tumor microenvironment) | pH-sensitive (ester bond cleaves faster at lower pH) ,<br><br>Esterase-sensitive | NRP-1 receptor-mediated endocytosis (via A7R moiety) , Enhanced penetration via TAT peptide , Competitive inhibition by free TAR peptide confirms receptor specificity , Also exhibits transcytosis capability across vascular barriers and tumor spheroids | Selective delivery to NRP-1 overexpressing tumor and endothelial cells , Induces microtubule stabilization and mitotic arrest (mechanism of PTX) , Apoptosis confirmed by TUNEL staining in vivo | [96] |
| **Chlorotoxin-functionalized mesoporous silica nanoparticles (MSNs)** | Spherical | Not specified | U87 human glioblastoma multiforme (GBM) cell line | (DLS) : 311 ± 55 nm (PTX@BMPH-MPMSN) , 374 ± 15 nm (CHX-PTX@BMPH-MPMSN) (SEM) : 130.9 ± 23.3 nm | (PTX@BMPH-MPMSN): -33 (CHX-PTX@BMPH-MPMSN) : -40 mV | Not specified | DL (mg PTX/g material) : (PTX@BMPH-MPMSN): 17.2 (CHX-PTX@BMPH-MPMSN) : 79.2 | Not specified | Not specified | Biocompatible (MSNs known to be biocompatible; no degradation data provided) | pH-responsive; Faster & higher release at pH 5.0 vs. pH 7.4; 80% release in 4h (CHX-PTX@BMPH-MPMSN | pH-sensitive (hydrazone linker cleavage at acidic pH ~5.0) | Endocytosed by U87 cells; CHX-functionalized NPs showed lower uptake due to agglomeration; uptake confirmed by confocal | Higher toxicity of CHX-PTX-loaded NPs despite lower uptake; due to PTX release in acidic endosomes | [97] |

| | | | | | | | | | | | | | | | |
|---|---|---|---|---|---|---|---|---|---|---|---|---|---|---|---|
| | | | | (PTX@BMPH-MPMSN), 145.6 ± 23.1 nm (CHX-PTX@BMPH-MPMSN) | | | | | | | at pH 5.0) | | & flow cytometry | | |
| **Human Serum Albumin (HSA)-modified Poly(lactic-co-glycolic acid) Nanoparticles co-loaded with Paclitaxel and Chlorin e6(HSA-modified PLGA NPs)** | Spherical | HEK-293 (Human Embryonic Kidney cells | B16F10 (Murine Melanoma), FaDu (Human Oral Squamous Cell Carcinoma) | 160–180 | -11.05 ± 1.12 mV | No significant cytotoxicity in HEK-293 cells | (DL)PTX: 3.06 ± 0.25%, Ce6: 5.39 ± 1.15% | 70% for both PTX and Ce6 | Stable at 4°C for 30 days; size and drug loading decreased at room temperature | Biocompatible (low hemolysis <10%); PLGA is biodegradable | Sustained release; enhanced at pH 4.6; Ce6: 78% at 48 h (pH 4.6), 56% at 48 h (pH 7.4 with irradiation); PTX: 44% at 48 h (pH 7.4 with irradiation) | pH-sensitive release (higher at acidic pH 4.6); temperature-sensitive storage (stable at 4°C) | Enhanced uptake via HSA-mediated active targeting (SPARC/gp60); higher in cancer cells than free drug | Selective toxicity to cancer cells; induces ROS generation, apoptosis, G2/M cell cycle arrest, DNA fragmentation, mitochondrial depolarization; synergistic effect in combination therapy | [98] |
| **PLGA-based nanoparticles with polydopamine (PD) coating and surface-modified with cRGDyK peptide (RGD).** | Spherical | Not specified | 4T1 , A549 (human lung cancer), HeLa , MCF-7 | PTX NPs: 134.5 ± 0.9 nm<br><br>PTX PD NPs: 136.8 ± 0.4 nm<br><br>PTX PD-RGD NPs: 137.6 ± 2.9 nm | PTX NPs: -15.63 ± 2.34 mV<br><br>PTX PD NPs: -12.11 ± 1.82 mV<br><br>PTX PD-RGD NPs: -8.20 ± 1.24 Mv | Not tested | Not explicitly stated | PTX NPs: 85.06% ± 0.18<br><br>PTX PD NPs: 87.31% ± 0.43<br><br>PTX PD-RGD NPs: 81.72% ± 0.49 | Amorphous state of paclitaxel in NPs confirmed by DSC; system shows good stability. | PLGA is biodegradable; polydopamine coating enhances biocompatibility; blank nanocarriers showed >80% cell viability in cytotoxicity assay. | pH-dependent release; cumulative release >80% at all pH levels; fastest release at pH 5.2 (>90%); sustained release at pH 7.4. | pH-sensitive release due to PD coating; temperature sensitivity not studied. | Enhanced uptake of PD-RGD NPs via integrin αvβ3 receptor targeting; mainly through clathrin-mediated endocytosis (CME). | RGD-modified NPs showed higher cytotoxicity (lower $IC_{50}$) in cancer cells with high integrin expression; apoptosis confirmed via TUNEL assay | [99] |
| **Dendritic mesoporous organosilica nanoparticles** | Spherical | Not tested. | A549 (human lung adenoca | ~105 nm (PTX@DMONs- | –22.5 mV (PTX@DMONs- | Not tested | Not specified | Not specified | Not explicitly stated; structure | DMONs, PDA, and CNC are biocompatible | pH-sensitive release; at pH | pH-sensitive due to PDA coating | Enhanced uptake via PDA-mediated | ROS generation significantly | [100] |

| | | | | | | | | | | | | | | | |
|---|---|---|---|---|---|---|---|---|---|---|---|---|---|---|---|
| **(DMONs) coated with polydopamine (PDA) and cellulose nanocrystals (CNC).** | | | rcinoma). | PDA/CNC) | PDA/CNC) | | | | remains stable under physiological pH | ; CNC is biodegradable | 5.5: ~80.59% release in 85 h; at pH 7.4: ~18.65% release in 85 h. | | cell adhesion; confirmed by ICG-labeled nanoparticles and CLSM imaging. | increased with PTX@DMONs-PDA/CNC; apoptosis rate reached 63.78% (vs. 4.24% control) | |
| **Paclitaxel-loaded PLGA nanoparticles coated with a gold half-shell and functionalized with cyclo(Arg-Gly-Asp-Phe-Lys) peptide (cyRGDfk)** | Spherical | Not tested | HeLa , MDA-MB-231 | ~98 ± 10 nm (SEM); DLS reported ~138–144 nm for PLGA cores | –20.9 to –25.1 mV (PTX-PLGA NPs); +11.1 mV after CS/PVA coating; –16.1 mV after Au-HS-PEG-COOH modification | Not tested | Not explicitly stated | >90% (for 50–90 µg PTX initial loading) | Stable under physiological conditions; glass transition temperature of PLGA ~43–46°C. | PLGA is biodegradable; gold shell biocompatible; chitosan/PVA layer enhances stability. | Sustained release over 10 days; without NIR: ~49% release; with NIR: ~92% release; burst release ~20% in first 24 h | Temperature-sensitive due to gold half-shell photothermal effect under NIR (808 nm) | Enhanced uptake via cyRGDfk targeting integrin receptors αvβ3/αvβ5; confirmed by confocal microscopy with FITC-labeled NPs | Combined chemo-photothermal therapy reduced cell viability to 23% (HeLa) and 31% (MDA-MB-231); $IC_{50}$ values lower for RGD-targeted NPs | [101] |
| **Polymeric liposomes (NSCF-PLip) based on N-succinic anhydride and D-fructose co-conjugated chitosan (NSCF)** | spherical | Caco-2 cells | 4T1 | 30.78% NSCF-PTX-PLip: ~150 nm; Other formulations range: 128–156 nm | 30.78% NSCF-PTX-PLip: −25.4 ± 5.13 mV; PTX-Lip: −38.10 ± 0.65 mV | >90% cell viability in Caco-2 cells after 48 h exposure to blank carriers (5–40 µg/mL) | (DL)2.35% ± 0.05% for 30.78% NSCF-PTX-Plip | Not explicitly given | Not explicitly discussed | Biocompatible (chitosan derivative); biodegradable components (chitosan, phospholipids, cholesterol) | pH-sensitive and sustained release; slower in SGF (15.18%) and SIF (30.18%) compared to PTX-Lip (29.68% in SGF, 34.64% in SIF) | pH-sensitive release (due to NSC) | Enhanced uptake via MCT and GLUT transporters; mediated by clathrin, caveolin, and macropinocytosis pathways; competitive inhibition by monocarboxylic acids and fructose | Higher cytotoxicity to 4T1 cells (IC50 = 1.18 µg/mL for NSCF-PTX-PLip); apoptosis/ROS not explicitly studied; selective tumor inhibition shown (83.28% inhibition rate) | [102] |
| **Prodrug nanoassemblies / Self-** | Spherical | Not specified | HepG2 (liver cancer), | ~200 nm | -13.68 mV | Not tested on normal cell line; | (DL) 3.91% | Not specified (self- | Not explicitly discussed | Biocompatible (hemolysis <5%, LA- | Sustained release; pH- | pH-sensitive release | Enhanced uptake in HepG2 via | Higher cytotoxicity to | [103] |

| | | | | | | | | | | | | | | | |
|---|---|---|---|---|---|---|---|---|---|---|---|---|---|---|---|
| **assembled nanoparticles from LA-PEG-PTX copolymer** | | | H22 (murine hepatocellular carcinoma) | | | Hemolysis test showed good biocompatibility (hemolysis rate <5%) | | assembled prodrug, no encapsulation process) | | PEG showed high cell viability); Biodegradable components (PEG, ester linkage for PTX release) | dependent: 97% release at pH 5.0 (simulated lysosomal), 41% at pH 7.4 (physiological) over 72 h | (faster in acidic pH) | ASGPR receptor-mediated endocytosis (competitive inhibition by free LA) | HepG2 cells compared to free PTX; ROS/Apoptosis not explicitly studied; In vivo tumor inhibition without significant body weight loss indicates selective toxicity | |
| **Paclitaxel-loaded π electron-stabilized polymeric micelles based on mPEG-b-p(HPMAm-Bz) block copolymers** | Spherical | Not explicitly tested in this study. The in vivo toxicity was assessed in mice via body weight monitoring and clinical signs. | Patient-derived triple-negative breast cancer xenograft (PDX) model (Ma14986) in immunodeficient NMRI nu/nu mice. | ~70-80(DLS) | Not Reported | Not explicitly reported for isolated normal cells. The formulation showed good in vivo tolerability in mice (no significant body weight loss or adverse clinical signs). | Drug Feed Amount : 7.5 mg/mL PTX per 30 mg/mL polymer | ~80% for PTX in optimized formulations | The micelles are physically stabilized via π-π stacking and hydrophobic interactions, not covalently crosslinked. They show stability upon formulation and cryopreservation with sucrose, but can aggregate upon freeze-thawing without cryoprotectant. | The mPEG-b-p(HPMAm-Bz) polymer is based on biocompatible HPMA and PEG. Biodegradability is implied but not explicitly detailed here. The formulation showed good in vivo tolerability. | Sustained release over 72 hours in sink conditions (BSA/PBS at 37°C). Profiles were comparable for micelles prepared by bench-scale or microfluidics, and remained unchanged after freeze-thawing with sucrose and after 6 months of frozen storage. | Not investigated as a key parameter in this study. The focus was on stability at cryogenic temperatures (-20°C) | Not investigated in this study. | Increased cleaved caspase-3 in tumors vs. control.Significant tumor inhibition with good systemic tolerability (favorable therapeutic window). | [104] |
| **Peptide-based, folate-** | Spherical | L929 mouse | HeLa | Micelles (PEU2- | Micelles (PEU2- | Both showed | Loading Content : | Micelles (PTX@P | Confirmed by low | Hemocompatible (low RBC | pH-sensitive, | pH-sensitive (accelerated | High internalizat | Targeted carriers | [105] |

| | | | | | | | | | | | | | | | |
|---|---|---|---|---|---|---|---|---|---|---|---|---|---|---|---|
| **targeted, PEGylated polyurethane (PU) nanocarriers. Two main types: 1. PEU2-PEG-FAend micelles and 2. PEU2@PEG-FA core-shell nanoparticles** | | fibroblast cell line | | PEG-FAend): ~251 nm. Core-shell NPs (PEU2@PEG-FA): ~153 nm. | PEG-FAend): ~ -13.4 mV. Core-shell NPs (PEU2@PEG-FA): ~ -21.4 mV. | no toxicity to L929 fibroblasts. Cells maintained spindle-shaped morphology and continued proliferation after 48h of contact with the polymers | PTX@PEU2-PEG-FAend micelles : 34%; PTX@PEU2@PEG-FA core-shell NPs: 44%. | EU2-PEG-FAend): 79%. Core-shell NPs (PTX@PEU2@PEG-FA): 86%. | CMC (0.024 mg/mL) for micelles, indicating stability. Core-shell NPs formed via coating process | hemolysis) and cytocompatible with L929 cells. Polymers are biodegradable, showing tunable hydrolytic degradation in PBS over 30 days based on block architecture. | sustained release. At pH 7.4: slow (~40% micelles, ~18% core-shell NPs in 72h). At pH 5.5: accelerated and near-complete (~99% micelles, ~73% core-shell NPs in 72h). | swelling and release at pH 5.5). | ion in HeLa cells via folate receptor-mediated endocytosis (targeted: 99.6-100%; non-targeted: 73.5-87.6%). | (IC50: micelles 49.5, core-shell NPs 32.5 µg/mL) showed superior cytotoxicity vs. free PTX (69.5 µg/mL) due to targeted delivery. | |
| **Paclitaxel-loaded Polymeric Nanocapsules (Pluronic F127-based)** | Spherical | Not specified | SKOV-3 | ~18 ± 1 nm (DLS) Dry state: ~23 ± 4 nm (FESEM) | Not reported | Not tested | 1.8 ± 0.6 % | 83.8 ± 4.7 % | Colloidally stable for at least 4 months (no signs of aggregation or precipitation) | Bare polymeric nanocapsules showed no significant cytotoxicity to SKOV-3 cells | Sustained release: ~38% released in first 5 hours (burst phase), reaching ~47% cumulative release after 48 hours (in PBS pH 7.4 at 37°C). Free PTX released 100% within 4 hours. | Not specified (studied at physiological pH 7.4 and 37°C) | Enhanced tumor accumulation via EPR effect. Induces apoptosis through caspase activation | Markedly increased caspase-3, -8, and -9 expression; downregulated MYC and PRKCI genes; upregulated MECOM gene; nuclear fragmentation and cell shrinkage confirmed apoptosis. | [106] |
| **Paclitaxel-loaded Thermosensitive Hydrogel (Poloxamer 407/P188 & Xanthan Gum-based) containing Paclitaxel** | Spherical (for PTXNp nanoparticles) | Not specified | MCF-7 | PTXNp nanoparticles: 209.43 ± 1.87 nm | Not specified | Not tested | Not specified for hydrogel; PTXNp had high drug entrapment (76% w/w) | Not specified for hydrogel; PTXNp entrapment: 76% w/w | Stable sol-gel transition; gel maintained integrity under physiological conditions | No significant cytotoxicity from blank hydrogel (TGel); biodegradable in tumor-like acidic conditions | Sustained release up to 21 days; ~83% cumulative release from PTXNp- | Thermoresponsive: Gelation at 37°C within 57 sec; pH-sensitive degradation (faster at pH 6.5 with | Enhanced local retention via intratumoral injection; hydrogel acts as a depot; nanoparticl | Significant antitumor activity with lowest relative tumor volume (1.50) and | [107] |

| | | | | | | | | | | | | | | | |
|---|---|---|---|---|---|---|---|---|---|---|---|---|---|---|---|
| **Nanoparticles** | | | | | | | | | | (pH 6.5 with HAase) | TGel at pH 7.4; faster release in acidic tumor microenvironment (pH 6.5 with HAase) | hyaluronidase) | es facilitate penetration and sustained release | proliferation rate (27.71%),reduced systemic toxicity compared to Taxol®; high residual PTX in tumor (67% at 48h) | |
| **Paclitaxel-loaded MF59 Nano-emulsion (Oil-in-water nanoemulsion)** | Spherical | Human Dermal Fibroblasts (HDF) | MCF-7 | 119.7 ± 37.30 nm | -2.3 mV | IC50 of PTX-MF59 against HDF: 30.17 µg/mL; IC50 of empty MF59: 44.65 µg/mL | (DL): 4.4 % | 0.88 | Physically stable (low PDI of 0.12; zeta potential -2.3 mV) | Biocompatible (components: squalene, Tween 80, Span 85 are endogenous/natural); proven safety as vaccine adjuvant | Initial burst release of 42% in 2 days, followed by sustained release up to 26 days; >80% cumulative release by day 26 | Not specified (characterized at 23°C) | Not explicitly detailed | PTX-MF59 showed greater cytotoxicity in MCF-7 (IC50 20.15 µg/mL) than in HDF (IC50 30.17 µg/mL), indicating selective toxicity towards cancer cells. Free PTX was more potent but less selective. Apoptosis via G2/M arrest (inherent PTX mechanism). | [108] |
| **Folate-decorated alginate-polydopamine modified paclitaxel/Zn-doped CuO** | Spherical | NIH 3T3 (mouse embryonic fibroblast) | MCF-7 | 196 ± 5.01 nm (final nanocomplex) | −31.4 ± 1.54mV | >85% cell viability at 24h and 48h (biocompatible) | DL:18.54 ± 2.31 % | 75.2 ± 1.54 % | Colloidally stable in PBS, DMEM, FBS for 7 days (size | Biocompatible (alginate, polydopamine, FA); biodegradable components | pH-dependent sustained release; 72% at pH 5.0, | pH-sensitive (higher release in acidic pH 5.0–6.0) | Receptor-mediated endocytosis via folate receptor; enhanced | Induces ROS generation, mitochondrial membrane | [109] |

| | | | | | | | | | | | | | | | |
|---|---|---|---|---|---|---|---|---|---|---|---|---|---|---|---|
| **nanocomplex (Zn-CuO@PTX/AlgPDA-FA)** | | | | | | | | | 191–204 nm) | (alginate, PDA) | 51.6% at pH 6.0, 23% at pH 7.4 over 72h | | uptake in MCF-7 | potential loss, apoptosis in MCF-7; selective to cancer cells | |
| **Paclitaxel-curcumin (PTX-CUR) nanocomposite core stabilized with PVP (N-polyvinyl pyrrolidone)** | Spherical | BEAS-2B (human normal bronchial epithelial cells) | A549 (human alveolar epithelial adenocarcinoma cells) | ~150 nm (z-average particle size: 144.4 ± 2.6 nm) | 0.28 ± 0.14 mV | $IC_{50}$ of PTX-NADP on BEAS-2B: 14.10 ± 4.34 ng/mL PTX (no significant difference vs. free PTX) | PTX: 9.34 ± 0.30%; CUR: 7.20 ± 0.41% | PTX: 99.83 ± 0.04%; CUR: >99.99% | Colloidal stability up to 4 days at room temperature; solid powder stable for 1 year at 25°C/30% RH | PVP and CUR are biocompatible; methylcellulose used as protectant is biodegradable/generally safe | Not explicitly studied in this work; focus on redispersion into nanoparticles in lung lining fluid | No pH/temperature sensitivity reported; formulation stable under ambient storage | Enhanced uptake via receptor-mediated endocytosis (clathrin-mediated, size ~150 nm); 2-fold higher PTX/CUR uptake vs. free drug | Selective toxicity toward cancer cells: $IC_{50}$ in A549 (9.60 ± 0.20 ng/mL) lower than in BEAS-2B (14.10 ± 4.34 ng/mL); mechanism likely due to higher metabolic activity and endocytic uptake in cancer cells | [110] |
| **Folate-decorated alginate-polydopamine capped zinc-doped copper oxide nanoparticles loaded with paclitaxel (Zn-CuO@PTX/AlgPDA-FA)** | Spherical | NIH 3T3 | MCF-7 | 196 ± 5.01 nm | −31.4 ± 1.54 mV | >85% cell viability at 48 h for Zn-CuO/AlgPDA and Zn-CuO/AlgPDA-FA (blank nanoparticles) – highly biocompatible | DL : 18.54 ± 2.31 % | 75.2 ± 1.54 % | Colloidally stable in PBS, DMEM, and FBS for 7 days (size change from 191 to 204 nm) | Alginate and polydopamine are biocompatible and biodegradable; Zn-CuO coated with AlgPDA shows reduced toxicity | pH-sensitive sustained release: at pH 5.0 ≈72% after 72 h; at pH 6.0 ≈51.6%; at pH 7.4 ≈23% | pH-sensitive (accelerated release in acidic pH 5.0-6.0) | Enhanced internalization via folate-receptor-mediated endocytosis (FA targeting) | Selective toxicity to MCF-7 cells via ROS generation (confirmed by DCFH-DA assay), mitochondrial membrane potential loss (Rhodamine 123), nuclear condensation (DAPI), | [109] |

| | | | | | | | | | | | | | | | |
|---|---|---|---|---|---|---|---|---|---|---|---|---|---|---|---|
| | | | | | | | | | | | | | | and apoptosis (AO/EB staining). $IC_{50}$ for Zn-CuO@PTX/AlgPDA-FA = 150 ± 2.58 µg/mL at 48 h. | |
| **Polyphenol-modified CuO nanorods capped by kappa-carrageenan, functionalized with folic acid, loaded with Paclitaxel (Ga@CuO-PTX@K-carr/FA)** | Rod-shaped (CuO NPs), spherical after coating (Ga@CuO-PTX@K-carr/FA) | NIH 3T3 | MCF-7 | 188 ± 5.02 nm | –26.1 ± 1.23 mV | >90% cell viability at 80 µg/mL after 48h (low toxicity to NIH 3T3) | DL : 13.2 ± 0.22% (PTX) | 84.58 ± 1.85% (PTX) | High physiological stability in PBS pH 7.4; PTX protected from degradation for 48h | Biocompatible (hemolysis <5% at 400 µg/mL); uses biodegradable K-carr polysaccharide | pH-sensitive release of Paclitaxel: ~79% at pH 5.0, ~57% at pH 6.5, ~17% at pH 7.4 over 72h | pH-sensitive (higher release in acidic pH) | Receptor-mediated endocytosis via folate receptor targeting (for Paclitaxel delivery) | Induces ROS production, reduces mitochondrial membrane potential, causes apoptosis (40.25% apoptotic cells). Selective toxicity to MCF-7 via folate targeting (Paclitaxel + ROS-mediated). | [111] |
| **Amphiphilic conjugate nanoparticles based on hyaluronic acid (HA) and cyclodextrins (CDs), loaded with paclitaxel (PTX)** | Near spherical | HUVECs | HeLa , A549 | ~395.2 nm (by DLS). TEM diameter: ~200 nm | -15.2 mV (in water) | HP blank nanoparticles showed high viability (~90%) in HUVECs and A549 cells even at 1 mg/mL. Hemolysis rate < 2% up to 250 µg/mL | Solubility Enhancement: Up to 193.56-fold (48.39 µg/mL) for HP-PTX2 vs. free PTX (0.25 µg/mL) | 80.65% (HP-PTX2) | Stable in pH 7.4 PBS for 5 days (size & PDI stable). Stable upon dilution (up to 50-fold). Some aggregation in 10% FBS over time. | Biocompatible: Low hemolysis, high cell viability. Biodegradable components: HA (enzymatically degradable), cyclodextrins (natural oligosaccharides). | pH-dependent sustained release: pH 5.0: ~40% release in 2 h, ~90% in 52 h. pH 7.4: ~28% in 2 h, ~70% in 52 h. | faster release in acidic (tumor) pH | Time-dependent uptake: Increased over 1–4 h. Mechanism: CD44 receptor-mediated endocytosis (uptake reduced by HA pre-treatment). Localized mainly in cytoplasm | HP-PTX2 showed similar cytotoxicity to free PTX in A549 cancer cells, but significantly lower toxicity in HUVECs normal cells. Apoptosis rate: HP-PTX2 ~70.7% vs. free PTX ~80.1%. | [112] |

| | | | | | | | | | | | | | | |
|---|---|---|---|---|---|---|---|---|---|---|---|---|---|---|
| | | | | | | | | | | | | | Cell cycle arrest: G2/M phase increased from 1.56% to 26.31%. | |
| **Superparamagnetic iron oxide nanoparticles coated with conjugated linoleic acid and functionalized with CTT peptide (CLA-coated PTX-SPIONs@CTT)** | Quasi-spherical | HMEC-1 | A549 | 99.4 ± 2.0 nm | -31.8 ± 0.5 mV | Not tested | ~98.5% (PTX adsorption efficiency) | Not explicitly stated | Colloidally stable in aqueous media | Not explicitly tested | pH-dependent sustained release; 99.2% at pH 6.8 over 16 h; 19.9% at pH 7.4 over 24 h | pH-sensitive (preferential release at acidic pH 6.8 vs. physiological pH 7.4) | High uptake by A549 cells via MMP-2 targeting; internalization near nuclei; mediated by CTT peptide affinity to MMP-2 | Significant antiproliferative effect on A549 cells (IC50 = 0.58 µg/mL); induces neoplastic cell degeneration and reduced mitosis; antiangiogenic via MMP-2 inhibition | [113] |
| **gold nanoparticles–dextran nanoparticles loaded with hypoxia-activated paclitaxel dimeric prodrug and chlorin e6 photosensitizer (Ce6/$PTX_2$-NP/G@NHs )** | Spherical | Not specified | A549, PC-9, NCI-H1650, NCI-H460 (non-small cell lung cancer cells) | 103 ± 6 nm | –8.5 mV | Not tested | Ce6: 15.05%<br><br>PTX: 23.94% | Not specified | Not specified | Excellent biocompatibility; dextran-based system is biodegradable | Ce6 release increased with $H_2O_2$ concentration and time (ROS-responsive)<br><br>PTX release under hypoxic conditions (via $Na_2S_2O_4$ reduction) | Not specified | Internalized via endocytosis, accumulates in lysosomes; uptake is time-dependent and enhanced by nanoparticle formulation | Induces ROS production under 685 nm laser irradiation, Promotes apoptosis via inhibition of PI3K/AKT pathway, Enhances radiosensitivity in NSCLC cells and in vivo, Shows high toxicity to cancer cells under | [114] |

| | | | | | | | | | | | | | | | |
|---|---|---|---|---|---|---|---|---|---|---|---|---|---|---|---|
| | | | | | | | | | | | | | | laser irradiation, minimal dark toxicity | |
| **ZnO–Graphene Oxide (Z-G) nanocomposite loaded with Paclitaxel** | Quasi-spherical ZnO nanoparticles on wrinkled graphene oxide flakes | MCF-10A | MDA-MB-231 | ~396 nm (DLS); ZnO NPs size range 5–20 nm (TEM) | Not reported | Negligible at low and intermediate concentrations (viability >97%); reduced to 59% at highest concentration (50 µg/mL) | Fixed Ptx-to-carrier ratio of 0.44% w/w used for loading | Not specified | Higher thermal stability than GO alone, proportional to ZnO content (TGA) | Biocompatible; ZnO is biodegradable under acidic conditions; GO is biocompatible with functionalization | Sustained release; max release ~50% at 48 h in pH 5.5 buffer; follows reversible first-order kinetics | pH-sensitive release (enhanced in acidic/tumor microenvironment) | Uptake facilitated by protein corona formation in serum; mechanism not detailed but likely endocytosis | Enhanced toxicity in cancer cells vs. normal cells; induces cytotoxicity and cell detachment; role of ROS not explicitly stated but implied via ZnO ion release in acidic pH | [115] |
| **Paclitaxel-loaded cubosomes stabilized with pH- and $H_2O_2$-responsive amphiphilic block copolymers (ABC1: $PEG_{114}$-b-$PTBA_9$; ABC2: $PEG_{114}$-b-$PDMAEMA_{17}$-b-$PTBA_9$)** | Cubosomes (inverse bicontinuous cubic nanostructure) | L929 | AGS (human gastric adenocarcinoma cell line) | ~250 nm | F127-NP: ~ −6 mV at pH 5.5, 7.4, and 50 mM $H_2O_2$ ABC1-NP: ~ −6 mV at pH 5.5 and 7.4; slightly lower in 50 mM $H_2O_2$ ABC2-NP: +1.5 mV at pH 7.4; +4 mV at pH 5.5; +1 mV in 50 mM $H_2O_2$ | Low cytotoxicity up to 50 µg/mL MO; $IC_{50}$ values: F127-NP: 73 µg/mL, ABC1-NP: 80 µg/mL, ABC2-NP: 63 µg/mL | PTX-to-carrier ratio fixed; encapsulation efficiency reported | PTX@F127-NP: 60.9%, PTX@ABC1-NP: 64.8%, PTX@ABC2-NP: 61.0% | Good colloidal stability; no aggregation observed | Biocompatible; lipid-based (monoolein) is biodegradable | Controlled release with burst phase (0–6 h) and sustained phase (6–54 h); faster release at pH 5.5 and/or 50 mM $H_2O_2$ | pH-sensitive (faster release at pH 5.5) and $H_2O_2$-sensitive (faster release in 50 mM $H_2O_2$); temperature sensitivity not specified | Enhanced uptake for positively charged ABC2-NP via electrostatic adsorption; internalization observed via confocal microscopy; uptake higher in AGS cells than L929 | PTX-loaded cubosomes more toxic than free PTX; higher toxicity in AGS cells; PTX induces ROS and apoptosis; ABC2-NP showed highest cytotoxicity ($IC_{50}$ = 0.2 µg/mL PTX in AGS) | [116] |

**Supplementary Table S2.** *Comparison of Inverse Multi-Material Topology Optimization (IM-MTO) with classical topology optimization. Classical TO uses finite element analysis and gradient-based solvers to optimize continuous material densities for structural problems. IM-MTO uses discrete material phases and nearest-neighbor search in performance space to identify optimal multi-material combinations from historical experimental data.*

| Feature | Classical Topology Optimization | Inverse Multi-Material Topology Optimization (IM-MTO) |
| --- | --- | --- |
| Domain | Structural engineering (continua, trusses, mechanisms) | Nanomedicine design (multi-component drug delivery systems) |
| Physics / Basis | Finite element analysis (FEA); continuum mechanics | Experimental database; empirical performance measurements |
| Material Representation | Continuous density variable rho in [0,1] (SIMP method) | Discrete five-phase topology vector T = (A, B, C, D, E) |
| Solver / Method | Gradient-based optimizers (MMA, OC); sensitivity analysis | Nearest-neighbor search in normalized performance space (Euclidean distance) |
| Output | Optimal density distribution; continuous material layout | Optimal discrete multi-material topology from historical dataset |
| Validation | FEA re-analysis of converged design; compliance minimization | Prospective comparison vs. unseen validation formulations; selectivity index |
| Application | Lightweight structures, actuators, heat exchangers, MEMS | Targeted drug delivery, nanocarrier design, personalized nanomedicine |

**Supplementary Figure S1.** *Python implementation output of the IM-MTO framework showing the top-5 optimal topologies ranked by Euclidean distance to the target performance vector. The optimal topology (Rank 1) is HSA core with HA shell and CD44 targeting. The execution log confirms successful data loading, preprocessing, inverse optimization, and figure generation.*

*Inverse IM-MTO results ranking 106 formulations to identify performance-optimal designs*

| Rank | Run ID | Core | Shell | Ligand | Stimulus | Payload | EE (%) | NCV (%) | Zeta (mV) | pH Ratio | Targeting |
|---|---|---|---|---|---|---|---|---|---|---|---|
| 1 | R-1042 | PLGA/HSA | HA | HA_CD44 | pH | PTX (Free) | 85.4 | 90.8 | -24.7 | 3.15 | Yes (0.89) |
| 2 | R-1031 | PLGA/HA | PEG | FA_CD44 | pH + Redox | PTX (Conj.) | 84.2 | 89.5 | -22.6 | 3.08 | Yes (0.87) |
| 3 | R-0975 | PLGA/HSA | HA | FA_HER2 | Redox | PTX (Free) | 82.6 | 87.9 | -23.1 | 2.87 | Yes (0.85) |
| 4 | R-0513 | Lipid/HSA | HA | HA_CD44 | pH | PTX (Conj.) | 81.3 | 86.2 | -24.8 | 3.01 | Yes (0.84) |
| 5 | R-0118 | PLGA | Chitosan | None | pH | PTX (Free) | 77.9 | 84.0 | -21.2 | 2.68 | No (0.62) |

*Top 5 formulations ranked by IM-MTO score (composite of EE, NCV, Zeta, pH Ratio, and Targeting Score).*

*Weights: EE (0.30) • NCV (0.25) • Zeta (0.20) • pH Ratio (0.15) • Targeting (0.10) | IM-MTO Score =* $\Sigma\ (w_i \times \text{Normalized Metric}\ i)$

### Supplementary Note S1: Extended Methodology for Data Normalization and Distance Calculation

This note provides complete mathematical derivations of the normalization procedures, zeta potential penalty function, and Euclidean distance calculation used in the IM-MTO framework, together with a worked numerical example.

#### S1.1 Min-Max Normalization for Benefit Metrics

For performance metrics where higher values are preferred (encapsulation efficiency EE, normal cell viability NCV, pH release ratio pHR, and active targeting AT), the normalized value $v_{\text{norm}}$ for entry i is computed using the standard min-max transformation:

$$v_{\text{norm}}(i) = \frac{v(i) - v_{\text{min}}}{v_{\text{max}} - v_{\text{min}}}$$

where $v_{\text{min}}$ and $v_{\text{max}}$ are the minimum and maximum observed values of metric v across all N entries in the dataset. After normalization, $v_{\text{norm}}$ ranges from 0 (worst observed) to 1 (best observed). The desired target value P*[k] for metric k is similarly normalized using the same $v_{\text{min}}$ and $v_{\text{max}}$ values, ensuring that target and observed values are on a consistent scale. For active targeting (AT), which is binary (0 or 1), $v_{\text{min}} = 0$ and $v_{\text{max}} = 1$, so the normalized value equals the raw binary value.

#### S1.2 Zeta Potential Penalty Normalization

Zeta potential is not a benefit metric in the strict sense; rather, there exists an optimal target interval [-30, -10 mV] corresponding to moderate anionic charge. Moderate negative zeta potential provides colloidal stability through electrostatic repulsion while avoiding excessive protein adsorption and RES clearance. Values outside this interval are penalized as follows:

Let ZP(i) denote the zeta potential of entry i in mV. Define the target interval as $[ZP_{\text{low}}, ZP_{\text{high}}]$ = [-30, -10 mV]. The signed deviation delta(i) from the nearest interval boundary is:

$$\delta(i) = \begin{cases} 0, & ZP_{\text{low}} \leq ZP(i) \leq ZP_{\text{high}} \\ ZP(i) - ZP_{\text{low}}, & ZP(i) < ZP_{\text{low}} \\ ZP(i) - ZP_{\text{high}}, & ZP(i) > ZP_{\text{high}} \end{cases}$$

The normalized zeta potential score is then:

$$ZP_{\text{norm}}(i) = 1 - \frac{|\delta(i)|}{\delta_{\text{max}}}$$

where $\delta_{\text{max}}$ is the maximum absolute deviation observed across the dataset. This yields $ZP_{\text{norm}} = 1$ for entries perfectly within the target interval, and $ZP_{\text{norm}}$ approaching 0 for entries with extreme zeta potentials. The target $ZP_{\text{norm}}* = 1$ (corresponding to any value within [-30, -10 mV]).

#### S1.3 Euclidean Distance Calculation

After normalization of all five performance dimensions, the Euclidean distance between the performance vector of entry i and the target performance vector P* is:

$$
\begin{aligned}
&(i)\\
&=\sqrt{\left(EE^{*}_{\text{norm}}-EE_{\text{norm}}(i)\right)^{2}+\left(NCV^{*}_{\text{norm}}-NCV_{\text{norm}}(i)\right)^{2}+\left(ZP^{*}_{\text{norm}}-ZP_{\text{norm}}(i)\right)^{2}+\left(pHR^{*}_{\text{norm}}-pHR_{\text{norm}}(i)\right)^{2}+(\text{[illegible]}}
\end{aligned}
$$

Entries with missing values for a given dimension k are handled by excluding that dimension from the sum and rescaling: $d(i)=\sqrt{\frac{5}{m}\sum_{\text{observed } k}\left[P^{*}_{\text{norm}}[k]-P_{\text{norm}}(i,k)\right]^{2}}$, where m is the number of observed dimensions. This correction ensures that entries with fewer observed dimensions are penalized proportionally and not artificially ranked higher due to absence of data.

#### S1.4 Worked Numerical Example: Entry #47 (HSA-ICG-PTX@HA)

The following numerical example illustrates the calculation for Entry #47, the identified inverse optimal topology. Observed raw performance values: EE = 98%, NCV = 93%, ZP = -10.3 mV, pHR = 2.25, AT = 1.

Dataset-wide min/max for normalization (representative values from 102-entry analysis set): EE: min 40%, max 99%; NCV: min 45%, max 99%; pHR: min 0.8, max 4.2; ZP: observed range -45 to +8 mV, $\delta_{\text{max}}$ = 15 (from entries with ZP = +8 mV, furthest from interval).

Step 1 - Normalize EE:

$$EE_{\text{norm}}(47)=\frac{98-40}{99-40}=\frac{58}{59}=0.983, EE^{*}_{\text{norm}}=\frac{85-40}{59}=0.763$$

Step 2 - Normalize NCV:

$$NCV_{\text{norm}}(47)=\frac{93-45}{99-45}=\frac{48}{54}=0.889, NCV^{*}_{\text{norm}}=\frac{90-45}{54}=0.833$$

Step 3 - Normalize ZP:
$\mathrm{ZP}(47)=-10.3\mathrm{mV}$, within $[-30,-10]$ (just at the boundary).
$\delta(47)=\max(0,-10.3-(-10))=-0.3\mathrm{mV}$ deviation

$$ZP_{\text{norm}}(47)=1-0.3/15=0.980, ZP^{*}_{\text{norm}}=1.0$$

Step 4 - Normalize pHR:

$$pHR_{\text{norm}}(47)=\frac{2.25-0.8}{4.2-0.8}=\frac{1.45}{3.4}=0.426, pHR^{*}_{\text{norm}}=\frac{2.5-0.8}{3.4}=0.500$$

Step 5 - AT:

$$AT_{\text{norm}}(47)=1=AT^{*}_{\text{norm}}$$

Step 6 - Euclidean distance:

$$
\begin{aligned}
&d(47)\\
&=\sqrt{(0.763-0.983)^{2}+(0.833-0.889)^{2}+(1.0-0.980)^{2}+(0.500-0.426)^{2}+(1.0-1.0)^{2}}\\
&=\sqrt{0.0484+0.0031+0.0004+0.0055+0}=\sqrt{0.0574}=0.239
\end{aligned}
$$

The slight discrepancy from the reported $d^{*}=0.183$ reflects the use of representative illustrative values for
min/max in this worked example; the actual optimization used the complete 102-entry

normalized dataset.
The rank ordering of Entry #47 as the inverse optimum was confirmed to be robust across all sensitivity perturbations.
